# Mechanistic basis for the dual hydrolysis of ester and urethane bonds by a newly identified cutinase in polyurethane depolymerization

**DOI:** 10.64898/2026.12.22.776267

**Authors:** Xue Chen, Mingna Zheng, Xu Han, Songchen Jiang, Weiliang Dong, Min Jiang, Yanwei Li, Weidong Liu, Jie Zhou, Zhoukun Li, Zhongli Cui

## Abstract

Polyurethanes (PU) recycling is hindered by their structural heterogeneity. Although discovered cutinase or urethanases targeting to ester or urethane bond offer promise to establish a bio-based recycling approach for PU, known degradation enzymes that can simultaneously break down double bonds are still limited. Here, a difunctional cutinase ScCut1 that hydrolyzes both ester and urethane bonds in polyester PU was identified from *Sarocladium* sp. SC23. Product analysis and kinetic measurements connect polymer-chain cleavage with further hydrolysis of urethane-containing intermediates. A 2.0 Å crystal structure and quantum mechanics/molecular mechanics (QM/MM) calculations support a shared serine-hydrolase mechanism. Whereas ester C-O hydrolysis affords an acyl–serine ester, cleavage of the C–N bond in the urethane instead produces a serine intermediate tethered through a carbonate. Electric-field analysis reveals that the shared catalytic pocket of ScCut1 accommodates dual reactions without providing equivalent electrostatic environments, thus allows a strong preference for ester substrates. Based on the catalytic mechanism insights, variant A205E with two-fold increase in degradative performance was designed by Protein Message Passing Neural Network (ProteinMPNN). In a 10 L reactor, A205E achieved 75% mass loss of commercial polyester PU foam within 10 days without chemical depolymerization pretreatment, yielding monomers and oligomeric products. Our findings provide essential mechanistic insights into how single active-site accommodates two chemically distinct hydrolysis reactions, and expand our current knowledge of difunctional cutinase for polyester PU decomposition.

## 1 Introduction

Developing efficient and economically competitive recycling technologies is essential for sustainable plastic waste management^1^. Recycling through polymer deconstruction and repolymerization of recovered monomers can reduce greenhouse gas emissions and promote a circular economy^2–4^. However, conventional recycling routes can impose substantial environmental impacts and economic burdens^5,6^, encouraging alternative bio-based solutions such as enzyme-mediated plastic depolymerization^7^. Polyurethane (PU) is a structurally heterogeneous polymer consisting of polyester- or polyether-based soft segments and urethane- and urea-rich hard segments^8^. This complex structure presents a significant challenge for enzymatic degradation, whereas advances in enzymatic recycling of polyethylene terephthalate (PET) provide a promising paradigm for PU recycling^9,10^. Recent efforts have focused on cleavage of ester bonds in the soft segments of polyester PU using esterases and cutinases^8,11,12^. Urethane linkages are generally more resistant to enzymatic hydrolysis. Nevertheless, several enzymes have demonstrated activity toward urethane-containing substrates, including esterase Aes72^13^, urethanase *Ab*PURase^14^ and pQR3139, pQR3141 and pQR3144^15^, amidases UMG-SP 1-3^16^ and CC^PUR117^. These enzymes have been investigated using substrates ranging from low-molecular-weight carbamates and chemically generated intermediates to polymeric PU^13,18^. *Ab*PURase has enabled kilogram-scale chemo-enzymatic depolymerization of commercial PU foam through a process combining chemical glycolysis and enzymatic hydrolysis^14^. These recently discovered PU-degrading enzymes have emerged as promising tools to establish a bio-based recycling approach for PU waste.

Considering the cross-linked structures and chemically stable urethane bonds, combining enzymes with complementary activities has been used to improve PU depolymerization. In PET recycling, systems such as PETase–MHETase couple polymer-chain cleavage with hydrolysis of soluble intermediates, increasing monomer release^19^. Similar strategies have been applied to PU using polyester hydrolases and urethanases, including LCC–GatA250 and HiC–SP2^20,21^. These systems illustrate the importance of coordinating polymer breakdown with further conversion of the resulting fragments. However, known PU-degrading enzymes with double bond cleavage function remain limited. Although dual ester- and urethane-hydrolyzing activity has also been reported for HiC using model substrates and polyester PU films^22^, no 4,4’-methylenedianiline (MDA) was detected following treatment with HiC alone in a recent study of polyether–polyester PU^21^, suggesting that the dual-function activity still needs to be confirmed. However, enzymatic depolymerization still remains a significant challenge to address the end-of-life of PU waste without chemical pretreatment. Hence, there is an urgent need for exploration of PU-degrading enzymes targeting to both ester and urethane bonds and uncovering of the underlying catalytic basis of dual hydrolysis.

Here, we report the identification of the PU-degrading cutinase ScCut1 from the soil fungus *Sarocladium* sp. SC23, which degrades commercial polyester PU foams without chemical depolymerization pretreatment. Biochemical characterization, product analysis, and kinetic studies demonstrate that ScCut1 hydrolyzes both ester and urethane bonds. We determined its crystal structure at 2.0 Å resolution and combined site-directed mutagenesis with molecular docking and QM/MM calculations to investigate substrate recognition and catalytic mechanism, comparing the reaction pathways, energetic requirements, and electrostatic environments of the two reactions. Conservation analysis and ProteinMPNN-assisted design further identified A205E, a variant with enhanced PU foam degradation that retained substantial activity in a 10 L reactor. These findings provide a detailed atomistic and energetic description of the mechanism for the dual ester- and urethane-bond cleavage mediated by ScCut1, paving the way for future research on improving the enzymatic depolymerization of polyester PU plastic waste.

## 2 Materials and methods

### 2.1 Materials

PBA-PU was synthesized from poly(butylene adipate) (PBA; weight-average molecular weight, MW = 2000) and 4,4′-methylenediphenyl diisocyanate (4,4′-MDI; Aladdin, Shanghai, China) and used as a model substrate for polyurethane degradation^23^. Impranil® DLN-SD (an anionic aliphatic polyester polyurethane dispersion) was obtained from Covestro AG (Leverkusen, Germany)^24^. Polyester-based (MDI-based) (RD30/2Qb or RD3050) or polyether-based commercial PU foam (Daye Tengfei Foam Factory, Changzhou, China) and PBAT agricultural mulch film (Henan Tianren Biomaterial Research Institute Co., Ltd., China) were utilized for degradation assays. p-Nitrophenyl butyrate (pNPB) and other reagents were purchased from Aladdin Co., Ltd. (Shanghai, China) for assays and were of analytical grade or higher purity, unless specified otherwise. All strains (Tables S1) and plasmids (Tables S2), and primers (Table S3) used in this study are listed in the supplementary materials.

### 2.2 Commercial polyurethane foam degradation assays

For quantitative evaluation of PU degradation, PU foam was first cut into 15 mg pieces (2 × 2 × 0.2 cm^3^), soaked in PDB medium, and sterilized by autoclaving (121 °C, 15 min). Then, four sterile foam pieces were placed on MSM agar plates, followed by incubation with 0.5 mL of spore suspensions (1 ×10^5^ spores/mL). The plates or flasks were then incubated at 25 °C for 5, 10, 15, and 20 days. To measure the weight loss of plastics from different treatments, PU foams were recovered from the culture and thoroughly washed with 0.5% (w/v) sodium hypochlorite solution to remove adhering biomass and medium components. Subsequently, the PU foams were washed with sterile water and dried at 60 °C to a constant weight. Weight loss was calculated using the formula: weight loss = (initial weight-final weight) ∕ initial weight × 100%. The surface morphology of PU foam and the colonization of strain SC23 on PU foams were observed by scanning electron microscopy (SU8010 SEM, Hitachi, Japan).

For determination of the PU degradation products, the PU foam pieces after incubation with SC23 for 20 days on MSM agar plates were collected, and the leaching solution (5 mL) was prepared after centrifugation at 12,000 rpm for 20 min at 4 °C. The prepared solution was then freeze-dried and re-dissolved in methanol for product identification by quadrupole time-of-flight mass spectrometry (QTOF, Agilent 6530, Agilent, USA).

### 2.3 Enzyme characterization

The esterase activity assay was performed using p-Nitrophenyl butyrate (pNPB) as the substrate. Briefly, 1 mL reaction mixtures containing 10 μL of diluted enzyme and 10 μL of pNPB (1 mM, final concentration) in 10 mM PBS buffer (pH 7.6) were incubated at 30 °C for 5 min. The activity was determined by measuring the absorbance at 410 nm (A410). One unit (U) of esterase activity was defined as the amount of enzyme that releases 1 μmol of p-nitrophenol per minute under the assay conditions, as quantified using a p-nitrophenol standard curve.

### 2.4 Purification and identification of the PU-decomposing enzyme from strain SC23

Strain SC23 was cultured in MSM medium supplemented with 10% PDB medium and 0.4% Impranil® DLN for 65–75 hours, after which the mycelium was harvested using an eight-layer, 300-mesh nylon filter screen and washed with deionized water to remove the residual medium. The prepared mycelium was ground using liquid nitrogen and resuspended in buffer A (50 mM Tris-HCl, pH 7.6) and then disrupted by ultrasonication (Sonicator 201 M, Kubota, Japan) at 4 °C, yielding the whole-cell lysate (WCI). The supernatant containing the intracellular soluble fraction (ISF) was obtained by centrifugation at 12,000 × g for 20 min, while the precipitate containing the cell wall fraction was resuspended in buffer B (50 mM Tris-HCl, pH 7.6; 100 mM NaCl; 1% CHAPS), followed by centrifugation at 12,000 × g at 4 °C for 20 min to remove the CHAPS-insoluble fraction (CIF). The obtained CHAPS-soluble fraction (CSF, 100 mL) was fractionated with ammonium sulfate at 80% saturation under cold conditions, followed by centrifugation at 12,000 × g and 4 °C for 20 min. The pellet was then dissolved in 5 mL of buffer A (50 mM Tris-HCl, pH 7.6) and dialyzed against the same buffer to remove the salt.

The obtained protein fraction was further purified by ion exchange chromatography (IEC) on a Capto Q column (GE Healthcare), and eluted with a linear sodium chloride gradient using Buffers A and C (50 mM Tris-HCl pH 7.6; 1 M NaCl, pH 7.6) at a flow rate of 2 mL/min. Fractions with esterase activity and PBA-PU hydrolysis activity were collected. Esterase activity was determined using pNPB as the substrate, as detailed in the following section of enzyme characterization. Selected fractions were further collected and dialyzed against buffer A (50 mM Tris-HCl pH 7.6). The active fractions were concentrated using a 10 kDa molecular mass centrifugal filter (Centriprep®, Millipore) and analyzed by SDS-PAGE.

After electrophoresis, the gel was cut into two strips for staining and zymogram analysis. One strip was stained with 0.1% Coomassie brilliant blue R-250 to analyze the protein size, while SDS was removed from the other gel strip by incubating the gel twice with 2.5% (vol/vol) Triton X-100. The gel was incubated in 100 mM Tris-HCl (pH 7.6) and then in 50 mM Tris-HCl (pH 7.6) to renature the enzyme^25^. The renatured gel was incubated on an MSM-PBA-PU plate at 30 °C. The plates were checked at 20-min intervals for the appearance of transparent bands, and photos were taken for documentation. The stained gel band corresponding to the location of the transparent band from the zymogram analysis was excised and analyzed by LC–ESI–MS/MS^26^.

### 2.5 Heterologous expression and purification of ScCut1

The ScCut1 gene sequence (GenBank: PQ806960) was amplified by PCR and cloned into the pEFαA vector via KpnI and XbaI restriction sites. The recombinant plasmid was linearized with NdeI and then transformed into *Pichia pastoris* GS115 by electroporation. The transformants were plated on YPD plates containing 100 µg/mL zeocin and 2 g/L PBA-PU and incubated at 30 °C for 2–3 days. Subsequently, transformants exhibiting large zones of hydrolysis (clear zones) on the plates were selected, and ScCut1 expression was assessed in BMGY/BMMY media. After induction with methanol for 5 days, the culture supernatant was centrifuged at 12,000 × g for 20 min at 4 °C. Purification of the recombinant protein from the supernatant was performed by affinity chromatography using a Ni^2+^ Sepharose 6 Fast Flow column (GE Healthcare). The protein was dialyzed against 50 mM Tris-HCl buffer (pH 7.6) before use for activity assays.

### 2.6 Catalytic kinetic analysis

For kinetic analysis, pNPB and BMC were used as model substrates for ester- and urethane-bond hydrolysis, respectively. Substrate concentrations ranged from 50 to 1,200 μM for pNPB and from 0.1 to 1,500 μM for BMC. Product concentrations were determined by measuring absorbance at 410 nm for p-nitrophenol or 515 nm for aromatic amines, and initial reaction rates were expressed in μM·min^-1^. Control reactions without enzyme were included at each substrate concentration. The kinetic parameters *V*max and *K*m were obtained by nonlinear fitting of the initial rates to the Michaelis–Menten equation using Origin 2026. The turnover number (*k*cat) was calculated by dividing *V*max by the total enzyme concentration, with both expressed on a micromolar basis, and converting the resulting value from min^-1^ to s^-1^.

### 2.7 Enzymatic depolymerization of commercial PU foam and products analysis

To evaluate the effects of different reaction parameters on the depolymerization of commercial PU foam (RD30/2Qb; 0.3 × 0.3 × 0.3 cm^3^) by ScCut1, enzymatic reactions were performed in 8 mL of 20 mM Tris-HCl buffer (pH 7.6) at 30 °C with continuous gentle agitation, unless otherwise stated. For temperature optimization, reactions containing 0.2 mg of ScCut1 and 50 mg of PU foam were incubated at 16, 30, 37, 45, 50 or 55 °C for 48 hours. To evaluate the effect of reaction time, 0.2 mg of ScCut1 was incubated with 50 mg of PU foam at 30 °C for 5, 11, 24, 35, 53 or 80 hours. To investigate the effect of enzyme dosage, 0.1, 0.2, 0.3, 0.4, 0.5 or 0.6 mg of ScCut1 was incubated with 50 mg of PU foam at 30 °C for 48 hours. To determine the effect of substrate loading, 0.2 mg of ScCut1 was incubated with 10, 20, 30, 40, 50 or 60 mg of PU foam at 30 °C for 48 hours. After the reaction, the residual PU foam was recovered, thoroughly washed with distilled water, dried to a constant weight, and weighed to determine the weight-loss ratio. Surface morphology was subsequently examined by SEM (SU8010, Hitachi, Japan).

To identify the degradation products released from PU foam, reaction supernatants collected from samples showing approximately 70% weight loss were analyzed by high-resolution liquid chromatography–tandem mass spectrometry (LC–MS/MS) using a TripleTOF™ 5600 mass spectrometer (AB SCIEX, Framingham, MA, USA) equipped with an electrospray ionization (ESI) source. To further characterize the degradation products using a structurally defined substrate, ScCut1 (1 mg) was incubated in 20 mL of 20 mM Tris-HCl buffer (pH 7.6) containing 2 g/L PBA-PU at 30 °C for 24 hours. After the reaction, the supernatant was freeze-dried, re-dissolved in methanol, filtered through a 0.22 μm membrane, and analyzed using the same LC–MS/MS system^26^.

### 2.8 Crystallization and structure determination

Crystallization experiments were conducted as described previously^27^. All crystallization experiments were conducted at 25 °C using the sitting-drop vapor-diffusion method. In each trial, 1 μL of ScCut1 solution (12 mg·mL^−1^ in 25 mM Tris-HCl, pH 8.0, 150 mM NaCl) was mixed with an equal volume of the reservoir solution in 48-well Cryschem plates. This mixture was allowed to equilibrate with 100 μL of the reservoir solution. The optimal crystallization conditions for ScCut1 were 24% PEG 3350 and 0.01 M CaCl2. Crystals suitable for X-ray diffraction were obtained within 3–4 days.

X-ray diffraction data sets were collected at the beamlines BL17U/BL18U1/BL19U1/10U2 of the National Facility for Protein Science (NFPS) at the Shanghai Synchrotron Radiation Facility. The crystals were mounted in a cryoloop and soaked in a cryoprotectant solution (1.26 M (NH4)2SO4, 0.1 M HEPES, pH 7.5, 20% glycerol) before data collection at 100 K. The diffraction images were processed using HKL2000^28^. The crystal structure of ScCut1 was solved by molecular replacement using the PHASER program^29^ from the CCP4 suite^30^ using the structure predicted by AlphaFold2 as the search model. Further refinement was carried out using the programs Refmac5^31^ and Coot^32^. Before structural refinement, 5% of randomly selected reflections were set aside for calculating Rfree as a monitor^33^. All protein structure figures were prepared using the PyMOL.

The amino acid numbering of ScCut1 used in this study was based on the residue numbering of the crystal structure deposited in the PDB database (43MG). Compared with the sequence deposited in GenBank (PQ806960), the crystal structure includes a C-terminal expression tag and lack the signal peptide, corresponding to the N-terminal 22 amino acids.

### 2.9 Molecular docking

The PBA-PU-derived model compound PBA, corresponding to the experimentally detected intermediate with a molecular weight of 442.21 Da, was built with GaussView 6.0 and subsequently geometry-optimized using Gaussian 16 at the B3LYP/6-31G(d) level^34^. The protein and ligand were prepared using AutoDock Tools^35^ by adding polar hydrogens and assigning Gasteiger charges. Molecular docking was subsequently performed using AutoDock Vina^36^ (exhaustiveness = 20), with the grid box centered on the catalytic residue S140^37,38^. Residues within 5 Å of the docked ligand were defined as putative binding-site residues. The resulting docking poses were visually inspected using VMD^39^ to evaluate ligand orientation, hydrogen-bonding interactions, and potential steric clashes.

### 2.10 System preparation and molecular dynamics simulations

The protonation states of titratable residues at pH 7.0 were assigned based on *pK*a values predicted using PROPKA 3.5.1 and a careful visual inspection of the local hydrogen bond networks (Table S7)^40^. The model substrate MAB, corresponding to a single repeating unit of PBA-PU containing two ester bonds and two urethane bonds, was constructed with GaussView 6.0 and subsequently geometry-optimized using Gaussian 16^41^ at the B3LYP/6-31G(d) level. The binding orientations of MAB within the active site of ScCut1 were determined by molecular docking using AutoDock. The grid box was centered on the O1 atom of the catalytic residue S140 and set to 30 × 30 × 30 grid points. CHARMM-compatible force-field parameters for MAB were generated using SwissParam^42^. The resulting enzyme–substrate complexes were solvated in a spherical TIP3P water box with a radius of 28 Å, resulting in a system of approximately 13,000 atoms. After energy minimization to remove unfavorable contacts, the systems were gradually heated from 0 to 303.15 K and subsequently equilibrated. Production molecular dynamics (MD) simulations were performed for conformational sampling.

### 2.11 Quantum Mechanics/Molecular Mechanics Calculations

A representative enzyme conformation was extracted from the classical MD trajectory as the starting point for quantum mechanics/molecular mechanics (QM/MM) simulations. All QM/MM calculations were performed with the ChemShell platform^43^, which combines Turbomole^44^ for the QM region and DL-POLY^45^ for the MM region. The QM region was calculated with density functional theory (DFT), while the MM region was treated by the CHARMM^46,47^ force field. The hydrogen link-atom method was employed to treat the QM/MM boundary, and the electronic embedding scheme was employed to prevent hyperpolarization of the QM density. For the acylation stage, the QM region contained the side chains of S140, H212, and D197 (catalytic triad), the side chains of S62 and Q141 (oxyanion hole), and the full MAB substrate. The entire QM region for the acylation step consisted of 135 atoms. The charge of the QM region was set to −1. For the deacylation stage, an acyl-enzyme configuration was taken from the acylation reaction trajectory. The product was removed, and the enzyme-ligand complex was re-solvated. The minimization and equilibration procedures were the same as in the acylation stage. The QM region for the deacylation step consisted of 79 atoms. The charge of the QM region was set to −1. Atoms within 20 Å of the substrate were allowed to move freely during the optimization. The conformations selected from the MD trajectory were first subjected to QM/MM geometry optimization. Subsequently, relaxed potential energy surface scans were performed to locate the reactant complex (RC), transition states (TSs), intermediates (TIs and AE), and product complex (PC). The geometries of all key species were optimized at the M06−2X/6−31G(d)//MM level^48,49^. Finally, the energies of all optimized species were further corrected at the higher-level theory M06−2X/6−311++G (3df,3pd)//MM^50^. The choice of this level of theory was based on our previous experience with hydrolase mechanisms^51–53^.

### 2.12 Internal electric field calculations

The internal electric field (IEF) was defined as the electric field exerted by all protein residues except the catalytic residues S140, H212, and D197. The strength and direction of the IEF along the reaction axes were calculated using Coulomb’s

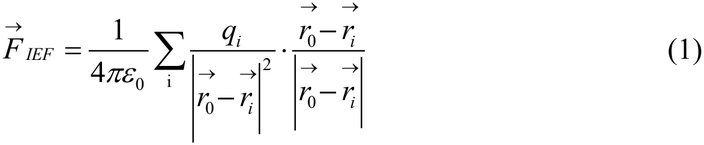

Here, *q_i_* and 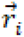 represent the charge and position of atom *i* in the protein residue. Atomic charge parameters were obtained from the force field. 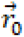 is the midpoint of the reaction axes.

### 2.13 Design and evaluation of ScCut1 variants

To identify potential engineering sites in the catalytic pocket of ScCut1, homologous sequences were retrieved using PSI-BLAST^58^ and used to construct a position-specific scoring matrix (PSSM)^59^ for conservation analysis. Residue conservation around the catalytic pocket was further evaluated using sequence-logo analysis to determine amino acid preferences at individual positions. Based on conservation analysis and the spatial distribution of residues around the docked substrate, eight relatively non-conserved pocket residues, including positions 71, 101, 105, 204, 205, 207, 208 and 213, were selected as candidate sites for mutagenesis. ProteinMPNN^60,61^ was further applied for structure-based sequence design using the crystal structure of ScCut1 as the input model. A total of 96 candidate sequences were generated. Potential amino acid substitutions at the selected pocket positions were proposed by integrating the results of conservation analysis, ProteinMPNN prediction and structural inspection of the substrate-binding pocket. The selected mutations are listed in Table S8.

For the mutagenesis of ScCut1, site-directed mutagenesis was applied using homologous recombination by amplification of the entire circular plasmid^62^. The recombinant plasmid was constructed and transformed into *Pichia pastoris* GS115 by electroporation. Following this, the variants were induced and cultured as previously described. The functional properties of ScCut1 variants were evaluated using pNPB and commercial polyester-based PU foam fragments (RD30/2Qb; 0.3 × 0.3 × 0.3 cm^3^) as substrates, as previously described.

To further compare the degradation performance of wild-type ScCut1 and A205E toward larger commercial PU foam substrates, single foam blocks were used instead of finely cut PU fragments. In addition to RD30/2Qb, which was used in the preceding degradation assays, an additional black commercial polyester-based PU foam, RD3050, was included. Single foam blocks of RD30/2Qb and RD3050 (4 × 4 × 0.5 cm^3^, approximately 30 mg each) were incubated with purified wild-type ScCut1 or A205E (2 mg) at 30 °C for 6, 12, 24 or 48 hours. Representative photographs were taken during the reaction to record in situ structural changes. After the reaction, the residual PU foam was recovered, thoroughly washed with distilled water, dried to a constant weight and weighed to determine the weight-loss ratio.

### 2.14 Fermentation-scale production and polyurethane degradation by A205E

For fermentation-scale production, the recombinant *Pichia pastoris* GS115 strain expressing A205E was first cultivated in shake flasks to prepare the seed culture. The seed culture was subsequently transferred into a 10-L bioreactor containing an initial working volume of 6 L of BMMY medium. Fermentation was carried out under methanol induction conditions with glycerol feeding and methanol supplementation. At the end of fermentation, the culture volume reached approximately 8 L. The culture broth was harvested and centrifuged to remove cells, followed by filtration through a 0.22 μm membrane. The resulting enzyme preparation was used directly for PU degradation experiments without further purification.

To evaluate the depolymerization performance of A205E toward commercial polyurethane materials, sterilized commercial PU foam (24 g) was incubated with 80 mg of the fermenter-produced enzyme preparation at 30 °C under continuous agitation at 500 rpm. Representative photographs were recorded at designated time points during the degradation process. After completion of the reaction, the residual PU foam was recovered, washed thoroughly with distilled water, dried to a constant weight, and weighed.

### 2.15 Statistical analysis and reproducibility

Unless otherwise stated, data are presented as mean ± s.d. from at least three independent biological replicates. Statistical significance was assessed using two-sided Student’s t-tests or one-way ANOVA followed by Duncan’s multiple range test in SPSS v20.0 (IBM). Differences were considered significant at *p* < 0.05. All gel and microscopy experiments were independently repeated at least three times with comparable results.

## 3 Results

### 3.1 *Sarocladium* sp. SC23 almost completely degrades PU foam by decomposing ester and urethane bonds

To identify microorganisms capable of degrading polyurethane (PU), we collected 100 environmental samples, including samples from waste landfill sites and sediment and soil from coniferous forests in Northeastern China. Through transparent circle screening, a filamentous fungus SC23 was selected as a candidate (Figure S1A, B), which was identified as a *Sarocladium* strain (Figure S1C). Growth of SC23 on PBA-PU and Impranil® DLN-SD agar plates caused visible transparent zones around the colonies, indicating its ability to degrade polyurethane-related substrates (Figure 1A). When incubated with commercial polyester-based PU foam, SC23 rapidly colonized the polymer surface with extensive growth of fungal mycelia throughout the foam matrix, accompanied by gradual fragmentation of the polymer structure (Figure 1B). Consistent with these observations, SC23 caused 93% weight loss of PU foam after 20 days of incubation at 25 °C under solid-state conditions (Figure 1C), corresponding to an average degradation rate of approximately 2.8 mg·d^-1^. In liquid culture, PU foam weight loss reached 67% over the same period after incubation with SC23, corresponding to an average degradation rate of approximately 2.0 mg·d^-1^ (Figure S2A). Progressive structural deterioration of the PU foam was further confirmed by visual inspection and SEM after removing the attached mycelia. As incubation proceeded, the foam gradually lost its original integrity, with collapse of the structure and fragmentation of the polymer skeleton (Figure 1D; Figure S2B, C), demonstrating extensive degradation of the commercial PU foam by SC23.

To investigate the chemical basis of PU degradation, reaction products released from PU foam after SC23 treatment were analyzed by LC–MS. Adipic acid (AA) at *m/z* 145.06 was identified as the major degradation product, together with limited amounts of 4,4′-methylenedianiline (MDA) at *m/z* 199.12 (Figure 1E). To further elucidate the bond-cleavage pattern mediated by SC23, degradation products were analyzed using structurally defined PBA-PU as a model substrate. LC–MS/MS analysis in negative-ion mode detected adipic acid (AA, [M−H]^-^, *m/z* 145.05) and 1,4-butanediol (BDO, [M−H]^-^, *m/z* 89.06), indicating cleavage of ester linkages within the PBA-derived soft segment. In positive-ion mode, 4,4′-methylenedianiline (MDA, [M+H]^+^, *m/z* 199.12) and several MDA-containing intermediates ([M+H]^+^, *m/z* 443.21 and 315.17) were also identified (Figure S3). Based on the chemical structure of PBA-PU, AA and BDO originate from hydrolysis of ester bonds within the soft segment, whereas MDA is generated from cleavage of urethane linkages within the hard segment. The simultaneous detection of ester- and urethane-derived products indicates that SC23 could attack both types of linkages during PU degradation (Figure 1F). This interpretation is further supported by the ability of SC23 to degrade polyether-based PU foam (Figure S4), indicating a broad substrate spectrum toward synthetic polymers. These results imply that *Sarocladium* sp. SC23, an efficient PU-degrading fungus, decomposes commercial PU foam by attacking both ester and urethane linkages in polyurethane substrates, possibly through PU-degrading enzymes.

**Figure 1.**
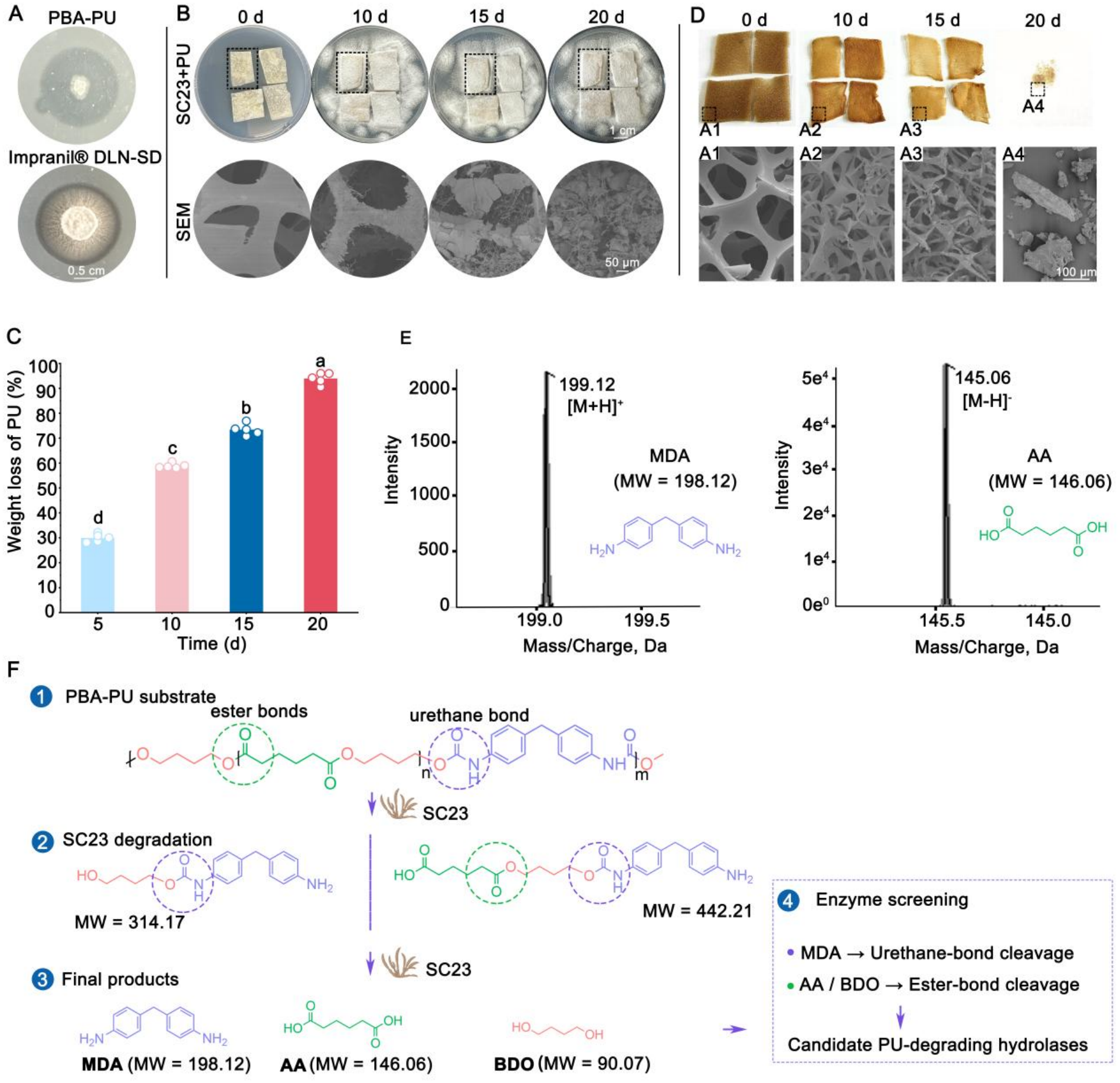
Degradation of commercial PU foam by the newly isolated fungus *Sarocladium* sp. SC23. **A**) Growth of *Sarocladium* sp. SC23 on polyurethane-related (PBA-PU and Impranil® DLN-SD) substrates. Representative images were recorded after 3 days of incubation. **B**) Colonization and degradation of PU foam by SC23 during incubation on MSM plates. Representative photographs (upper) and SEM images (lower) were recorded at corresponding time points. Scale bars: 1 cm (upper), 50 μm (lower). **C**) Weight loss of PU foam incubated with SC23 for 5, 10, 15, and 20 days. Data are presented as mean ± s.d. (n = 5). Means within columns followed by different letters are significantly different (a, b, c) (*p* < 0.05, one-way ANOVA, Duncan’s multiple range test). **D**) Macroscopic and SEM observation of PU foam during degradation after removal of attached SC23 mycelia. Representative photographs (upper) and SEM images (lower) are shown. Scale bars: 1 cm (upper), 50 μm (lower). **E**) LC−MS identification of degradation products from SC23-mediated PU foam degradation. Adipic acid (AA) was detected in negative-ion mode ([M−H]^-^), whereas 4,4′-methylenedianiline (MDA) was detected in positive-ion mode ([M+H]^+^). The corresponding chemical structures are shown. **F**) Proposed PBA-PU degradation pathway by SC23 and subsequent enzyme-screening strategy.

### 3.2 Purification and characterization of the novel PU-degrading cutinase ScCut1 from SC23

For identification of the protein involved in strain SC23 degradation, we established an activity-guided purification strategy using PBA-PU plates, in which clearing halos were used as a readout of hydrolytic activity. Although the culture supernatant showed esterase activity toward pNPB, attempts to purify the active protein from 5 L of culture supernatant (SUP) were unsuccessful. Instead, most of the hydrolytic activity was detected in the whole-cell lysate (WCI) (77.09%) rather than in the culture supernatant (Figure S5). The lysate was therefore separated into the intracellular soluble fraction (ISF), CHAPS-soluble fraction (CSF), and CHAPS-insoluble fraction (CIF) (Figure 2A). Both halo formation on PBA-PU plates and esterase assays showed that most of the hydrolytic activity was recovered in the CHAPS-soluble fraction (84.28%) (Figure 2B; Figure S5), suggesting that the active protein was associated with the fungal cell wall.

The CHAPS-soluble fraction was further purified by ammonium sulfate precipitation followed by ion-exchange chromatography (IEC) on a HiTrap Capto Q column (Figure 2A). The purified IEC-fraction displayed strong degradative activity toward PU (Figure S6A and B), accompanied by collapse and decomposition of their structures. SDS-PAGE analysis of the active fraction identified a protein band of approximately 15–25 kDa as the likely target (Figure 2C). Mass spectrometric analysis of this band revealed that the most abundant protein hit matched the product encoded by SC23 gene10346 (Table S4), which was annotated as a putative cutinase in the NCBI database. Phylogenetic analysis placed the putative cutinase within the fungal cutinase clade, distinct from bacterial polyester-degrading enzymes such as PudA^63^ (Figure S7). We therefore designated this protein as ScCut1.

Recombinant ScCut1 was subsequently expressed in *Pichia pastoris* GS115 and purified by Ni^2+^-NTA affinity chromatography (Figure S8). Biochemical characterization showed that ScCut1 preferentially hydrolyzed short-chain p-nitrophenyl esters and exhibited maximal activity at 37 °C under neutral to slightly alkaline conditions (Figure S9). We next examined the polyurethane depolymerization activity of ScCut1 under different reaction conditions (Figure 2D). ScCut1 retained high depolymerization activity between 16 and 30 °C, whereas activity decreased sharply at elevated temperatures. Weight loss of PU foam increased with reaction time and enzyme dosage of ScCut1, reaching 65–75% at 30 °C with a 0.4% enzyme dosage (w/w, enzyme/plastic) for 80 hours. Besides, with a fixed enzyme dose of 0.2 mg, ScCut1 achieved more than 80% weight loss at PU foam loadings of 10–20 mg (2–1%, w/w) after 48 hours, whereas the weight loss decreased to approximately 40% at higher PU foam loadings of 40–60 mg (0.5–0.33%, w/w) (Figure 2D). SEM observation corroborated the gravimetric measurements and revealed extensive structural damage to PU foam following enzymatic treatment, with the polymer skeleton became severely disrupted and collapsed, accompanied by abundant surface fissures and erosion features (Figure 2E). Given the efficient depolymerization of PU foam and PBAT by ScCut1, we compared the activity of the reported polyester-hydrolyzing enzymes LCC^ICCG^, FAST-PETase, PufH, PurH, BaCut1, and CpCut1 with ScCut1 under their corresponding optimal conditions. ScCut1 achieved approximately 62% weight loss at 30°C after 80 hours with 5 nmol of enzyme, outperforming these tested enzymes in polyester plastic depolymerization (Figure S10).

To confirm the degradation characteristics of ScCut1, the hydrolysis products from ScCut1-treated PU foam were analyzed by LC−MS/MS. Two major products corresponding to adipic acid (AA, *m/z* 145.05 in negative-ion mode ([M−H]^-^)) and 4,4′-methylenedianiline (MDA, *m/z* 199.12 in positive-ion mode ([M+H]^+^)) were identified (Figure S11). The simultaneous formation of AA and MDA from PU degradation suggests that ScCut1 possesses the ability to decompose both ester and urethane bonds within the polyurethane backbone. These results suggest that ScCut1, as a cell-wall-associated fungal cutinase, efficiently depolymerizes both commercial polyester and polyurethane plastics and could serve as an effective biocatalyst for PU degradation.

**Figure 2.**
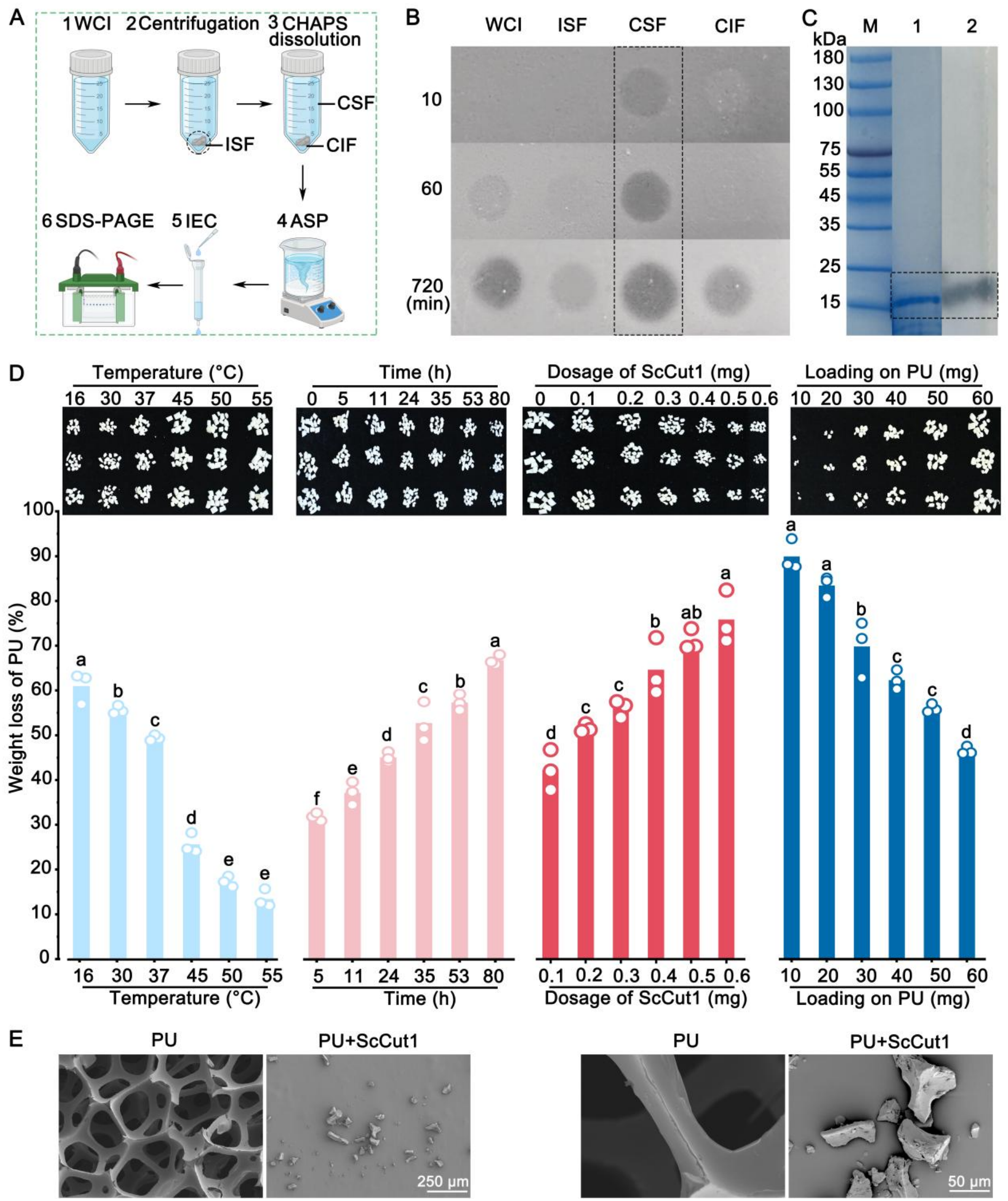
Cutinase ScCut1 from the cell wall of strain SC23 decomposes commercial PU foam. **A**) Schematic diagram of the activity-guided purification process with corresponding annotations. Whole-cell lysate (WCI) was fractionated into intracellular soluble fraction (ISF), CHAPS-soluble fraction (CSF), and CHAPS-insoluble fraction (CIF), followed by ammonium sulfate precipitation (ASP), ion-exchange chromatography (IEC), and SDS–PAGE analysis. **B**) Degradation activity verification of different fractions on PBA-PU agar plates with clearing halos as indicators. Representative images were recorded after 10, 60, and 720 min of incubation. The black dashed box highlights the CSF fraction exhibiting the predominant enzymatic activity. **C**) SDS–PAGE analysis of the purified active protein (lane 1), and transparency caused by enzymatic hydrolysis of PBA-PU as revealed by zymogram analysis (lane 2, indicated by the dotted-line box). **D**) Effects of reaction temperature, time, enzyme dosage, and substrate loading on PU foam degradation by ScCut1. Degradation efficiency was evaluated as weight loss. Data are presented as mean ± s.d. (n = 3). Means within columns followed by different letters are significantly different (a, b, c) (*p* < 0.05, one-way ANOVA, Duncan’s multiple range test). Representative images of PU foam after treatment are shown above the bars. **E**) SEM observation of PU foam after incubation with ScCut1. Representative SEM images are shown. Scale bars: 250 μm (left), 50 μm (right).

### 3.3 ScCut1 depolymerizes polyurethane by cleaving both ester and urethane linkages

To investigate the bond-cleavage behavior of ScCut1, we analyzed the products generated from the structurally defined polyurethane substrate PBA-PU^23^ using LC–MS/MS. After incubation for 24 hours, new chromatographic peaks appeared compared with the untreated control (Figure 3A). Three MDA-containing intermediates (*m/z* 431.21, 443.21, and 315.17), together with AA (*m/z* 147.06), BDO (*m/z* 91.07), and MDA (*m/z* 199.12), were identified by MS and MS/MS analysis (Figure 3B; Figure S12). The simultaneous detection of ester- and urethane-derived products indicates that ScCut1 hydrolyzes both linkage types within the polyurethane backbone. Based on these products, two convergent degradation pathways were proposed (Figure 3C). One begins with ester-bond cleavage to generate MW430.21, followed by urethane hydrolysis to produce MW314.17. The other begins with urethane-bond cleavage to generate MW442.21, followed by ester hydrolysis to yield the same intermediate. Further hydrolysis produces AA, BDO, and MDA.

The ester-cleavage intermediate MW430.21 detected during PBA-PU depolymerization was identified as bis(4-hydroxybutyl) [methylenebis(4,1-phenylene)] dicarbamate (BMC)^13^ (Figure 3A). BMC was therefore selected to characterize the urethanase activity of ScCut1 and assess its ability to further hydrolyze the product generated by ester-bond cleavage. Kinetic analyses were performed using BMC and the ester substrate p-nitrophenyl butyrate (pNPB), with Michaelis–Menten behavior observed for both substrates. ScCut1 showed a *k*cat of 0.024 s^-1^ and a catalytic efficiency (*k*cat / *K*m) of 4.13 × 10^-5^ μM^-1^·s^-1^ toward BMC (Figure 3D), compared with 761.5 s^-1^ and 0.92 μM^-1^·s^-1^ toward pNPB (Figure 3E; Table S5). Under the assay conditions, catalytic efficiency toward pNPB was approximately 2.2 × 10^4^ - fold higher than that of BMC. The accumulation of BMC is consistent with the strong preference of ScCut1 for ester hydrolysis, but the activity toward BMC, together with the detection of MDA, demonstrates that ScCut1 can also further hydrolyze urethane-containing intermediates generated during polymer breakdown.

Most polyester hydrolases preferentially hydrolyze ester bonds in the soft segments of polyester PU, whereas urethanases such as UMG-SP1–3^16,27^ and *Ab*PURase^14^ provide complementary activity toward urethane linkages. Sequential treatment with HiC and urethanase SP2 released MDA from thermally pretreated PU films, while no MDA was detected following treatment with HiC alone under the conditions tested^21^. This illustrates the value of coupling polymer-chain cleavage with further hydrolysis of urethane-containing fragments. ScCut1 combines these activities in a single enzyme, hydrolyzing both ester and urethane bonds in commercial polyester PU foam without chemical depolymerization pretreatment. Its activity toward the ester-cleavage intermediate BMC further connects polymer breakdown with subsequent urethane hydrolysis, supporting its application in direct enzymatic PU depolymerization.

**Figure 3.**
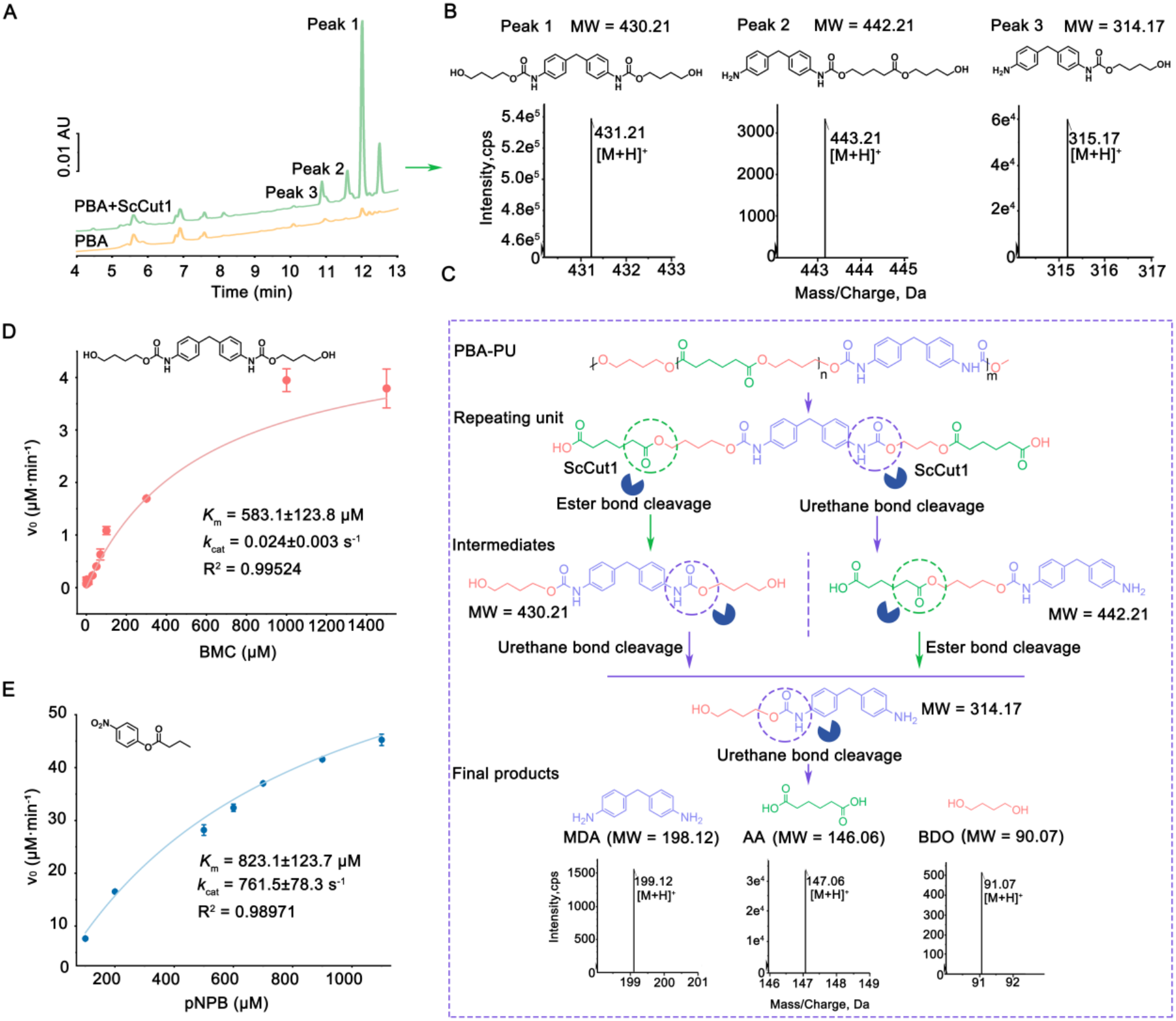
ScCut1 decomposes PU by cleaving both ester and urethane bonds. **A**) UPLC analysis of PBA-PU degradation products generated by ScCut1. Three newly formed chromatographic peaks (1–3) were observed compared with the untreated PBA-PU control. **B**) LC–MS identification of the three newly formed peaks indicated in (**A**) Peaks 1–3 were assigned to MDA-containing degradation intermediates with molecular weights of 430.21, 442.21 and 314.17, respectively, corresponding to protonated ions at *m/z* 431.21, 443.21 and 315.17 ([M+H]^+^) in positive-ion mode. The corresponding proposed chemical structures are shown below the mass spectra and were further supported by MS/MS fragmentation analysis. **C**) Proposed degradation pathways of PBA-PU by ScCut1. Ester- and urethane-bond cleavage generates distinct intermediates that converge to a common intermediate (MW 314.17), followed by further hydrolysis to MDA, AA and BDO. **D**, **E**) Michaelis–Menten kinetic analysis of ScCut1 toward the urethane-containing model substrate BMC (**D**) and ester model substrate pNPB (**E**). Data are presented as mean ± s.d. (n = 3).

### 3.4 Structural basis of ScCut1-mediated substrate recognition and polyurethane depolymerization

To gain structural insights into substrate recognition, we determined the ligand-free crystal structure of ScCut1 at 2.0 Å resolution (Figure 4A; Figure S13; Table S6, PDB: 43MG). ScCut1 adopts a canonical α/β-hydrolase fold comprising a central β-sheet surrounded by α-helices. The catalytic triad Ser140–His212–Asp197 and the conserved GYSQG motif (residues 138–142) were clearly resolved within the active-site region, consistent with sequence analyses of homologous cutinases (Figure S14). The catalytic mutant S140A was used for co-crystallization and soaking experiments, but no substrate-bound structures were obtained (data not shown).

Missing loop regions were modeled, and molecular docking was performed using a PBA-PU model fragment as the ligand. Twenty residues within 5 Å of the docked ligand were selected for site-directed mutagenesis (Figure 4B). Bulky residues were replaced with alanine, whereas native alanine residues were replaced with phenylalanine to examine the effects of local pocket volume and side-chain interactions. Among the fifteen constructed mutants (Figure S15), substitution of either Ser140 or Ser62 abolished detectable activity toward both pNPB and commercial PU foam (Figure 4C, D), demonstrating their importance for ScCut1 activity. Ser140 serves as the catalytic nucleophile, while the backbone NH of Ser62 contributes to the oxyanion hole^64^. The loss of activity in S62A further indicates that the local environment surrounding this residue is critical for PU depolymerization.

Other pocket substitutions produced distinct effects on the two substrates. T63A, V71A, and L101A substantially reduced pNPB hydrolysis but retained PU degradation activities comparable to, or only slightly lower than, those of the wild type. N104A and S214A increased pNPB hydrolysis, whereas Y105A and V208A improved PU foam degradation (Figure 4C, D). A similar divergence has been reported for *Aspergillus oryzae* cutinase, where an engineered variant retained approximately 79% of its pNPB-hydrolyzing activity but only 27% of its activity toward polycaprolactone^65^. Such differences indicate that small-molecule esterase activity does not fully meet structural requirements for polymer hydrolysis. In ScCut1, the improved PU degradation by Y105A and V208A is consistent with reduced steric hindrance near the catalytic pocket, which may facilitate accommodation of polymer chains. Engineering of the PET hydrolase LCC has likewise shown that substitutions at substrate-contacting residues can improve polymer depolymerization^10^. These results distinguish residues required for ScCut1 activity from pocket positions that influence its substrate-dependent performance, identifying Y105 and V208 as sites for improving commercial PU foam degradation.

**Figure 4.**
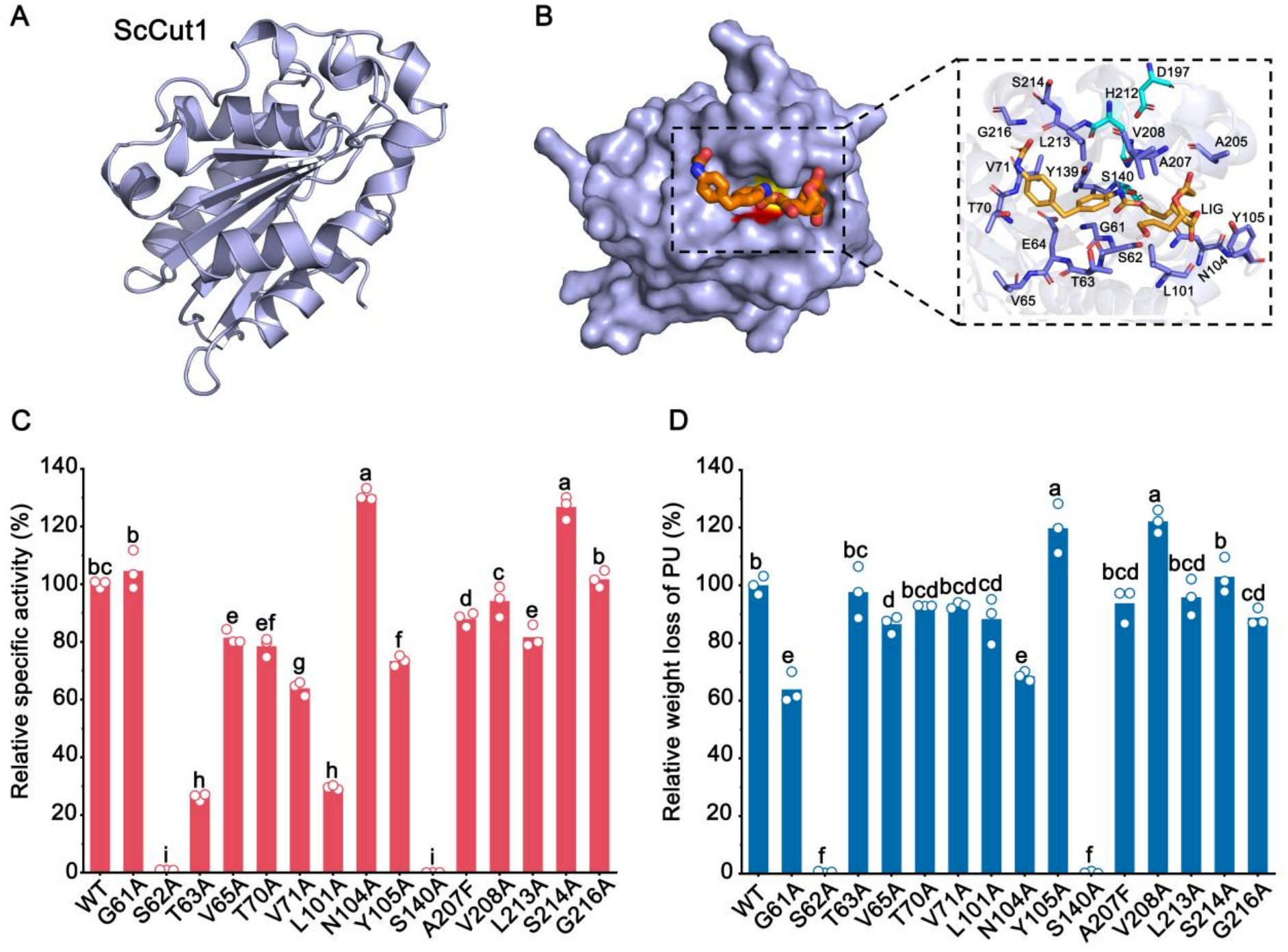
Crystal structure and mutational analysis of ScCut1. **A**) Overall crystal structure of ScCut1 determined at 2.0 Å resolution (PDB: 43MG). **B**) Molecular docking of the PBA-PU chain into the catalytic pocket of ScCut1. Residues selected for mutational analysis are shown as stick representations. The catalytic triad residues (Ser140, Asp197, and His212) are highlighted in blue, and one repeating unit of PBA-PU used for docking is shown in orange. **C**) Relative specific activities of ScCut1 variants compared with wild-type ScCut1 using pNPB as the substrate. **D**) Degradation of commercial PU foam by ScCut1 and its variants. Each variant (0.2 mg) was incubated with 50 mg of commercial PU foam in 8 mL of 20 mM Tris–HCl (pH 7.6) at 30 °C for 48 hours. The activity and degradation efficiency of wild-type ScCut1 were set to 100%. Data are presented as mean ± s.d. (n = 3). Means within columns followed by different letters are significantly different (a, b, c) (*p* < 0.05, one-way ANOVA, Duncan’s multiple range test).

### 3.5 Catalytic mechanisms of ester and urethane bonds hydrolysis by ScCut1

To investigate how ScCut1 accommodates ester and urethane hydrolysis within the same active site, we constructed a symmetric PBA-PU model substrate, MAB, containing two ester bonds and two urethane bonds (Figure S16A). MAB preserves the local chemical environments surrounding both linkage types, allowing the two reactions to be compared within a common substrate framework. Docking identified catalytically competent complexes for ester C–O and urethane C–N cleavage, which were selected for molecular dynamics simulations and QM/MM calculations. No suitable pose for urethane C–O cleavage was obtained under the docking conditions used (Figure 5A, B). In both selected complexes, the reactive carbonyl oxygen forms hydrogen bonds with the backbone NH groups of Ser62 and Gln141, while the carbonyl carbon is positioned for nucleophilic attack by Ser140 (Figure S16B).

Four transition states were characterized for each pathway at the M06-2X/MM level, with their connections to adjacent intermediates examined by IRC calculations (Figure 5C). Both pathways follow an acylation–deacylation mechanism involving two tetrahedral intermediates. During acylation, proton transfer from Ser140 to His212 enables nucleophilic attack on the substrate carbonyl, forming TI1. His212 subsequently donates a proton to the leaving-group oxygen in ester hydrolysis or nitrogen in urethane hydrolysis as TI1 collapses. These reactions cleave the ester C–O or urethane C–N bond, respectively, and generate a covalent enzyme intermediate.

During deacylation, His212 activates a water molecule for attack on the intermediate carbonyl, forming TI2. Collapse of TI2 breaks the bond between the carbonyl carbon and the Ser140 oxygen, regenerating the free enzyme. The accompanying changes in key interatomic distances were shown in Figure S17.

The common acylation – deacylation framework is consistent with previous computational studies of urethane-hydrolyzing enzymes^13,27^. However, its implementation depends on the catalytic architecture: UMG-SP2 employs a Ser – Ser – Lys proton-transfer network^27^, whereas ScCut1 uses His212 to activate the nucleophile and protonate the leaving group in both reactions. Computational work on RCL has also compared ester and carbamate hydrolysis, using separate model substrates^66^. The present comparison places both reactions within a single PU-derived molecule and the experimentally determined ScCut1 structure. The same catalytic residues and oxyanion hole accommodate cleavage of both linkage types, but the resulting covalent intermediates differ: ester hydrolysis produces an acyl–serine ester, whereas urethane C–N cleavage produces a carbonate-linked serine intermediate. Thus, the chemical distinction between the two pathways persists beyond leaving-group release and extends to the substrate presented for water attack during deacylation.

**Figure 5.**
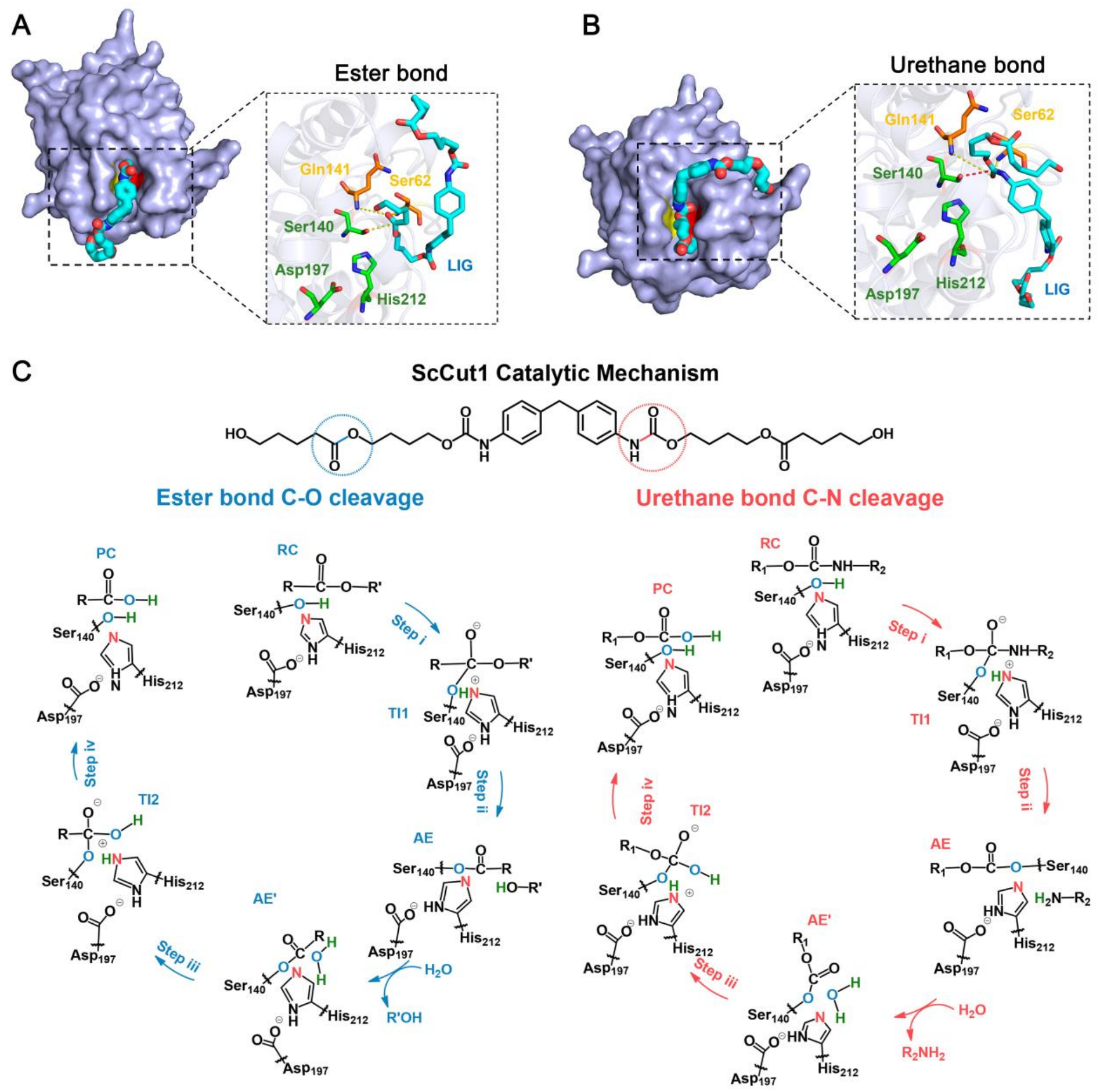
Docked substrate complexes and proposed catalytic mechanisms for cleavage of ester and urethane bonds by ScCut1. **A**, **B**, Docked substrate complexes for hydrolysis of the ester bond (**A**) and the urethane C–N bond (**B**) in the catalytic pocket of ScCut1. Residues selected for mutational analysis are shown as stick representations. The catalytic triad is shown in green, and the oxyanion-hole residues are shown in orange. **C**, Proposed catalytic mechanisms for ScCut1-catalyzed ester- and urethane-bond hydrolysis derived from M06-2X/MM calculations. Both reactions proceed through a classical serine-hydrolase acylation–deacylation mechanism involving the catalytic triad Ser140–His212–Asp197, formation of tetrahedral intermediates TI1 and TI2, and an acyl-enzyme intermediate.

### 3.6 Energy profiles and electric-field effects of ScCut1-mediated ester and urethane cleavage

The QM/MM energy profiles reveal distinct energetic requirements for ester and urethane hydrolysis within the shared acylation–deacylation framework (Figure 6A, B). During acylation, TS1 and TS2 lie 9.7 and 13.0 kcal·mol^-1^ above RC for ester hydrolysis, compared with 22.5 and 28.8 kcal·mol^-1^ for urethane hydrolysis. During deacylation, TS3 lies 14.8 and 27.8 kcal·mol^-1^ above the respective hydrated covalent enzyme intermediates (AE’), while ester TS4 lies slightly higher at 15.3 kcal·mol^-1^ relative to AE’. Apparent activation free energies estimated from the measured kcat values using the Eyring equation are 13.7 kcal·mol^-1^ for pNPB and 20.0 kcal·mol^-1^ for BMC at 30 °C (Figure 3D, E). These overall turnover measurements follow the same qualitative ordering as the calculated chemical steps involving MAB.

Previous QM/MM analysis of Aes72 identified the initial nucleophilic attack as the rate-determining step of urethane hydrolysis^13^. In ScCut1, comparison with ester hydrolysis reveals higher energetic requirements during both the initial nucleophilic attack and subsequent water attack on the covalent intermediate. The energetic demands of urethane hydrolysis therefore extend beyond C–N bond cleavage. The two pathways leave chemically distinct groups attached to Ser140, presenting different substrates for deacylation within the same active site.

Protein-generated electric fields can contribute to catalysis by preferentially stabilizing the charge redistribution accompanying transition-state formation, as demonstrated experimentally for ketosteroid isomerase^67,68^. Their effects depend on the orientation of the reacting groups and the electrostatic requirements of individual reaction steps^69,70^. To examine these features in ScCut1, local electric fields were projected along the reaction axes for key catalytic states (Figure 6C, D). At TS1, the projections are 38.1 and 2.2 MV·cm^-1^ for ester and urethane hydrolysis, respectively; at TS3, they are 64.9 and 32.2 MV·cm^-1^. The larger positive projections in the ester pathway accompany lower calculated energies during nucleophilic attack on both the substrate and the covalent intermediate. The projections decrease from TI1 to TS2 and from TI2 to TS4, indicating that the field changes with the chemical step rather than increasing uniformly upon transition-state formation. Computational studies of RCL have similarly highlighted the influence of substrate geometry and electrostatic interactions on ester and carbamate hydrolysis^66^. In ScCut1, the different field projections accompanying the two pathways suggest that a shared catalytic pocket accommodates both reactions without providing equivalent electrostatic environments. This offers a molecular explanation for the coexistence of dual hydrolytic activity and a strong preference for ester substrates.

This catalytic imbalance also helps explain the product distribution during PBA-PU depolymerization. The major intermediate MW430.21 was identified as BMC, the same urethane-containing substrate used in the kinetic assays. Its accumulation, together with its much lower turnover than pNPB, supports a process in which ester cleavage generates fragments whose further conversion through urethane hydrolysis is slower. ScCut1 can therefore participate in both polymer-chain cleavage and subsequent BMC hydrolysis, but these activities differ substantially in efficiency. Improving urethane hydrolysis offers a route to promoting conversion of accumulated intermediates and increasing monomer release alongside polymer breakdown.

**Figure 6.**
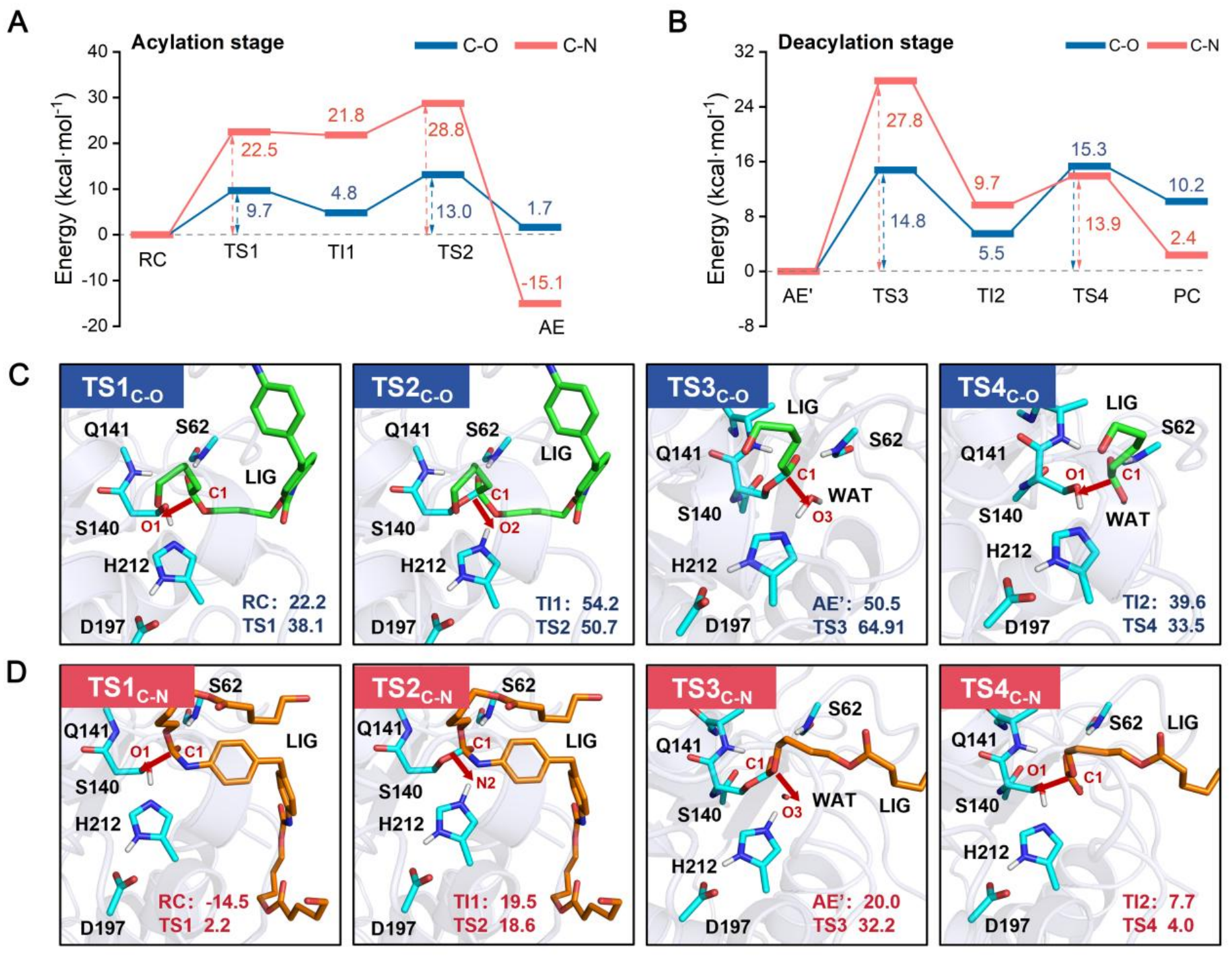
QM/MM energy profiles and electric-field analysis of ester and urethane bonds hydrolysis catalyzed by ScCut1. **A**, **B**) QM/MM energy profiles of the acylation stage (**A**) and deacylation stage (**B**). Blue and red profiles represent the ester and urethane hydrolysis pathways, respectively. Energies are referenced to the corresponding reactant complex (RC) in A and hydrated covalent enzyme intermediate (AE′) in B. Acylation proceeds through TS1, TI1, and TS2 to form AE. Following leaving-product removal and hydration, deacylation proceeds from AE′ through TS3, TI2, and TS4 to the product complex (PC). **C, D**) Optimized transition-state geometries for ester (**C**) and urethane (**D**) hydrolysis, with electric-field projections reported for each transition state and its preceding state. Projection axes are O1–C1 for TS1, C1–O2 (ester) or C1–N2 (urethane) for TS2, O3–C1 for TS3, and C1–O1 for TS4. Red arrows define the positive projection directions. The catalytic triad Ser140–His212–Asp197 and oxyanion-hole residues Ser62 and Gln141 are labeled. Energies and electric fields are reported in kcal·mol^-1^ and MV·cm^-1^, respectively.

### 3.7 Engineering of ScCut1 yields A205E as an improved PU-depolymerizing variant by ProteinMPNN

To further improve the catalytic performance of ScCut1, residues located within the substrate-binding pocket from molecular docking (Figure 4B) were subjected to evolutionary conservation analysis using PSI-BLAST^58^. The resulting position-specific scoring matrix (PSSM^59^) and sequence-logo analysis revealed substantial variability at positions 71, 101, 105, 204, 205, 207, 208 and 213, supporting their selection as engineering targets (Figures S18 and S19). ProteinMPNN^61^ was then applied to redesign these eight pocket residues, generating a total of 96 candidate sequences, while representative variants were constructed and expressed (Table S8), and their catalytic performance was evaluated using both pNPB and PU foam as substrates (Figure 7A; Figure S20). Most substitutions exhibited neutral or detrimental effects on enzyme activity. In contrast, A205E displayed the most pronounced improvement among all variants tested. Its activity toward pNPB increased by approximately 10% compared with wild-type ScCut1. When each enzyme (0.2 mg) was incubated with 50 mg of commercial PU foam in 8 mL of 20 mM Tris–HCl buffer (pH 7.6) at 30 °C for 48 h, PU foam mass loss increased from 41% for wild-type ScCut1 to 82% for A205E (Figure 7A).

Kinetic analysis using BMC showed that A205E exhibited a substantially lower apparent *K*m than ScCut1 (162.4 versus 583.7 μM), accompanied by a decrease in *k*cat from 0.024 s^-1^ for the wild-type enzyme to 0.0077 s^-1^ for A205E (Figure 7B). Its catalytic efficiency *k*cat / *K*m increased modestly from 4.13 × 10^-5^ to 4.73 × 10^-5^ μM^-1^·s^-1^ (Tables S5 and S9). For pNPB, A205E exhibited an increased *k*cat of 940.8 s^-1^ compared with 761.5 s^-1^ for ScCut1, while catalytic efficiency increased from 0.92 to 1.03 μM^-1^·s^-1^ (Figure 7C; Tables S5 and S9). A205E showed a lower apparent *K*m but reduced *k*cat toward BMC, with only modest increases in catalytic efficiency toward BMC and pNPB. Its twofold improvement in PU foam mass loss suggests that altered interactions with the polymeric substrate also contribute to its enhanced degradation performance^71–73^.

To further evaluate A205E against commercial polyurethane materials, blocks of two polyester-based PU foams, RD30/2Qb and RD3050 (4 × 4 × 0.5 cm; approximately 30 mg), were used as substrates. A205E degraded both foams more rapidly than ScCut1 (Figure 7D). After 24 h of treatment with A205E (2 mg in 20 mL of 20 mM Tris–HCl buffer, pH 7.6), obvious fragmentation and collapse of the foam structure were observed, whereas ScCut1 at the same dosage required longer incubation to achieve a similar extent of degradation. With prolonged treatment, foam mass loss reached approximately 85–90% (Figure S21). The improvement across both materials shows that the effect of A205E extends beyond the foam used for initial screening.

To evaluate preparative-scale PU depolymerization, 8 L of cell-free fermentation supernatant containing A205E at 10 mg·L^-1^ (Figure S22) was incubated with 24 g commercial PU foam in a 10-L fermenter at 30 °C. During incubation, the foam progressively collapsed and was converted into fine particulate residues, reaching approximately 75% mass loss after 10 days (Figure 7E; Figure S23). This result extends the activity observed with purified enzyme to a fermentation-derived preparation at increased substrate loading, without chemical depolymerization pretreatment. Analysis of the degradation liquor detected free MDA and AA at concentrations of 18.7 and 21.6 μM, respectively (Figure S24). Their relatively low concentrations, together with the MDA-containing intermediates detected by LC–MS (Figure 3), indicate that substantial polymer breakdown is accompanied by incomplete conversion of the released fragments into monomers. Further hydrolysis of such intermediates is an important component of enzymatic recycling, as demonstrated by PETase–MHETase and HiC–SP2 systems that couple polymer degradation with increased monomer release^21,74^. ScCut1 combines both activities in a single enzyme, but the accumulation of BMC and slow turnover identify urethane-containing intermediates as a target for further engineering. A205E improves direct degradation of commercial PU foam; improving the subsequent conversion of these intermediates would connect this enhanced polymer breakdown more effectively with monomer recovery.

**Figure 7.**
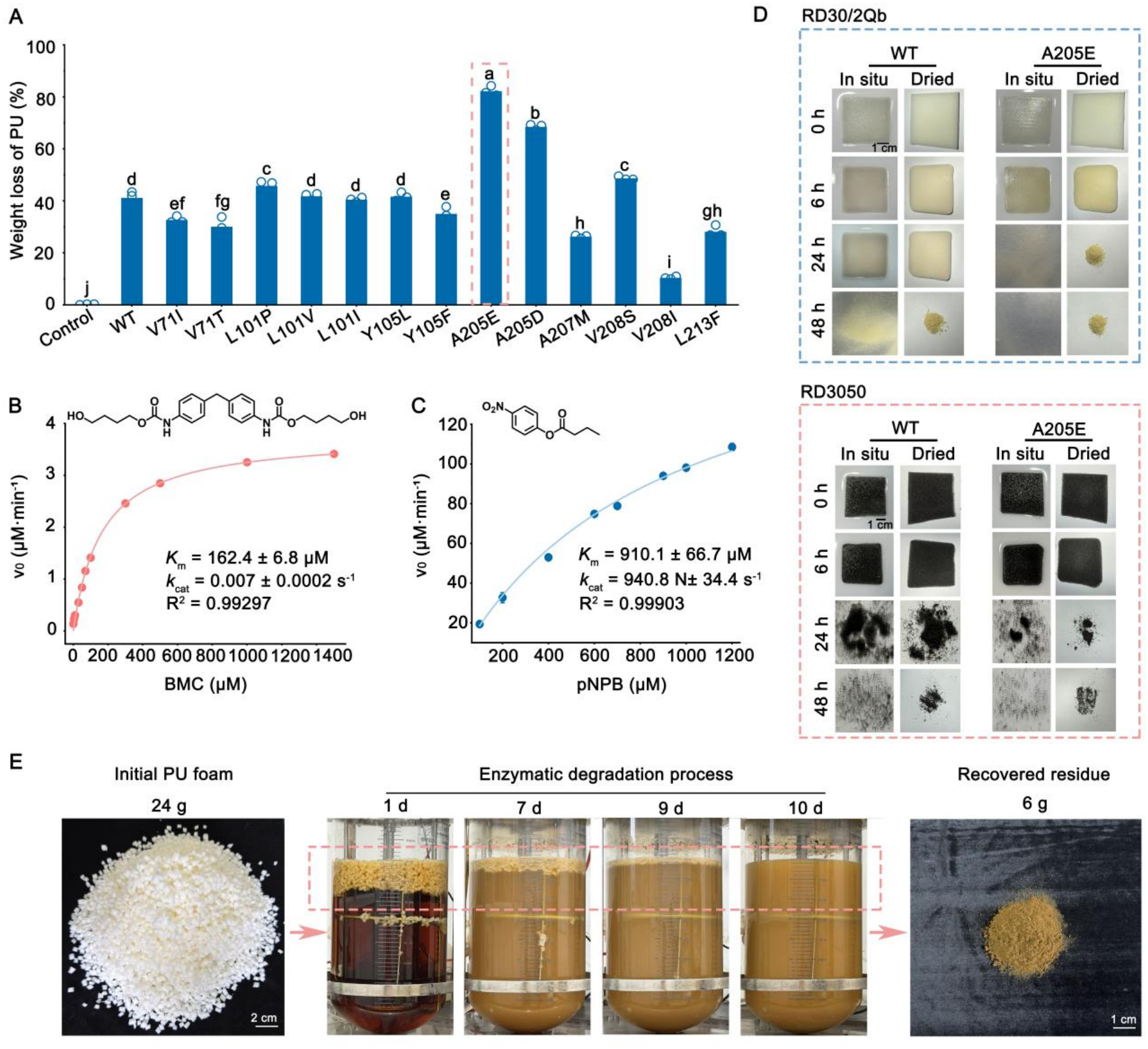
Structure-guided engineering of ScCut1 and polyurethane depolymerization by variant A205E. **A**) Functional evaluation of ScCut1 variants designed by conservation analysis and ProteinMPNN-assisted sequence design. Each variant (0.2 mg) was incubated with 50 mg of commercial PU foam in 8 mL of 20 mM Tris–HCl (pH 7.6) at 30 °C for 48 hours. Activity was evaluated by PU foam mass loss, with A205E highlighted in red. Data are presented as mean ± s.d. (n = 3). Means within columns followed by different letters are significantly different (a, b, c) (*p* < 0.05, one-way ANOVA, Duncan’s multiple range test). **B**, **C**) Michaelis–Menten kinetic analysis of ScCut1-A205E toward the urethane-containing model substrate BMC (**B**) and ester model substrate pNPB (**C**). Data are presented as mean ± s.d. (n = 3). **D**) Time-dependent degradation of PU foam RD30/2Qb and RD3050 by ScCut1 and A205E. The commercial polyester-based PU foam (4 × 4 × 0.5 cm^3^, 30 mg) was mixed with enzyme (2 mg) in 20 mL of Tris-HCl (pH 7.6) at 30 °C for different times. Degradation was visualized by representative images of the foams during in situ treatment and after drying. Representative images are shown. Scale bars: 1 cm. **E**) Time-course degradation of commercial PU foam by A205E in a 10-L fermentation tank. Approximately 8 L of prepared crude enzyme (10 mg·L^-1^) was incubated with 24 g of PU foam at 30 °C for 10 days. Representative images are shown. Scale bars: 2 cm (initial PU foam), 1 cm (recovered residue).

## 4 Discussion

Polyurethane depolymerization represents one of the most challenging problems in plastic recycling because of the intrinsic structural complexity^75^, and PU waste-management technologies remain largely dependent on energy-intensive or chemically demanding processes, highlighting the need for more sustainable bio-recycling approaches^7,76,77^. Enzymatic approaches offer promise. While the microphase-separated organization of soft and hard segments composing of the ester and urethane linkages creates substantial steric and physicochemical barriers to enzymatic attack. Regarding the enzymatic degradation of PU, most reported PU-degrading enzymes preferentially target the ester bond in soft segments of PU^11,12,78^, and discovered urethanases such as UMG-SP1–3^16,27^ and *Ab*PURase^14^ primarily act on urethane-containing oligomers or chemically pretreated substrates (a mixture of *N*-aryl carbamates). The co-degradation of PU by cutinase and urethanase (LCC–GatA250, HiC–SP2)^20,21^ suggests that synergistic action of double bond cleavage is critical for further conversion of PU fragments. Nevertheless, there has been no clear report on PU-degrading enzymes that possess dual functions at present. Although cutinase HiC has been reported to possess activity toward dual ester- and urethane bonds^22^, no 4,4’-methylenedianiline (MDA) was identified from HiC-treated polyether–polyester PU^21^. In this study, we identified the fungal cutinase ScCut1 from *Sarocladium* sp. SC23 and demonstrated its ability to hydrolyze both ester and urethane bonds within a broad range of polyurethane substrates, including untreated commercial PU foams. These findings expand the known catalytic repertoire of fungal cutinases and highlight their potential as biocatalysts for direct polyurethane depolymerization without pretreatment.

The newly discovered PU-degrading enzyme ScCut1 demonstrating function of breaking double bonds raise a central mechanistic question: how can a single catalytic machinery accommodate two chemically distinct bond-cleavage reactions? Previous computational studies on the metagenome-derived urethanases UMG-SP1, UMG-SP2, and Aes72 reveal that urethane hydrolysis proceeds through a classical acylation–deacylation mechanism involving formation of an acyl–enzyme intermediate^13,18,27,79^. These studies further indicate that catalytic efficiency is governed not only by the catalytic residues themselves, but also by substrate positioning, active-site architecture, and stabilization of high-energy reaction intermediates. Using multiscale quantum mechanics/molecular mechanics (QM/MM) simulations, we investigated the atomic-level mechanisms underlying ester- and urethane-bond hydrolysis catalyzed by ScCut1. Our results are consistent with these concepts but uncover a distinct catalytic strategy, in which ScCut1 does not rely on a specialized urethanase scaffold but instead uses a canonical cutinase framework to catalyze both bond-cleavage reactions (Figure. 5C). Within this common catalytic framework, the two pathways differed mainly in their energetic requirements. Within this common catalytic framework, the two pathways differed mainly in their energetic requirements. The calculated activation free-energy barrier for ester-bond hydrolysis was 15.3 kcal·mol^-1^, substantially lower than the 28.8 kcal·mol^-1^ calculated for urethane-bond hydrolysis. This trend agrees qualitatively with the higher catalytic rate measured experimentally for the ester-containing substrate^80,81^ (Figure. 3D, E; Table S5). Apparent activation free energies estimated from the experimental turnover rates showed a similar pattern, with values of approximately 13.76 kcal·mol^-1^ for pNPB hydrolysis and 20.00 kcal·mol^-1^ for BMC. Although these experimental values represent overall catalytic turnover and cannot be directly compared with the barriers of individual elementary steps obtained from QM/MM calculations, both analyses point to a higher energetic requirement for urethane-bond hydrolysis. Together with the detection of products derived from cleavage of both ester and urethane bonds, these results suggest that ScCut1 catalyze both reactions within the same catalytic framework^23^ (Figure. 3). This characteristic distinguishes ScCut1 from most previously reported polyester hydrolases, which generally show little or no activity toward urethane bonds^11,12,78,82^.

Protein-generated electric fields are increasingly recognized as important contributors to enzymatic catalysis by stabilizing charge redistribution along the reaction coordinate and lowering activation barriers^18,68,83,84^. Previous studies on urethanases have further demonstrated that perturbation of the protein electrostatic environment can markedly alter the energetic barrier for urethane-bond hydrolysis^18^. Comparison of the two catalytic pathways of ScCut1 revealed distinct electrostatic environments for ester- and urethane-bond hydrolysis. The ester-hydrolysis pathway exhibited stronger productive electric fields at key transition states and a substantially lower activation barrier, whereas urethane hydrolysis was associated with weaker electrostatic stabilization and a higher energetic requirement for C–N bond cleavage (Figure. 6). These results imply that, although both reactions proceed within the same catalytic framework, the active-site environment stabilizes their transition states to different extents. Such differential electrostatic stabilization may therefore contribute to the distinct catalytic behaviors of ScCut1 toward ester- and urethane-bond hydrolysis.

From the perspective of recycling waste plastics, decomposition of ScCut1 and engineered A205E toward untreated commercial polyurethane foams highlights their potential for direct PU bio-recycling. A205E exhibited a particularly pronounced improvement toward solid PU. Kinetic analysis instead indicated altered behavior toward the urethane-containing substrate, characterized primarily by a lower apparent *K*m rather than increased catalytic turnover, suggesting that interactions with the polymeric substrate may also contribute to its improved depolymerization performance^71–73^. Electric-field analysis further showed an approximately 2 MV·cm^-1^ increase in the productive field associated with urethane-bond hydrolysis in A205E relative to wild-type ScCut1, indicating a modest alteration of the active-site electrostatic environment^18,55^. Although this change alone is unlikely to account for the pronounced improvement in solid PU degradation, it may contribute together with altered substrate interactions to the enhanced performance of A205E. The capacity to directly attack commercial PU foams under mild conditions contrasts with most previously reported urethanases, which have primarily been characterized using model compounds, oligomeric substrates or chemically pretreated materials^13,14,16^. At the same time, the relatively low concentrations of free MDA and AA despite substantial PU mass loss emphasize that polymer degradation does not necessarily correspond to complete monomer release. The detection of multiple MDA-containing intermediates and derivatives (Figure. 3) suggests that a considerable fraction of the degradation products remains in partially hydrolyzed forms. Incomplete depolymerization may reflect the structural and chemical heterogeneity of commercial PU foams, including the presence of non-PU components such as flame retardants, blowing-agent-derived residues and other additives^75,85,86^. Although engineered ScCut1 enables substantial degradation of untreated PU, the present study does not establish a complete carbon or product mass balance during depolymerization. Future engineering should focus not only on accelerating polymer breakdown but also on promoting the further hydrolysis of residual oligomeric and aromatic intermediates to improve the recovery of reusable monomers.

In conclusion, we discover that ScCut1 is a fungal cutinase capable of hydrolyzing both ester and urethane bonds in polyurethane through a common catalytic framework, with the two reactions differing mainly in their energetic requirements and transition-state stabilization. Engineering of ScCut1 yielded the A205E variant with improved degradation of untreated commercial PU. We aim to explore a PU-degrading enzyme possessing both esterase and urethanase activities, thus achieve the cooperative depolymerization of PU plastic waste through double bond cleavage, considering the intrinsic structural complexity. Our research on the catalytic process and mechanism of the bifunctional cutinase ScCut1 could provide a possible paradigm for subsequent enzymatic depolymerization of PU.

## 5 Acknowledgments

This work was supported by the Natural Science Foundation of Jiangsu Province (BT2025030 to Z.C.), the National Natural Science Foundation of China grants (22278219 to J. Z., 32371730 to Z.C., 32270060 and 32570039 to Z.L.), the Fundamental Research Funds for the Central Universities (QTPY2026009 to Z.L.), the Basic Research Program of Jiangsu (BK20250136 to J. Z. and BK20233003 to W.D), and the Postgraduate Research & Practice Innovation Program of Jiangsu Province (26CXJH1566 to X.C.).

## References

1. Nat Microbiol, 2025, 10, 603.

2. J. M. Garcia and M. L. Robertson, Science, 2017, 358, 870–872.

3 M. Y. Khalid, Z. U. Arif, W. Ahmed and H. Arshad, Sustainable Materials and Technologies, 2022, 31, e00382.

4 K. Houssini, J. Li and Q. Tan, Communications Earth & Environment, 2025, 6, 257.

5 G. Rossignolo, G. Malucelli and A. Lorenzetti, Green Chemistry, 2024, 26, 1132–1152.

6 M. Wang and D. Ma, Nature Sustainability, 2023, 6, 1151–1152.

7 V. Tournier, S. Duquesne, F. Guillamot, H. Cramail, D. Taton, A. Marty and I. André, Chem. Rev., 2023, 123, 5612–5701.

8 P. Kwon, Y. Wang, J. Zhou, J. Liu, W. Dong and M. Jiang, Bioresource Technology, 2026, 135204.

9 H. Lu, D. J. Diaz, N. J. Czarnecki, C. Zhu, W. Kim, R. Shroff, D. J. Acosta, B. R. Alexander, H. O. Cole and Y. Zhang, Nature, 2022, 604, 662–667.

10 V. Tournier, C. M. Topham, A. Gilles, B. David, C. Folgoas, E. Moya-Leclair, E. Kamionka, M.-L. Desrousseaux, H. Texier and S. Gavalda, Nature, 2020, 580, 216–219.

11 Y. Jiang, M. Zhang, J. Zhou, Z. Cui, Q. Hong, W. Dong and X. Yan, Journal of Hazardous Materials, 2025, 140108.

12 Z. Jiang, X. Chen, H. Xue, Z. Li, J. Lei, M. Yu, X. Yan, H. Cao, J. Zhou and J. Liu, Journal of Hazardous Materials, 2024, 472, 134493.

13 J. Liu, M. Zheng, Y. Wen, W. Xia, X. Han, J. Zhou, W. Liu, R. Wei, Y. Li and W. Dong, Engineering.

14 Y. Chen, J. Sun, K. Shi, T. Zhu, R. Li, R. Li, X. Liu, X. Xie, C. Ding, W.-C. Geng, J. Ren, W. Shi, Y. Cui and B. Wu, Science, 2025, 390, 503–509.

15 S. Anselmi, Y. Ni, A. Tonoli, J. Wu, Y. Wang, L. Prout, M. Miodownik, J. W. Jeffries and H. C. Hailes, Green Chemistry, 2025, 27, 12176–12186.

16 Y. Branson, S. Söltl, C. Buchmann, R. Wei, L. Schaffert, C. P. S. Badenhorst, L. Reisky, G. Jäger and U. T. Bornscheuer, Angew Chem Int Ed, 2023, 62, e202216220.

17 M. K. Bendtsen, A. Møllebjerg, S. Peña-Díaz, R. Graham, N. C. Petersen, B. N. Isaksen, M. Carstensen, M. B. Johansen, A. Sommerfeldt, A. R. Petersen, I. K. Chuma, C. Ryberg, T. R. Wittenborn, V. Gichuru, H. Wang, C. Scavenius, A. Sandahl and D. E. Otzen, Angew Chem Int Ed, 2026, e6159643.

18 M. Zheng, J. Liu, X. Zhu, J. Chen, Q. Zhang, W. Wang, T. Bayer, U. T. Bornscheuer, R. Wei and W. Dong, ACS Catalysis, 2026, 16, 6577–6588.

19 B. C. Knott, E. Erickson, M. D. Allen, J. E. Gado, R. Graham, F. L. Kearns, I. Pardo, E. Topuzlu, J. J. Anderson, H. P. Austin, G. Dominick, C. W. Johnson, N. A. Rorrer, C. J. Szostkiewicz, V. Copié, C. M. Payne, H. L. Woodcock, B. S. Donohoe, G. T. Beckham and J. E. McGeehan, Proc Natl Acad Sci U S A, 2020, 117, 25476–25485.

20 K. Xin, J. Lu, Q. Zeng, T. Zhang, J. Liu, J. Zhou, W. Dong and M. Jiang, Biotechnology Journal, 2024, 19, 2300723.

21 S. Sun, S. Subramaniyan, G. Ranjani, L. Cid Gomes, D. Bernin, T. Bayer, U. T. Bornscheuer, M. Hakkarainen and P.-O. Syrén, ChemSusChem, 2026, 19, e202502633.

22 F. Di Bisceglie, F. Quartinello, R. Vielnascher, G. M. Guebitz and A. Pellis, Polymers (Basel), 2022, 14, 411.

23 J. Liu, Q. Zeng, H. Lei, K. Xin, A. Xu, R. Wei, D. Li, J. Zhou, W. Dong and M. Jiang, Journal of Hazardous Materials, 2023, 448, 130776.

24 J. de Witt, R. Molitor, J. Gätgens, C. Ortmann De Percin Northumberland, L. Kruse, T. Polen, B. Wynands, K. van Goethem, S. Thies, K. Jaeger and N. Wierckx, Microbial Biotechnology, 2024, 17, e14362.

25 Z. Li, X. Ye, M. Liu, C. Xia, L. Zhang, X. Luo, T. Wang, Y. Chen, Y. Zhao and Y. Qiao, The ISME Journal, 2019, 13, 2223–2235.

26 M. W. H. Pinkse, P. M. Uitto, M. J. Hilhorst, B. Ooms and A. J. R. Heck, Anal. Chem., 2004, 76, 3935–3943.

27 P. Paiva, L. M. C. Teixeira, R. Wei, W. Liu, G. Weber, J. P. Morth, P. Westh, A. R. Petersen, M. B. Johansen and A. Sommerfeldt, Chemical science, 2025, 16, 2437–2452.

28. Z. Otwinowski and W. Minor, 1997.

29 A. J. McCoy, R. W. Grosse-Kunstleve, P. D. Adams, M. D. Winn, L. C. Storoni and R. J. Read, Applied Crystallography, 2007, 40, 658–674.

30 E. Potterton, P. Briggs, M. Turkenburg and E. Dodson, Biological Crystallography, 2003, 59, 1131–1137.

31 G. N. Murshudov, P. Skubák, A. A. Lebedev, N. S. Pannu, R. A. Steiner, R. A. Nicholls, M. D. Winn, F. Long and A. A. Vagin, Biological crystallography, 2011, 67, 355–367.

32 P. Emsley and K. Cowtan, Biological crystallography, 2004, 60, 2126–2132.

33 A. T. Brünger, Nature, 1992, 355, 472–475.

34 B. Karunarathna, J. D. Wanniarachchi, M. A. B. Prashantha and K. K. Govender, J Mol Model, 2023, 29, 255.

35 G. M. Morris, R. Huey, W. Lindstrom, M. F. Sanner, R. K. Belew, D. S. Goodsell and A. J. Olson, J Comput Chem, 2009, 30, 2785–2791.

36 O. Trott and A. J. Olson, J Comput Chem, 2010, 31, 455–461.

37 K. Crampon, A. Giorkallos, M. Deldossi, S. Baud and L. A. Steffenel, Drug discovery today, 2022, 27, 151–164.

38 L. Pinzi and G. Rastelli, International journal of molecular sciences, 2019, 20, 4331.

39 W. Humphrey, A. Dalke and K. Schulten, Journal of molecular graphics, 1996, 14, 33–38.

40 M. H. M. Olsson, C. R. Søndergaard, M. Rostkowski and J. H. Jensen, J. Chem. Theory Comput., 2011, 7, 525–537.

41 M. J. Frisch, G. W. Trucks, H. B. Schlegel, G. E. Scuseria, M. A. Robb, J. R. Cheeseman, G. Scalmani, V. Barone, G. A. Petersson and H. Nakatsuji, Phys Rev B, 1988, 37, 785–789.

42 V. Zoete, M. A. Cuendet, A. Grosdidier and O. Michielin, J Comput Chem, 2011, 32, 2359–2368.

43 S. Metz, J. Kästner, A. A. Sokol, T. W. Keal and P. Sherwood, WIREs Comput Mol Sci, 2014, 4, 101–110.

44. F. Furche, R. Ahlrichs, C. Hättig, W. Klopper, M. Sierka and F. T. Weigend, Mol. Sci, 2014, 4, 91–100.

45 W. Smith, C. W. Yong and P. M. Rodger, Molecular Simulation, 2002, 28, 385–471.

46 B. R. Brooks, R. E. Bruccoleri, B. D. Olafson, D. J. States, S. Swaminathan and M. Karplus, J Comput Chem, 1983, 4, 187–217.

47 B. R. Brooks, C. L. Brooks, A. D. Mackerell, L. Nilsson, R. J. Petrella, B. Roux, Y. Won, G. Archontis, C. Bartels, S. Boresch, A. Caflisch, L. Caves, Q. Cui, A. R. Dinner, M. Feig, S. Fischer, J. Gao, M. Hodoscek, W. Im, K. Kuczera, T. Lazaridis, J. Ma, V. Ovchinnikov, E. Paci, R. W. Pastor, C. B. Post, J. Z. Pu, M. Schaefer, B. Tidor, R. M. Venable, H. L. Woodcock, X. Wu, W. Yang, D. M. York and M. Karplus, J Comput Chem, 2009, 30, 1545–1614.

48 Y. Zhao and D. G. Truhlar, Theor Chem Account, 2008, 120, 215–241.

49 W. J. Hehre, R. Ditchfield and J. A. Pople, The Journal of Chemical Physics, 1972, 56, 2257–2261.

50 R. Krishnan, J. S. Binkley, R. Seeger and J.A. Pople, The Journal of chemical physics, 1980, 72, 650–654.

51 M. Zheng, Y. Li, W. Dong, Q. Zhang and W. Wang, ACS Sustainable Chem. Eng., 2024, 12, 10252–10259.

52 M. Zheng, Y. Li, Q. Zhang and W. Wang, Environmental Science & Technology, 2024, 58, 20049–20059.

53 M. Zheng, Y. Li, W. Dong, W. Zhang, S. Feng, Q. Zhang and W. Wang, ACS Sustainable Chem. Eng., 2022, 10, 7341–7348.

54 W. Peng, S. Yan, X. Zhang, L. Liao, J. Zhang, S. Shaik and B. Wang, J. Am. Chem. Soc., 2022, 144, 20484–20494.

55 S. S. Chaturvedi, S. Vargas, P. Ajmera and A. N. Alexandrova, J. Am. Chem. Soc., 2024, 146, 16670–16680.

56 W. Diao, S. Yan, J. D. Farrell, B. Wang, F. Ye and Z. Wang, ACS Catal., 2022, 12, 12488–12499.

57 M. Zheng, X. Zhu, Y. Li, Q. Zhang, W. Dong and W. Wang, ACS EST Eng., 2024, 4, 2306–2316.

58 S. F. Altschul and E. V. Koonin, Trends in biochemical sciences, 1998, 23, 444–447.

59 J. Zahiri, O. Yaghoubi, M. Mohammad-Noori, R. Ebrahimpour and A. Masoudi-Nejad, Genomics, 2013, 102, 237–242.

60. J. Dauparas, I. Anishchenko, N. Bennett, H. Bai, R. J. Ragotte, L. F. Milles, B. I. M. Wicky, A. Courbet, R. J. De Haas, N. Bethel, P. J. Y. Leung, T. F. Huddy, S. Pellock, D. Tischer, F. Chan, B. Koepnick, H. Nguyen, A. Kang, B. Sankaran, A. K. Bera, N. P. King and D. Baker, Science, 2022, 378, 49–56.

61 K. H. Sumida, R. Núñez-Franco, I. Kalvet, S. J. Pellock, B. I. Wicky, L. F. Milles, J. Dauparas, J. Wang, Y. Kipnis and N. Jameson, Journal of the American Chemical Society, 2024, 146, 2054.

62 J. Li, C. Li, W. Xiao, D. Yuan, G. Wan and L. Ma, Analytical biochemistry, 2008, 373, 389–391.

63 Y. Akutsu, T. Nakajima-Kambe, N. Nomura and T. Nakahara, Appl Environ Microbiol, 1998, 64, 62–67.

64 A. Nicolas, M. Egmond, C. T. Verrips, J. de Vlieg, S. Longhi, C. Cambillau and C. Martinez, Biochemistry, 1996, 35, 398–410.

65 A. N. Shirke, D. Basore, G. L. Butterfoss, R. Bonneau, C. Bystroff and R. A. Gross, Proteins, 2016, 84, 60–72.

66 V. de Sousa Batista, K. Ṡwiderek and V. Moliner, J Am Chem Soc, 2026, 148, 8795–8811.

67 Y. Wu and S. G. Boxer, J Am Chem Soc, 2016, 138, 11890–11895.

68 S. D. Fried, S. Bagchi and S. G. Boxer, Science, 2014, 346, 1510–1514.

69 P. Kędzierski, M. Moskal and W. A. Sokalski, J Phys Chem B, 2021, 125, 11606–11616.

70 Y. Wu, S. D. Fried and S. G. Boxer, J Am Chem Soc, 2020, 142, 9993–9998.

71 M. I. Sanchez and A. Y. Ting, Nat Methods, 2020, 17, 167–174.

72 D. B. Northrop, J. Chem. Educ., 1998, 75, 1153.

73 R. Otten, R. A. P. Pádua, H. A. Bunzel, V. Nguyen, W. Pitsawong, M. Patterson, S. Sui, S. L. Perry, A. E. Cohen, D. Hilvert and D. Kern, Science, 2020, 370, 1442–1446.

74 B. C. Knott, E. Erickson, M. D. Allen, J. E. Gado, R. Graham, F. L. Kearns, I. Pardo, E. Topuzlu, J. J. Anderson, H. P. Austin, G. Dominick, C. W. Johnson, N. A. Rorrer, C. J. Szostkiewicz, V. Copié, C. M. Payne, H. L. Woodcock, B. S. Donohoe, G. T. Beckham and J. E. McGeehan, Proc Natl Acad Sci U S A, 2020, 117, 25476–25485.

75 A. Raczyńska, A. Góra and I. André, Biotechnology Advances, 2024, 77, 108439.

76 R. Wei, T. Tiso, J. Bertling, K. O’Connor, L. M. Blank and U. T. Bornscheuer, Nature Catalysis, 2020, 3, 867–871.

77 Y. Chen, X. He, J. Yan, X. Zhu, Y. Wang, A. Xu, J. Liu, W. Dong and M. Jiang, Journal of Hazardous Materials, 2026, 141750.

78 J. Liu, K. Xin, T. Zhang, Y. Wen, D. Li, R. Wei, J. Zhou, Z. Cui, W. Dong and M. Jiang, Appl Environ Microbiol, 2024, 90, e01477–23.

79 K. Swiderek, K. Arafet, V. de Sousa Batista, D. Grajales-Hernández, F. López-Gallego and V. Moliner, Journal of the American Chemical Society, 2025, 147, 42511–42523.

80 L. Teixeira, P. Paiva, M. B. Johansen, A. Sommerfeldt, A. R. Petersen, L. Rotilio, A. Sandahl, J. P. Morth, P. Westh and D. E. Otzen, ACS Catalysis, 2025, 15, 14728–14740.

81 X. Wang, R. Li, W. Cui, Q. Li and J. Yao, Scientific Reports, 2018, 8, 7042.

82 J. Ru, X. Chen, X. Dong, L. Hu, J. Zhang and Y. Yang, Journal of Hazardous Materials, 2024, 480, 136159.

83 J. J. Ruiz-Pernia, K. Swiderek, J. Bertran, V. Moliner and I. Tunon, Journal of Chemical Theory and Computation, 2024, 20, 1783–1795.

84 C. Zheng, Z. Ji, I. I. Mathews and S. G. Boxer, Nature chemistry, 2023, 15, 1715–1721.

85 A. Magnin, E. Pollet, V. Phalip and L. Avérous, Biotechnol Adv, 2020, 39, 107457.

86 P. Sahu, J. Saini, R. Raval, C. Lin and S. Selvaraj, Materials Today Sustainability, 2025, 101267.

