## Supplementary Materials for "Mechanistic basis for the dual hydrolysis of ester and urethane bonds by a newly identified cutinase in polyurethane depolymerization"

#### **Supplementary Tables**:

**Table S1** List of bacterial and fungal strains used in this study.

| Strains | Genotype or phenotype | Resource reference |
| --- | --- | --- |
| **Strains** | | |
| *Sarocladium* sp. SC23 | Wild type (WT) isolate from Northeastern Coniferous Forest soil.<br>(GDMCC No. 63578) | This study |
| ***Escherichia coli*** | | |
| DH5α | Host strain for cloning | Life Technologies |
| BL21 (DE3) | Host strain for expressing vectors | Life Technologies |

**Table S2** List of plasmids used in this study.

| Plasmids | Genotype or phenotype | Resource reference |
| --- | --- | --- |
| pEFαA | Expression vector, $Zeocin^r$ | Lab collection |
| pEFαA-ScCut1 | pEFαA derivative carrying ScCut1 without signal peptide | This study |
| pEFαA-$ScCut1^{G61A}$ | pEFαA derivative carrying $ScCut1^{G61A}$ without signal peptide | This study |
| pEFαA-$ScCut1^{S62A}$ | pEFαA derivative carrying $ScCut1^{S62A}$ without signal peptide | This study |
| pEFαA-$ScCut1^{T63A}$ | pEFαA derivative carrying $ScCut1^{T63A}$ without signal peptide | This study |
| pEFαA-$ScCut1^{E64A}$ | pEFαA derivative carrying $ScCut1^{E64A}$ without signal peptide | This study |
| pEFαA-$ScCut1^{V65A}$ | pEFαA derivative carrying $ScCut1^{V65A}$ without signal peptide | This study |
| pEFαA-$ScCut1^{T70A}$ | pEFαA derivative carrying $ScCut1^{T70A}$ without signal peptide | This study |
| pEFαA-$ScCut1^{L101A}$ | pEFαA derivative carrying $ScCut1^{L101A}$ without signal peptide | This study |
| pEFαA-$ScCut1^{N104A}$ | pEFαA derivative carrying $ScCut1^{N104A}$ without signal peptide | This study |
| pEFαA-$ScCut1^{Y105A}$ | pEFαA derivative carrying $ScCut1^{Y105A}$ without signal peptide | This study |
| pEFαA-$ScCut1^{Y139A}$ | pEFαA derivative carrying $ScCut1^{Y139A}$ without signal peptide | This study |
| pEFαA-$ScCut1^{S140A}$ | pEFαA derivative carrying $ScCut1^{S140A}$ without signal peptide | This study |
| pEFαA-$ScCut1^{D197A}$ | pEFαA derivative carrying $ScCut1^{D197A}$ without signal peptide | This study |
| pEFαA-$ScCut1^{A205F}$ | pEFαA derivative carrying $ScCut1^{A205F}$ without signal peptide | This study |
| pEFαA-$ScCut1^{A207F}$ | pEFαA derivative carrying $ScCut1^{A207F}$ without signal peptide | This study |
| pEFαA-$ScCut1^{V208A}$ | pEFαA derivative carrying $ScCut1^{V208A}$ without signal peptide | This study |
| pEFαA-$ScCut1^{H212A}$ | pEFαA derivative carrying $ScCut1^{H212A}$ | This study |

| | | |
| --- | --- | --- |
| | without signal peptide | |
| pEFαA-ScCut1$^{L213A}$ | pEFαA derivative carrying ScCut1$^{L213A}$ without signal peptide | This study |
| pEFαA-ScCut1$^{S214A}$ | pEFαA derivative carrying ScCut1$^{S214A}$ without signal peptide | This study |
| pEFαA-ScCut1$^{G216A}$ | pEFαA derivative carrying ScCut1$^{G216}$ without signal peptide | This study |
| pEFαA-ScCut1$^{V71L}$ | pEFαA derivative carrying ScCut1$^{V71L}$ without signal peptide | This study |
| pEFαA-ScCut1$^{V71I}$ | pEFαA derivative carrying ScCut1$^{V71I}$ without signal peptide | This study |
| pEFαA-ScCut1$^{V71T}$ | pEFαA derivative carrying ScCut1$^{V71T}$ without signal peptide | This study |
| pEFαA-ScCut1$^{L101P}$ | pEFαA derivative carrying ScCut1$^{L101P}$ without signal peptide | This study |
| pEFαA-ScCut1$^{L101V}$ | pEFαA derivative carrying ScCut1$^{L101V}$ without signal peptide | This study |
| pEFαA-ScCut1$^{L101I}$ | pEFαA derivative carrying ScCut1$^{L101I}$ without signal peptide | This study |
| pEFαA-ScCut1$^{Y105L}$ | pEFαA derivative carrying ScCut1$^{Y105L}$ without signal peptide | This study |
| pEFαA-ScCut1$^{Y105F}$ | pEFαA derivative carrying ScCut1$^{Y105F}$ without signal peptide | This study |
| pEFαA-ScCut1$^{A205S}$ | pEFαA derivative carrying ScCut1$^{A205S}$ without signal peptide | This study |
| pEFαA-ScCut1$^{A205E}$ | pEFαA derivative carrying ScCut1$^{A205E}$ without signal peptide | This study |
| pEFαA-ScCut1$^{A205D}$ | pEFαA derivative carrying ScCut1$^{A205D}$ without signal peptide | This study |
| pEFαA-ScCut1$^{A207M}$ | pEFαA derivative carrying ScCut1$^{A207M}$ without signal peptide | This study |
| pEFαA-ScCut1$^{V208S}$ | pEFαA derivative carrying ScCut1$^{V208S}$ without signal peptide | This study |
| pEFαA-ScCut1$^{V208I}$ | pEFαA derivative carrying ScCut1$^{V208I}$ without signal peptide | This study |
| pEFαA-ScCut1$^{L213W}$ | pEFαA derivative carrying ScCut1$^{L213W}$ without signal peptide | This study |
| pEFαA-ScCut1$^{L213H}$ | pEFαA derivative carrying ScCut1$^{L213H}$ without signal peptide | This study |
| pEFαA-ScCut1$^{L213F}$ | pEFαA derivative carrying ScCut1$^{L213F}$ without signal peptide | This study |

**Table S3** List of the primers used in this study.

| Primer | Sequence | Function |
| --- | --- | --- |
| pEFαA-ScCut1-F | 5'- cggccgtctcggatcggtaccATGGAAGACGTCTCCGCCA -3' | Expression of ScCut1 without SP |
| pEFαA-ScCut1-R | 5'- gagatgagtttttgttctagaTTAatgatgatgatgatgatgCAGCTTGGAAGCCAGGAA -3' | Expression of ScCut1 without SP |
| pEFαA-$ScCut1^{G61A}$-F | 5'- ATCTTCGCCCGCgccTCCACCGAGGTTGGAAACATG -3' | Expression of $ScCut1^{G61A}$ without SP |
| pEFαA-$ScCut1^{G61A}$-R | 5'- GAggcGCGGGCGAAGATGAGAACGACGTCGCC -3' | Expression of $ScCut1^{G61A}$ without SP |
| pEFαA-$ScCut1^{S62A}$ -F | 5'- TgccACCGAGGTTGGAAACATGGGTACCGTCG -3' | Expression of $ScCut1^{S62A}$ without SP |
| pEFαA-$ScCut1^{S62A}$ -R | 5'- TTCCAACCTCGGTggcACCGCGGGCGAAGATGAG -3' | Expression of $ScCut1^{S62A}$ without SP |
| pEFαA-$ScCut1^{T63A}$ -F | 5'- gccGAGGTTGGAAACATGGGTACCGTCGTCGG -3' | Expression of $ScCut1^{T63A}$ without SP |
| pEFαA-$ScCut1^{T63A}$ -R | 5'- ATGTTTCCAACCTCggcGGAACCGCGGGCGAAGAT -3' | Expression of $ScCut1^{T63A}$ without SP |
| pEFαA-$ScCut1^{E64A}$ -F | 5'- ACCgccGTTGGAAACATGGGTACCGTCGTCGG -3' | Expression of $ScCut1^{E64A}$ without SP |
| pEFαA-$ScCut1^{E64A}$ -R | 5'- ATGTTTCCAACggcGGTGGAACCGCGGGCGAA -3' | Expression of $ScCut1^{E64A}$ without SP |
| pEFαA-$ScCut1^{V65A}$ -F | 5'- ACCGAGgccGGAAACATGGGTACCGTCGTCGG -3' | Expression of $ScCut1^{V65A}$ without SP |
| pEFαA-$ScCut1^{V65A}$ -R | 5'- ATGTTTCCggcCTCGGTGGAACCGCGGGCGAA -3' | Expression of $ScCut1^{V65A}$ without SP |
| pEFαA-$ScCut1^{T70A}$ -F | 5'- TTGGAAACATGGGTgccGTCGTCGGCCCGGGTCTG -3' | Expression of $ScCut1^{T70A}$ without SP |
| pEFαA-$ScCut1^{T70A}$ -R | 5'- ggcACCCATGTTTCCAACCTCGGTGGAACCGC -3' | Expression of $ScCut1^{T70A}$ without SP |
| pEFαA-$ScCut1^{L101A}$ -F | 5'- GCTTgccTCCACAAACTACCTCCCTGGAGGCA -3' | Expression of $ScCut1^{L101A}$ without SP |
| pEFαA-$ScCut1^{L101A}$ -R | 5'- AGTTTGTGGAggcAAGCGCAGCATAGTCGACACC -3' | Expression of $ScCut1^{L101A}$ without SP |
| pEFαA-$ScCut1^{N104A}$ -F | 5'- TTCTGTCCACAgccTACCTCCCTGGAGGCACCG -3' | Expression of $ScCut1^{N104A}$ without SP |
| pEFαA-$ScCut1^{N104A}$ -R | 5'- GTAggcTGTGGACAGAAGCGCAGCATAGTCGA -3' | Expression of $ScCut1^{N104A}$ without SP |

| | | |
|---|---|---|
| pEFαA-$ScCut1^{Y105A}$ -F | 5'- TTCTGTCCACAAACgccCTCCCTGGAGGCACCGAT -3' | Expression of $ScCut1^{Y105A}$ without SP |
| pEFαA-$ScCut1^{Y105A}$ -R | 5'- ggcGTTTGTGGACAGAAGCGCAGCATAGTCGA -3' | Expression of $ScCut1^{Y105A}$ without SP |
| pEFαA-$ScCut1^{Y139A}$ -F | 5'- TGTCCGGCgccAGCCAAGGCGCAGCTGTCGTC -3 | Expression of $ScCut1^{Y139A}$ without SP |
| pEFαA-$ScCut1^{Y139A}$ -R | 5'- TTGGCTggcGCCGGACACGACGATCTTAGCGT -3 | Expression of $ScCut1^{Y139A}$ without SP |
| pEFαA-$ScCut1^{S140A}$ -F | 5'- TGTCCGGCTACgccCAAGGCGCAGCTGTCGTC -3' | Expression of $ScCut1^{S140A}$ without SP |
| pEFαA-$ScCut1^{S140A}$ -R | 5'- TTGggcGTAGCCGGACACGACGATCTTAGCGT -3' | Expression of $ScCut1^{S140A}$ without SP |
| pEFαA-$ScCut1^{D197A}$ -F | 5'- GCgccACCGTCTGCGATGGCAACCTTGCCGCT -3' | Expression of $ScCut1^{D197A}$ without SP |
| pEFαA-$ScCut1^{D197A}$ -R | 5'- ATCGCAGACGGTggcGCGGACGAGACCGCCGCA -3' | Expression of $ScCut1^{D197A}$ without SP |
| pEFαA-$ScCut1^{A205F}$ -F | 5'- CAACCTTttcGCTGCTGTCCTGGCCCCTCACC -3' | Expression of $ScCut1^{A205F}$ without SP |
| pEFαA-$ScCut1^{A205F}$ -R | 5'- CAGCAGCgaaAAGGTTGCCATCGCAGACGGTG -3' | Expression of $ScCut1^{A205F}$ without SP |
| pEFαA-$ScCut1^{A207F}$ -F | 5'- TTGCTGCTttcGTCCTGGCCCCTCACCTGAGC -3' | Expression of $ScCut1^{A207F}$ without SP |
| pEFαA-$ScCut1^{A207F}$ -R | 5'- CAGGACgaaAGCAGCAAGGTTGCCATCGCAGA -3' | Expression of $ScCut1^{A207F}$ without SP |
| pEFαA-$ScCut1^{V208A}$ -F | 5'- TTGCCGCTGCTgccCTGGCCCCTCACCTGAGC -3' | Expression of $ScCut1^{V208A}$ without SP |
| pEFαA-$ScCut1^{V208A}$ -R | 5'- CAGggcAGCAGCGGCAAGGTTGCCATCGCAGA -3' | Expression of $ScCut1^{V208A}$ without SP |
| pEFαA-$ScCut1^{H212A}$ -F | 5'- CTgccCTGAGCTACGGTGGCGATGTCGACGAG -3' | Expression of $ScCut1^{H212A}$ without SP |
| pEFαA-$ScCut1^{H212A}$ -R | 5'- ACCGTAGCTCAGggcAGGGGCCAGGACAGCAGC -3' | Expression of $ScCut1^{H212A}$ without SP |
| pEFαA-$ScCut1^{L213A}$ -F | 5'- CTCACgccAGCTACGGTGGCGATGTCGACGAG -3' | Expression of $ScCut1^{L213A}$ without SP |
| pEFαA-$ScCut1^{L213A}$ -R | 5'- ACCGTAGCTggcGTGAGGGGCCAGGACAGCAG -3' | Expression of $ScCut1^{L213A}$ without SP |
| pEFαA-$ScCut1^{S214A}$ -F | 5'- TCACCTGgccTACGGTGGCGATGTCGACGAGG -3' | Expression of $ScCut1^{S214A}$ without SP |
| pEFαA-$ScCut1^{S214A}$ -R | 5'- CACCGTAggcCAGGTGAGGGGCCAGGACAGCA -3' | Expression of $ScCut1^{S214A}$ without SP |
| pEFαA-$ScCut1^{G216A}$ -F | 5'- TGAGCTACgccGGCGATGTCGACGAGGCTGCC -3' | Expression of $ScCut1^{G216A}$ without SP |

| | | |
|---|---|---|
| pEFαA-$ScCut1^{G216A}$ -R | 5'- ATCGCCggcGTAGCTCAGGTGAGGGGCCAGGA -3' | Expression of $ScCut1^{G216A}$ without SP |
| pEFαA-$ScCut1^{V71L}$ -F | 5'- ACATGGGTACCcttGTCGGCCCGGGTCTGAAG -3' | Expression of $ScCut1^{V71L}$ without SP |
| pEFαA-$ScCut1^{V71L}$ -R | 5'- GACaagGGTACCCATGTTTCCAACCTCGGTGG -3' | Expression of $ScCut1^{V71L}$ without SP |
| pEFαA-$ScCut1^{V71I}$ -F | 5'- ACATGGGTACCatcGTCGGCCCGGGTCTGAAG -3' | Expression of $ScCut1^{V71I}$ without SP |
| pEFαA-$ScCut1^{V71I}$ -R | 5'- GACgatGGTACCCATGTTTCCAACCTCGGTGG -3' | Expression of $ScCut1^{V71I}$ without SP |
| pEFαA-$ScCut1^{V71T}$ -F | 5'- AACATGGGTACCaccGTCGGCCCGGGTCTGAAG -3' | Expression of $ScCut1^{V71T}$ without SP |
| pEFαA-$ScCut1^{V71T}$ -R | 5'- ACggtGGTACCCATGTTTCCAACCTCGGTGGA -3' | Expression of $ScCut1^{V71T}$ without SP |
| pEFαA-$ScCut1^{L101P}$ -F | 5'- GCTTcccTCCACAAACTACCTCCCTGGAGGCA -3' | Expression of $ScCut1^{L101P}$ without SP |
| pEFαA-$ScCut1^{L101P}$ -R | 5'- AGTTTGTGGAgggAAGCGCAGCATAGTCGACACC -3' | Expression of $ScCut1^{L101P}$ without SP |
| pEFαA-$ScCut1^{L101V}$ -F | 5'- TGCGCTTgtcTCCACAAACTACCTCCCTGGAG -3' | Expression of $ScCut1^{L101V}$ without SP |
| pEFαA-$ScCut1^{L101V}$ -R | 5'- TTGTGGAgacAAGCGCAGCATAGTCGACACCC -3' | Expression of $ScCut1^{L101V}$ without SP |
| pEFαA-$ScCut1^{L101I}$ -F | 5'- TGCGCTTatcTCCACAAACTACCTCCCTGGAG -3' | Expression of $ScCut1^{L101I}$ without SP |
| pEFαA-$ScCut1^{L101I}$ -R | 5'- TTGTGGAgatAAGCGCAGCATAGTCGACACCC -3' | Expression of $ScCut1^{L101I}$ without SP |
| pEFαA-$ScCut1^{Y105L}$ -F | 5'- TGTCCACAAACctgCTCCCTGGAGGCACCGAT -3' | Expression of $ScCut1^{Y105L}$ without SP |
| pEFαA-$ScCut1^{Y105L}$ -R | 5'- GAGcagGTTTGTGGACAGAAGCGCAGCATAGT -3' | Expression of $ScCut1^{Y105L}$ without SP |
| pEFαA-$ScCut1^{Y105F}$ -F | 5'- CACAAACttcCTCCCTGGAGGCACCGATTCGC -3' | Expression of $ScCut1^{Y105F}$ without SP |
| pEFαA-$ScCut1^{Y105F}$ -R | 5'- CAGGGAGgaaGTTTGTGGACAGAAGCGCAGCA -3' | Expression of $ScCut1^{Y105F}$ without SP |
| pEFαA-$ScCut1^{A205S}$-F | 5'- AACCTTagcGCTGCTGTCCTGGCCCCTCACCT -3' | Expression of $ScCut1^{A205S}$ without SP |
| pEFαA-$ScCut1^{A205S}$ -R | 5'- ACAGCAGCgctAAGGTTGCCATCGCAGACGGT -3' | Expression of $ScCut1^{A205S}$ without SP |
| pEFαA-$ScCut1^{A205E}$-F | 5'- AACCTTgagGCTGCTGTCCTGGCCCCTCACCT -3' | Expression of $ScCut1^{A205E}$ without SP |
| pEFαA-$ScCut1^{A205E}$ -R | 5'- ACAGCAGCctcAAGGTTGCCATCGCAGACGGT -3' | Expression of $ScCut1^{A205E}$ without SP |

| | | |
|---|---|---|
| pEFαA-$ScCut1^{A205D}$-F | 5'- AACCTTgacGCTGCTGTCCTGGCCCCTCACCT -3' | Expression of $ScCut1^{A205D}$ without SP |
| pEFαA-$ScCut1^{A205D}$ -R | 5'- ACAGCAGCgtcAAGGTTGCCATCGCAGACGGT -3' | Expression of $ScCut1^{A205D}$ without SP |
| pEFαA-$ScCut1^{A207M}$-F | 5'- AACCTTGCCGCTatgGTCCTGGCCCCTCACCTG -3' | Expression of $ScCut1^{A207M}$ without SP |
| pEFαA-$ScCut1^{A207M}$ -R | 5'- ACcatAGCGGCAAGGTTGCCATCGCAGACGGT -3' | Expression of $ScCut1^{A207M}$ without SP |
| pEFαA-$ScCut1^{V208S}$-F | 5'- TTGCCGCTGCTagcCTGGCCCCTCACCTGAGC -3' | Expression of $ScCut1^{V208S}$ without SP |
| pEFαA-$ScCut1^{V208S}$ -R | 5'- CAGgctAGCAGCGGCAAGGTTGCCATCGCAGA -3' | Expression of $ScCut1^{V208S}$ without SP |
| pEFαA-$ScCut1^{V208I}$-F | 5'- TTGCCGCTGCTatcCTGGCCCCTCACCTGAGC -3' | Expression of $ScCut1^{V208I}$ without SP |
| pEFαA-$ScCut1^{V208I}$ -R | 5'- CAGgatAGCAGCGGCAAGGTTGCCATCGCAGA -3' | Expression of $ScCut1^{V208I}$ without SP |
| pEFαA-$ScCut1^{L213H}$-F | 5'- CTCACcacAGCTACGGTGGCGATGTCGACGAG -3' | Expression of $ScCut1^{L213H}$ without SP |
| pEFαA-$ScCut1^{L213H}$ -R | 5'- ACCGTAGCTgtgGTGAGGGGCCAGGACAGCAG -3' | Expression of $ScCut1^{L213H}$ without SP |
| pEFαA-$ScCut1^{L213F}$-F | 5'- CTCACttcAGCTACGGTGGCGATGTCGACGAG -3' | Expression of $ScCut1^{L213F}$ without SP |
| pEFαA-$ScCut1^{L213F}$ | 5'- ACCGTAGCTgaaGTGAGGGGCCAGGACAGCAG -3' | Expression of $ScCut1^{L213F}$ without SP |

rms used for homologous recombination and the poly-histidine tag (His-tag).

**Table S4** Representative candidate degrading enzyme genes from the CC21 genome.

| Hits | Protein Mass | No. of Unique Peptide | Sequence Header | GenBank accession |
| --- | --- | --- | --- | --- |
| 1 | 24651.52 | 12 | >GME10346_g [mRNA] locus=Scaffold14:289746:290504:+ | KAH8169207.1 |
| 2 | 62100.54 | 6 | >GME8675_g [mRNA] locus=Scaffold36:149151:150851:- | KAH8178420.1 |
| 3 | 255585.13 | 1 | >GME6190_g [mRNA] locus=Scaffold4:1869523:1877122:- | KAH8171501.1 |
| 4 | 74024.6 | 1 | >GME6175_g [mRNA] locus=Scaffold4:1816557:1818653:- | KAH8171518.1 |
| 5 | 67859.09 | 1 | >GME9314_g [mRNA] locus=Scaffold31:40219:42267:+ | KAH8171105.1 |
| 6 | 62043.99 | 3 | >GME1397_g [mRNA] locus=Scaffold1:2016091:2017805:+ | KAH8175904.1 |
| 7 | 19340.19 | 1 | >GME8969_g [mRNA] locus=Scaffold9:267520:268275:+ | KAH8169903.1\| |
| 8 | 56422.99 | 1 | >GME13532_g [mRNA] locus=Scaffold25:106439:107971:+ | WP_006311326.1 |
| 9 | 49631.93 | 1 | >GME6518_g [mRNA] locus=Scaffold7:172353:173726:+ | WJK75344.1 |
| 10 | 31323.75 | 1 | >GME5345_g [mRNA] locus=Scaffold12:929095:929943:+ | KAH8169787.1\| |

**Table S5** Kinetic parameters of ScCut1 toward pNPB and BMC.

| **Substrate** | **Specific activity ($U·mg^{-1}$)** | **$V_{max}$ ($μM·min^{-1}$)** | **$K_m$ (μM)** | **$k_{cat}$ ($s^{-1}$)** | **$k_{cat}$ / $K_m$ ($μM^{-1}·s^{-1}$)** |
| --- | --- | --- | --- | --- | --- |
| pNPB | 2064.9 ± 212.3 | 80.5 ±8.3 | 823.1 ± 123.7 | 761.5 ± 78.3 | 0.92 ± 0.16 |
| BMC | 0.065 ± 0.009 | 5.01 ± 0.07 | 583.7 ± 123.8 | 0.024 ± 0.003 | (4.13 ± 1.06) × $10^{-5}$ |

**Table S6** Data collection and refinement statistics of crystals.

| | **ScCut1** |
| --- | --- |
| *Data collection* | |
| Space group | *C2* |
| Unit-cell | |
| $a$, $b$, $c$ [Å] | 121.46, 37.76, 166.27 |
| $\alpha$ /$\beta$ /$\gamma$ (°) | 90 /108.74 /90 |
| Resolution (Å) | 50-1.98 (2.03-1.98) |
| Unique reflections | 50312 (3370) |
| Redundancy | 10.4 (8.0) |
| Completeness (%) | 99.8 (97.6) |
| Average I/σ(I) | 7.6 (2.5) |
| CC 1/2* | 0.989 (0.749) |
| *Refinement* | |
| $R_{work}$ (95% data) | 0.210 (0.269) |
| $R_{free}$ (5% data) | 0.250 (0.343) |
| Rmsd bonds (Å) | 0.008 |
| Rmsd angles (°) | 1.09 |
| Dihedral angles | |
| Most favored (%) | 98.16 |
| Allowed (%) | 1.84 |
| Disallowed (%) | 0.0 |
| no. of non-H atoms / average B [$Å^2$] | |
| Protein | 5458/29.9 |
| Water | 523/32.8 |
| PDB ID code | **43MG** |

**Table S7** Predicted and model $pK\mathrm{a}$ values of ionizable residues in ScCut1.

| Group | $pK\mathrm{a}$ | model-$pK\mathrm{a}$ |
| --- | --- | --- |
| ASP53 | 2.65 | 3.80 |
| ASP96 | 2.91 | 3.80 |
| ASP111 | 3.19 | 3.80 |
| ASP120 | 4.26 | 3.80 |
| ASP152 | 3.43 | 3.80 |
| ASP155 | 3.75 | 3.80 |
| ASP169 | 2.89 | 3.80 |
| ASP175 | 1.03 | 3.80 |
| ASP185 | 3.69 | 3.80 |
| ASP197 | 2.60 | 3.80 |
| ASP201 | 2.09 | 3.80 |
| ASP218 | 5.24 | 3.80 |
| ASP220 | 3.79 | 3.80 |
| ASP224 | 3.11 | 3.80 |
| GLU41 | 5.38 | 4.50 |
| GLU64 | 4.90 | 4.50 |
| GLU81 | 4.23 | 4.50 |
| GLU115 | 4.63 | 4.50 |
| GLU117 | 4.86 | 4.50 |
| GLU123 | 4.91 | 4.50 |
| GLU151 | 4.01 | 4.50 |
| GLU221 | 3.96 | 4.50 |
| HIS147 | 11.33 | 6.50 |
| HIS212 | 6.52 | 6.50 |
| HIS231 | 6.28 | 6.50 |
| HIS232 | 6.03 | 6.50 |
| HIS233 | 4.85 | 6.50 |

| | | |
|---|---|---|
| HIS234 | 6.64 | 6.50 |
| HIS235 | 5.41 | 6.50 |
| HIS236 | 5.98 | 6.50 |
| CYS51 | 99.99 | 9.00 |
| CYS129 | 99.99 | 9.00 |
| CYS166 | 11.30 | 9.00 |
| CYS191 | 99.99 | 9.00 |
| CYS200 | 99.99 | 9.00 |
| TYR97 | 13.80 | 10.00 |
| TYR105 | 10.23 | 10.00 |
| TYR139 | 12.97 | 10.00 |
| TYR187 | 18.07 | 10.00 |
| TYR215 | 14.53 | 10.00 |
| LYS45 | 12.40 | 10.50 |
| LYS77 | 11.14 | 10.50 |
| LYS119 | 11.62 | 10.50 |
| LYS128 | 9.90 | 10.50 |
| LYS133 | 10.01 | 10.50 |
| LYS158 | 9.84 | 10.50 |
| LYS160 | 9.42 | 10.50 |
| LYS174 | 10.03 | 10.50 |
| LYS186 | 8.77 | 10.50 |
| LYS188 | 10.75 | 10.50 |
| LYS229 | 10.25 | 10.50 |
| ARG60 | 11.62 | 12.50 |
| ARG78 | 12.37 | 12.50 |
| ARG82 | 12.29 | 12.50 |
| ARG83 | 13.37 | 12.50 |
| ARG86 | 12.47 | 12.50 |
| ARG113 | 12.54 | 12.50 |

| | | |
|---|---|---|
| ARG148 | 14.68 | 12.50 |
| ARG173 | 12.34 | 12.50 |
| ARG178 | 12.14 | 12.50 |
| ARG196 | 14.07 | 12.50 |
| N+37 | 7.73 | 8.00 |

**Table S8** ProteinMPNN-guided amino-acid substitutions at selected substrate-binding pocket residues of ScCut1.

| **Position** | **WT** | **Suggested** |
|---|---|---|
| 71 | V | L, I, T |
| 101 | L | P, V, I |
| 105 | Y | L, F, A |
| 205 | A | S, E, D |
| 207 | A | M |
| 208 | V | A, S, I |
| 213 | L | H, F |

**Table S9** Kinetic parameters of ScCut1-A205E toward pNPB and BMC.

| **Substrate** | **Specific activity** ($U·mg^{-1}$) | $V_{max}$ ($μM·min^{-1}$) | $K_m$ (μM) | $k_{cat}$ ($s^{-1}$) | $k_{cat}$ / $K_m$ ($μM^{-1}·s^{-1}$) |
|---|---|---|---|---|---|
| pNPB | 2314.4 ± 84.8 | 187.4 ± 6.8 | 910.1 ± 66.7 | 940.8 ± 34.4 | 1.03 ± 0.08 |
| BMC | 0.019 ± 0.0006 | 3.78 ± 0.12 | 162.4 ± 14.2 | 0.007 ± 0.0002 | $(4.73 ± 0.44) × 10^{-5}$ |

**Supplementary Figures**:

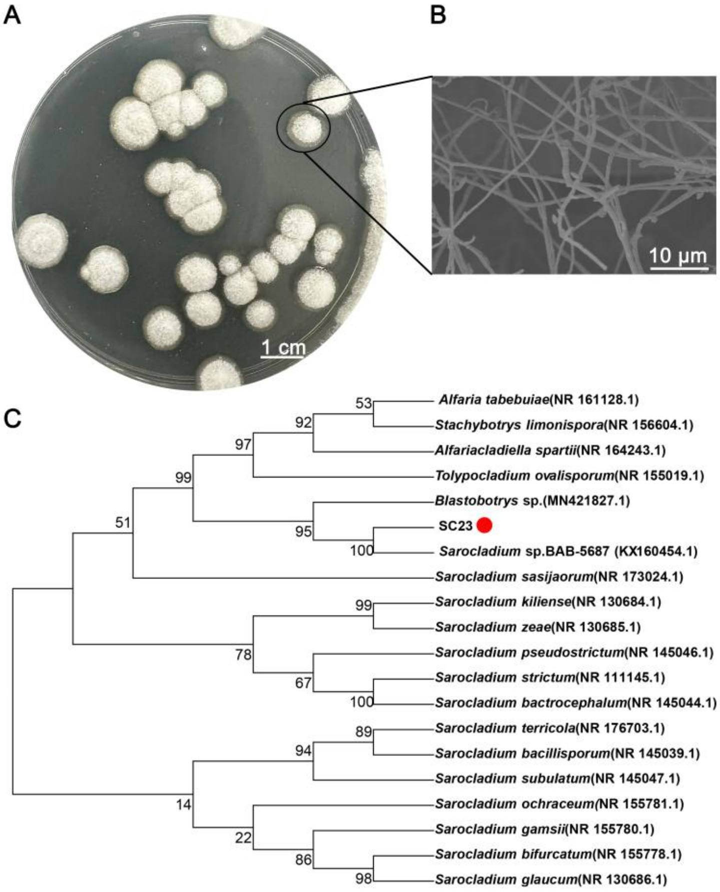


**Figure S1.** Morphological observation and phylogenetic identification of strain SC23. **A**) Colony morphology of strain SC23 grown on PDA medium. Scale bar: 1 cm. **B**) Mycelial morphology observation of strain SC23 by scanning electron microscopy (SEM). Scale bar: 10 μm. **C**) Phylogenetic identification of strain SC23 with related fungal species based on ITS sequence analysis. Bootstrap values are shown at the nodes. SC23 is indicated by a red dot and clusters with members of the genus *Sarocladium*, supporting its assignment as *Sarocladium* sp. SC23.

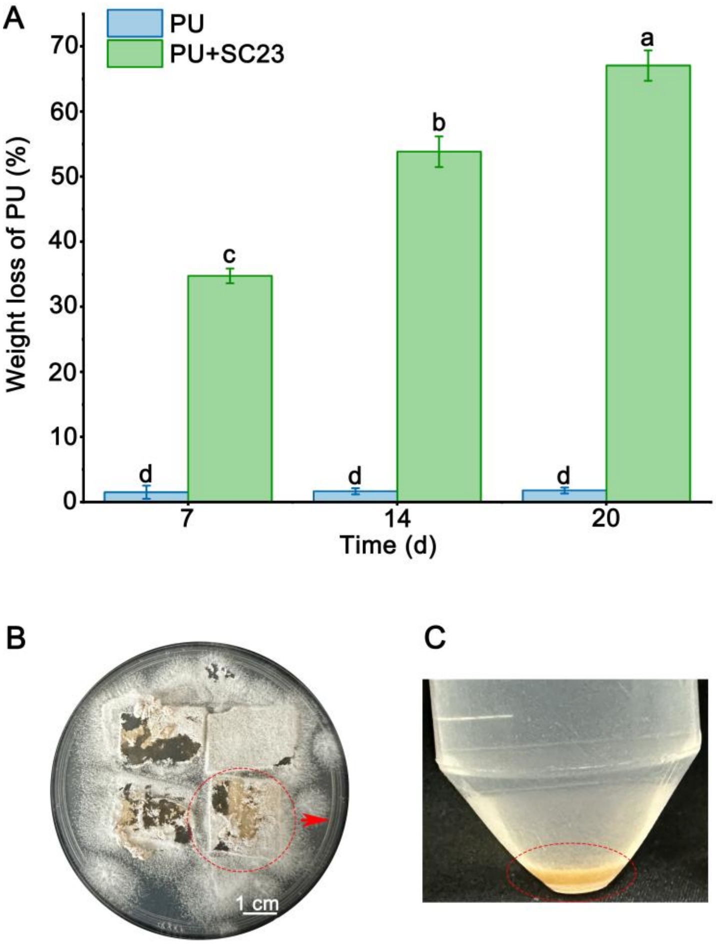


**Figure S2.** Degradation of commercial PU foam by SC23. **A**) Weight loss of PU foam after incubation with SC23 for 7, 14 and 20 days in 50 mL MSM flasks. The initial amount of PU foam was 50 mg. Data are presented as mean ± s.d. (n = 4). Means within columns followed by different letters are significantly different (a, b, c) ($p < 0.05$, one-way ANOVA, Duncan’s multiple range test). **B**) Incubation of SC23 on PU foam-contained agar plates for 20 days. Fungal mycelia densely colonized the foam surface, and disruption of the mycelium-covered region revealed a hollowed and fragile foam structure. Scale bar: 1 cm. **C**) Residual PU foam after removal of attached fungal biomass with sodium hypochlorite. The foam was converted into fragmented, powder-like residues, indicating severe degradation of the polymer matrix.

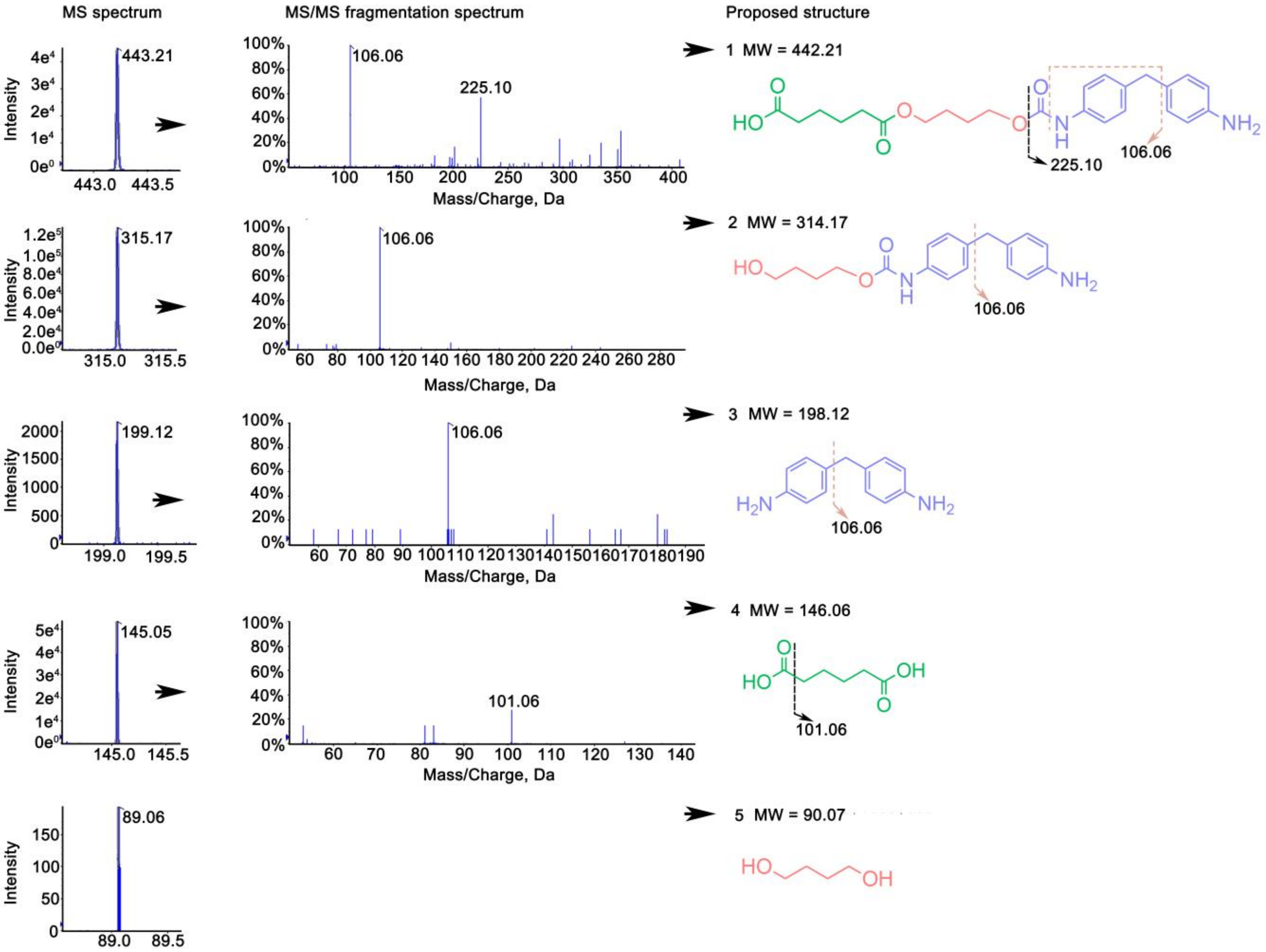


**Figure S3.** LC–MS/MS identification of degradation products released from PBA-PU during SC23-mediated depolymerization. MS spectra, MS/MS fragmentation spectra and proposed chemical structures of representative degradation products generated from PBA-PU after treatment with SC23. Three major products were identified in positive-ion mode ($[M+H]^+$), including MDA-containing intermediates with $m/z$ values of 443.21 and 315.17, and the final product 4,4′-methylenedianiline (MDA, $m/z$ 199.12). Adipic acid (AA, $m/z$ 145.05) and 1,4-butanediol (BDO, $m/z$ 89.08) were detected in negative-ion mode ($[M-H]^-$). Fragment ions used for structural assignment are indicated in the MS/MS spectra and proposed structures.

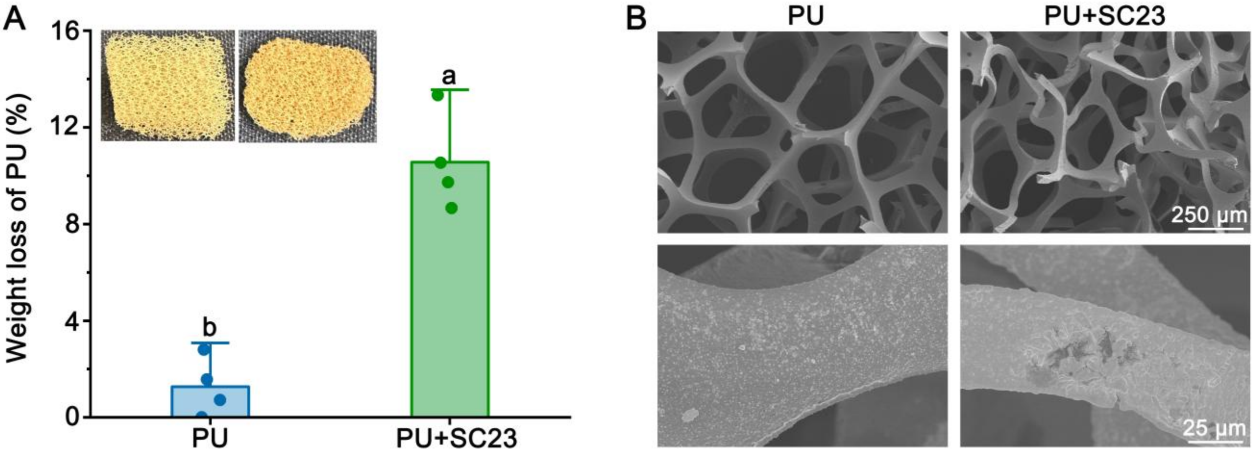



**Figure S4.** Degradation of polyether-based polyurethane foam by SC23. **A**) Weight loss of polyether-based polyurethane (PU) foam incubated with SC23 for 20 days in 50 mL MSM flasks. The initial amount of PU foam was 50 mg. Representative images of PU foam after treatment were shown above the bars. Data are presented as mean ± s.d. (n = 4). Means within columns followed by different letters are significantly different (a and b) ($p < 0.05$, one-way ANOVA, Duncan’s multiple range test). **B**) SEM observation of the surface morphology of polyether-based PU foam after SC23 treatment. Scale bars: 250 µm (upper), 25 µm (lower).

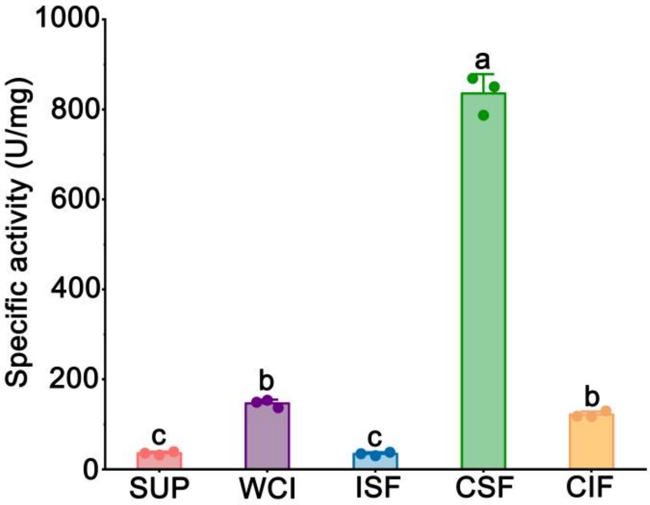


**Figure S5.** Distribution of esterase activity among different cellular fractions of strain SC23. Specific activity toward pNPB was measured in the culture supernatant (SUP), whole-cell lysate (WCI), intracellular soluble fraction (ISF), CHAPS-soluble fraction (CSF) and CHAPS-insoluble fraction (CIF). The highest esterase activity was detected in the CSF, indicating that the major hydrolytic activity was enriched in the CHAPS-soluble cell-wall-associated fraction. Data are presented as mean ± s.d. (n = 3). Means within columns followed by different letters are significantly different (a, b, c) ($p < 0.05$, one-way ANOVA, Duncan’s multiple range test).

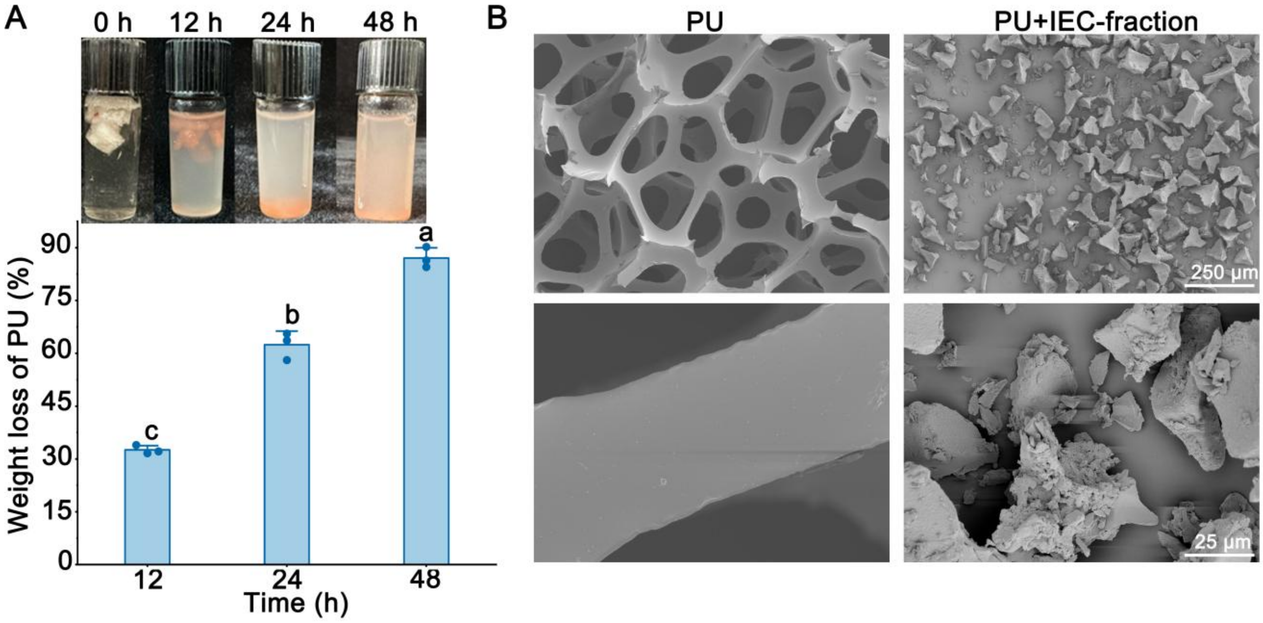


**Figure S6. Degradation of PU foam by purified IEC-fraction.** **A**) Weight loss of PU foam after treatment with purified IEC-fraction. Hydrolysis of PU foam (20 mg) was performed with purified IEC-fraction (4 mL, 25 $\mu g \cdot mL^{-1}$) in 20 mM Tris-HCl buffer (pH 7.6) at 30 °C for 48 hours. Representative images of PU foam after treatment are shown above the bars. Data are presented as mean ± s.d. (n = 3). Means within columns followed by different letters are significantly different (a, b, c) ($p < 0.05$, one-way ANOVA followed by Duncan’s multiple range test). **B**) SEM analysis of the surface morphology of PU foam after treatment with purified IEC-fraction. Scale bars: 250 μm (upper), lower (25 μm).

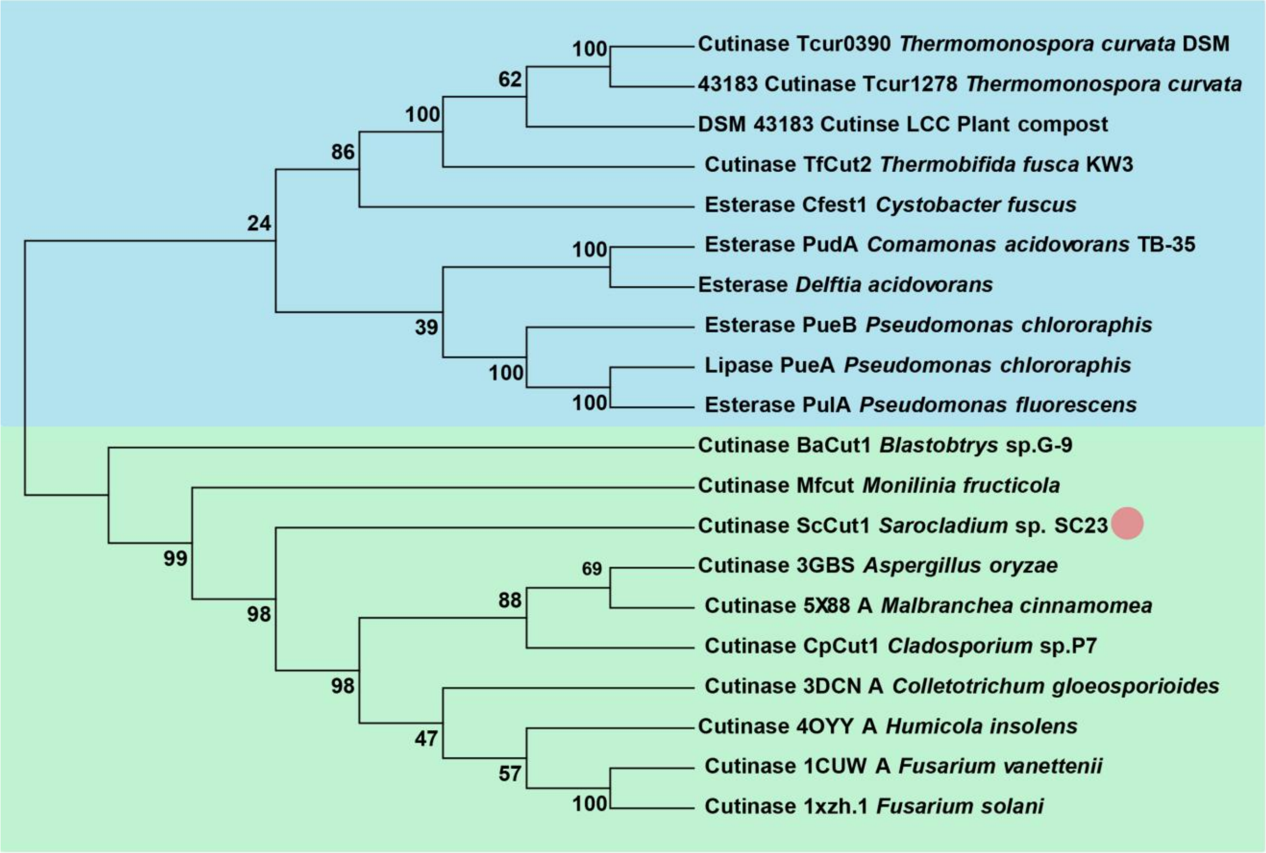



**Figure S7**. Phylogenetic analysis of ScCut1 with representative polyester-degrading enzymes. The blue-shaded region indicates bacterial polyester-degrading enzymes, whereas the green-shaded region indicates fungal cutinases. Bootstrap values are shown at the nodes. ScCut1 from *Sarocladium* sp. SC23 is indicated by a red dot. ScCut1 clusters within the fungal cutinase clade and is clearly separated from bacterial polyester-degrading enzymes such as PudA[1] and LCC[2], supporting its classification as a fungal cutinase.

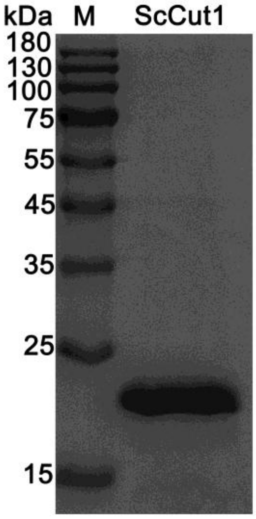


**Figure S8.** SDS-PAGE analysis of purified recombinant ScCut1.

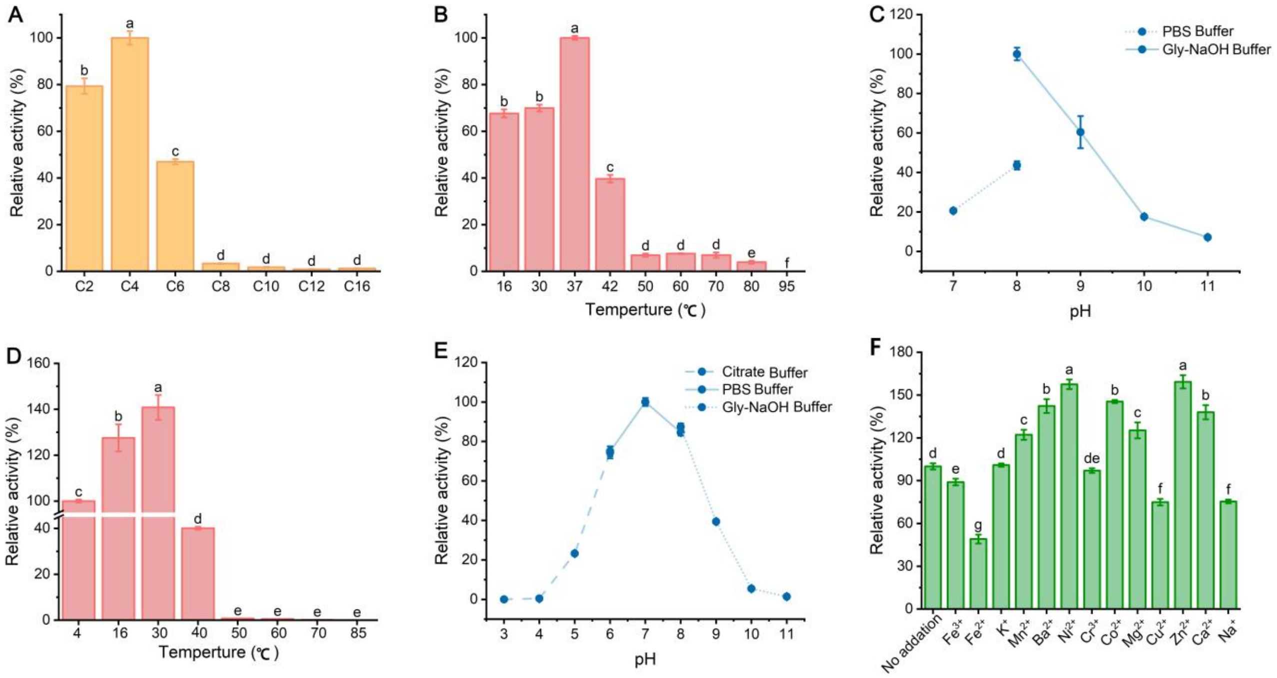


**Figure S9.** Biochemical properties of recombinant ScCut1. **A**) Substrate spectrum of ScCut1 using p-nitrophenyl esters with different chain lengths as the substrates. **B**) Optimal temperature of ScCut1. The optimal temperature was determined in 20 mM Tris-HCl buffer (pH 7.6) containing 1 mM C4 for 10 min at various temperatures (16 to 95 °C). **C**) Optimal pH of ScCut1. The optimal pH was determined at 30 °C in buffers of various pH values (7.0 to 11.0). **D**) Thermostability of ScCut1. The enzyme was incubated at temperatures ranging from 4 to 85 °C for 12 hours. The enzyme was incubated in buffers with pH values ranging from 3.0 to 11.0 for 12 hours. **E**) pH stability of ScCut1. **F**) Effects of metal ions on esterase activity of ScCut1. Data are presented as mean ± s.d. (n = 3). Means within columns followed by different letters are significantly different (a, b, c) ($p < 0.05$, one-way ANOVA, Duncan’s multiple range test).

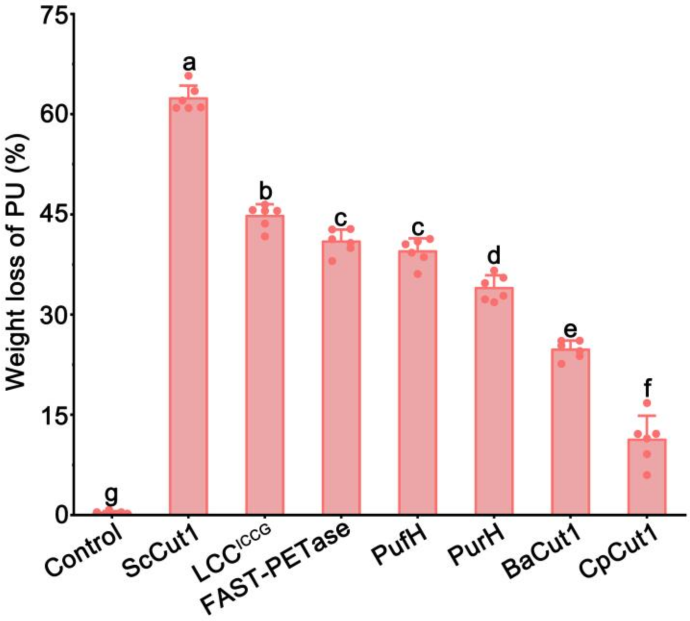


**Figure S10.** Comparative degradation of PU foam by ScCut1 and representative polyester-hydrolyzing cutinases. Weight loss of commercial PU foam after treatment with ScCut1 and representative polyester-hydrolyzing cutinases, including $LCC^{ICCG}$[3], FAST-PETase[4], PufH[5],

PurH[6], BaCut1[7] and CpCut1[8]. Reactions were performed under the respective optimized hydrolysis conditions for each enzyme using 5 nmol enzymes for 80 hours. ScCut1 showed the highest PU foam-degrading activity among the tested enzymes, producing approximately 62% weight loss. Data are presented as mean ± s.d. (n = 6). Means within columns followed by different letters are significantly different (a, b, c) ($p < 0.05$, one-way ANOVA, Duncan’s multiple range test).

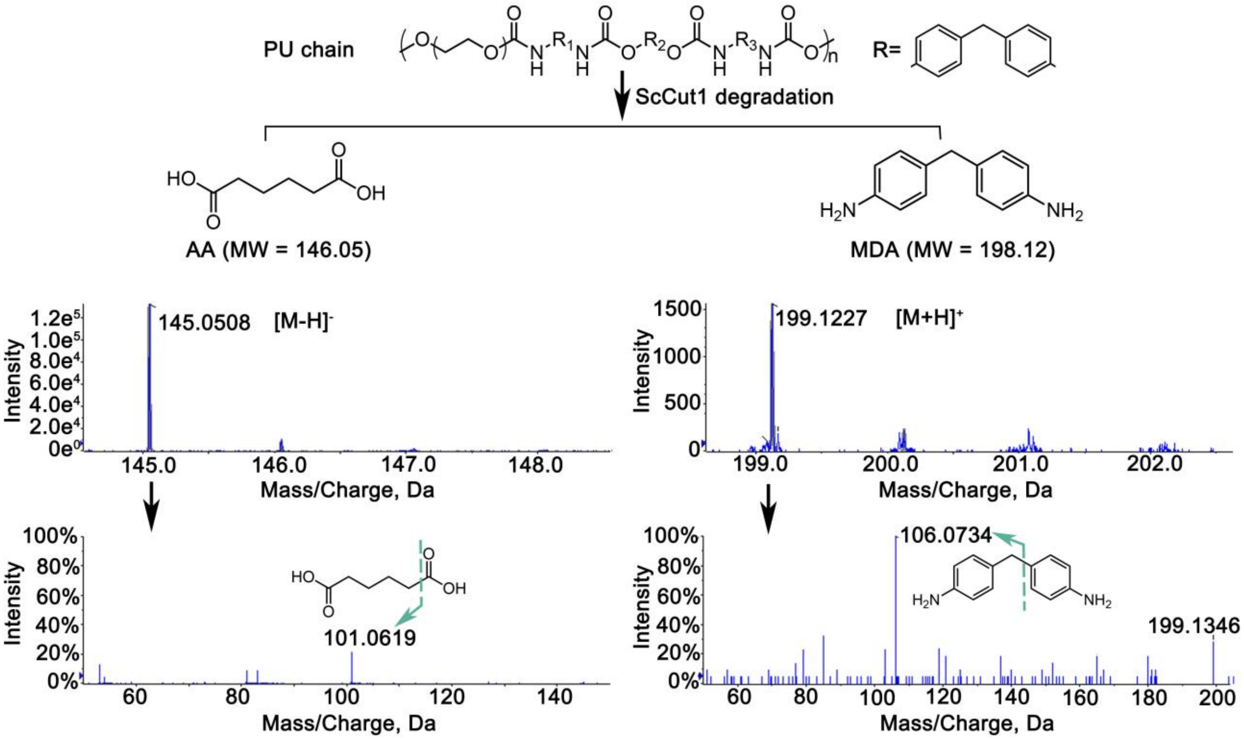


**Figure S11.** LC–MS/MS identification of representative degradation products released from PU foam after ScCut1 depolymerization. Proposed cleavage of the PU chain by ScCut1 and LC–MS/MS identification of adipic acid (AA) and 4,4′-methylenedianiline (MDA) released from PU foam after enzymatic treatment. AA was detected in negative-ion mode at *m/z*

145.0508 ($[M-H]^-$), and MDA was detected in positive-ion mode at *m/z* 199.1227 ($[M+H]^+$). Product assignments were further supported by MS/MS fragmentation spectra, with characteristic fragment ions at *m/z* 101.0619 for AA and *m/z* 106.0734 for MDA.

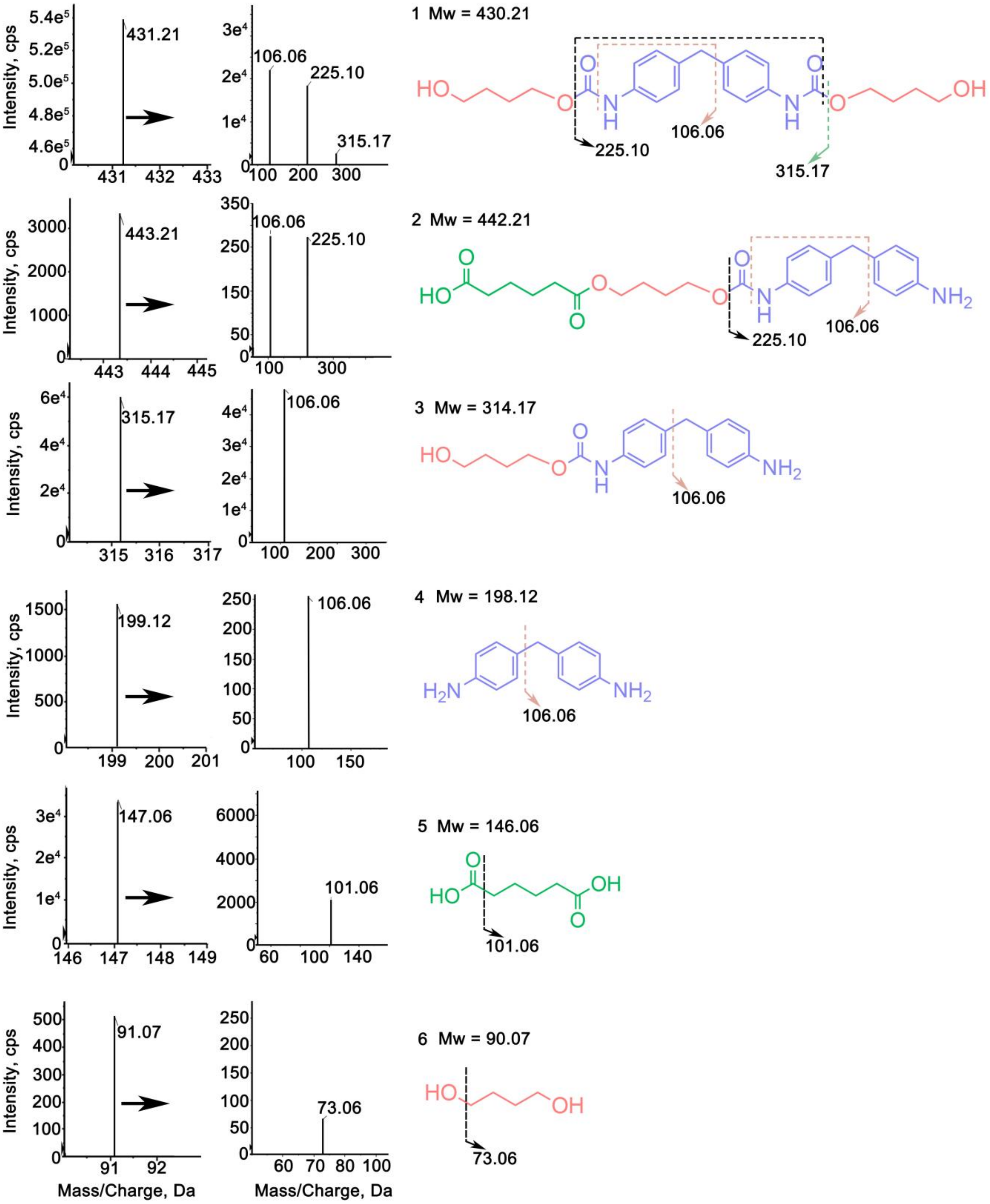



**Figure S12.** LC–MS/MS identification of degradation products released from PBA-PU after ScCut1 depolymerization. Extracted ion chromatograms, MS spectra, MS/MS fragmentation spectra and proposed chemical structures of representative degradation products generated from PBA-PU after treatment with ScCut1. Six major products were identified in positive-ion mode ($[M+H]^+$), including MDA-containing intermediates with *m/z* values of 431.21, 443.21 and 315.17, and final products corresponding to 4,4′-methylenedianiline (MDA, *m/z* 199.12), adipic acid (AA, *m/z* 147.06) and 1,4-butanediol (BDO, *m/z* 91.07). Fragment ions used for structural assignment are indicated in the MS/MS spectra and proposed structures.

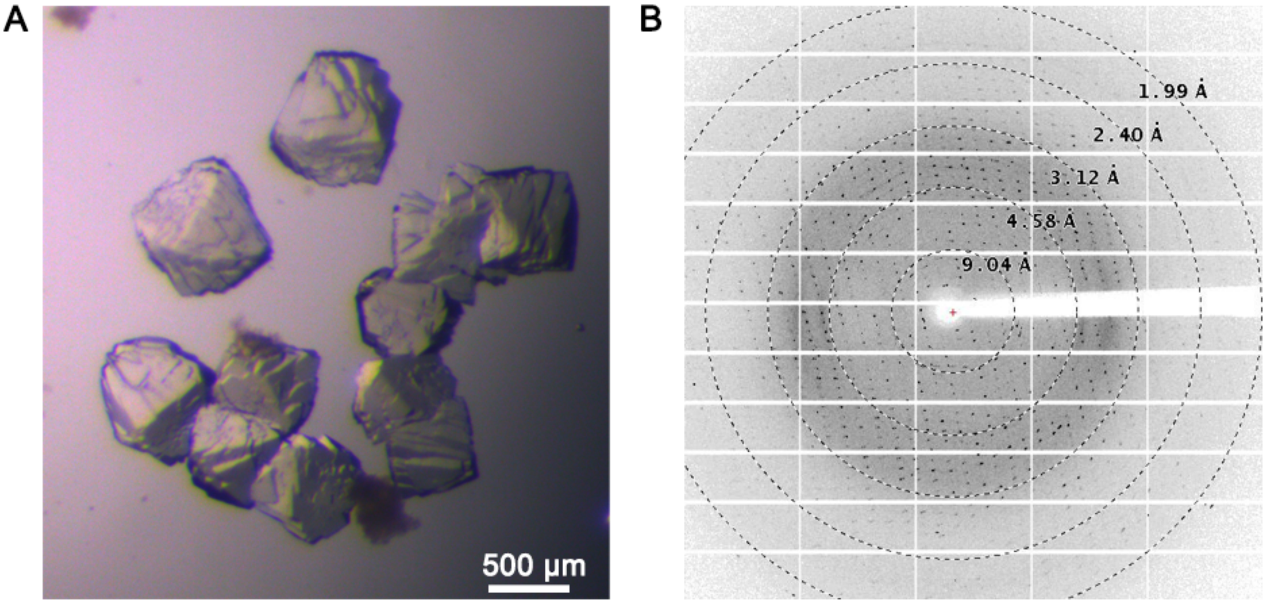


**Figure S13.** Crystallization and X-ray diffraction of ScCut1. **A**) Representative crystal of recombinant ScCut1 obtained by sitting-drop vapor diffusion. Scale bar: 500 μm. **B**) Representative X-ray diffraction image of a ScCut1 crystal. Diffraction spots were observed to approximately 2.0 Å resolution.

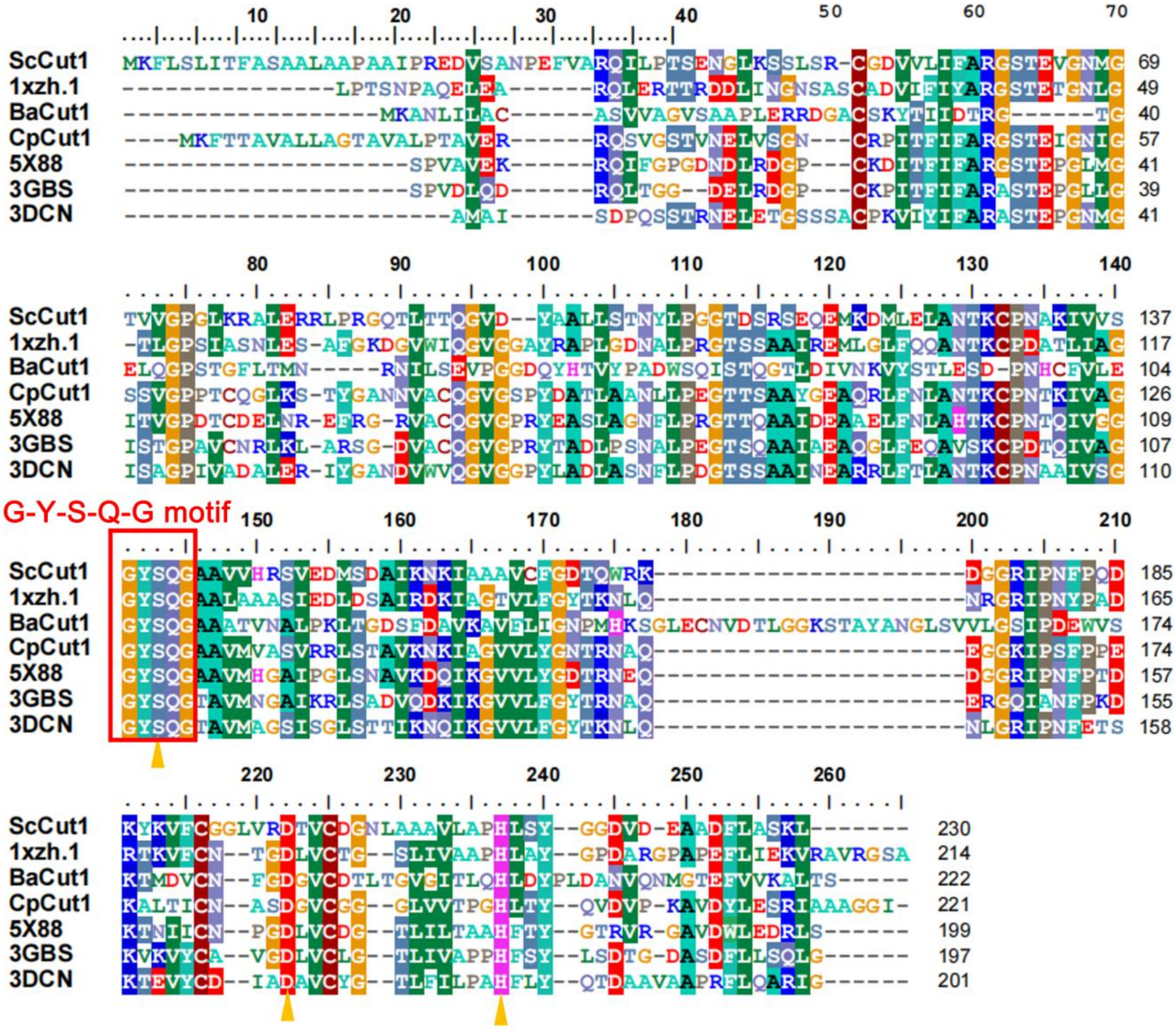


**Figure S14.** Multiple sequence alignment of ScCut1 with representative fungal cutinases. Multiple sequence alignment of ScCut1 with representative fungal cutinases. The conserved G–Y–S–Q–G motif is highlighted by the red box. Residues corresponding to the catalytic triad Ser140–His212–Asp197 are indicated by yellow triangles. The alignment shows conservation of the catalytic motif and key active-site residues characteristic of fungal cutinases belonging to the α/β-hydrolase fold superfamily.

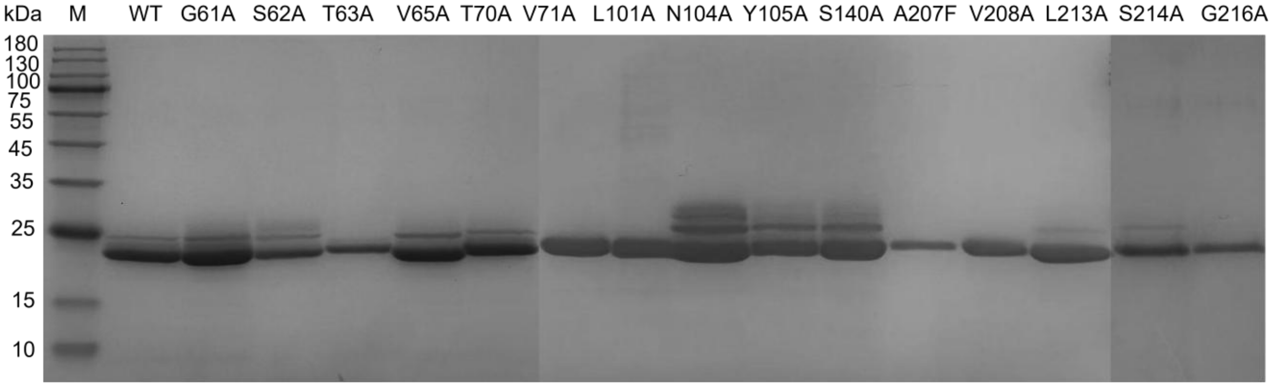


**Figure S15.** SDS-PAGE analysis of purified recombinant ScCut1 and its representative variants.

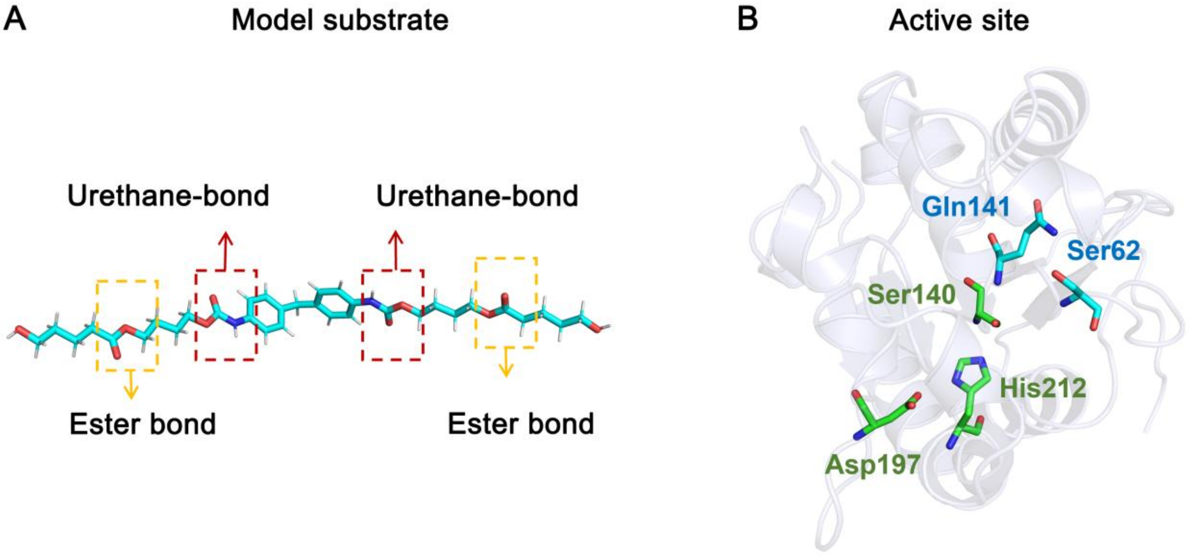


**Figure S16.** Model substrate and active-site configuration used for QM/MM calculations. **A**) Structure of the symmetric PBA-PU model substrate MAB used for docking and QM/MM calculations. The model substrate contains two ester bonds and two urethane bonds, preserving the local chemical environments surrounding the scissile bonds in the polyurethane backbone. Ester bonds and urethane bonds are indicated by dashed boxes. **B**) Active-site configuration of ScCut1 used for mechanistic calculations. The catalytic triad Ser140–His212–Asp197 is shown in green, and the oxyanion-hole residues Ser62 and Gln141 are shown in cyan.

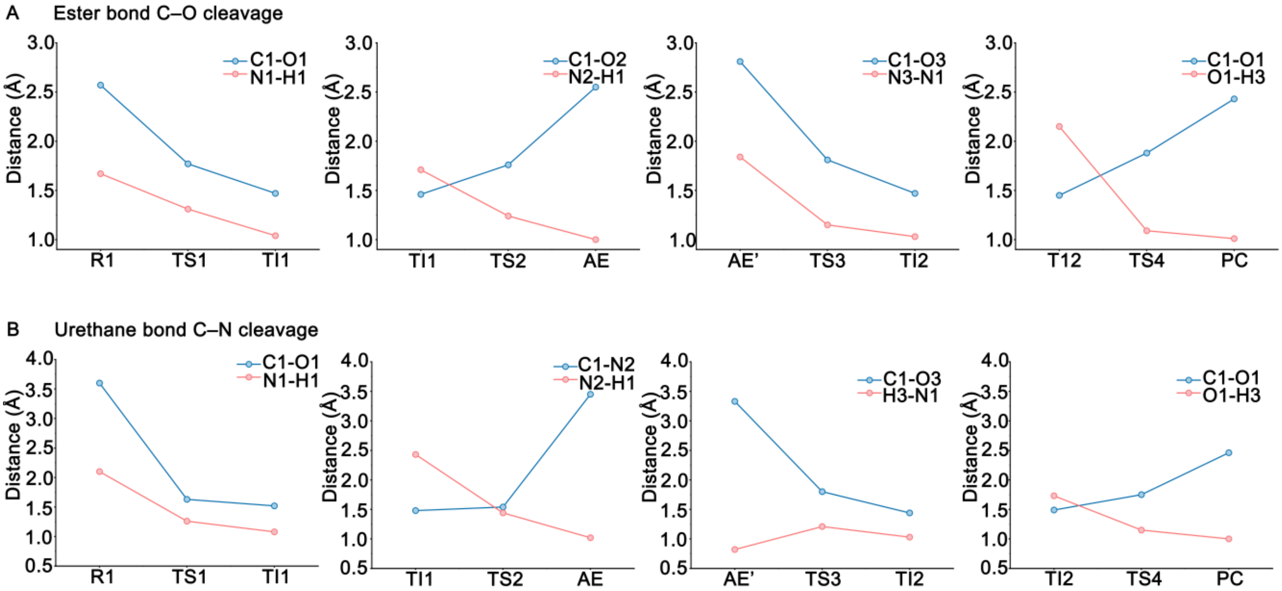


**Figure S17.** Changes in key interatomic distances along the ester-bond C–O (**A**) and urethane-bond C–N (**B**) cleavage pathways. The distance changes correspond to steps i–iv described in the main text.

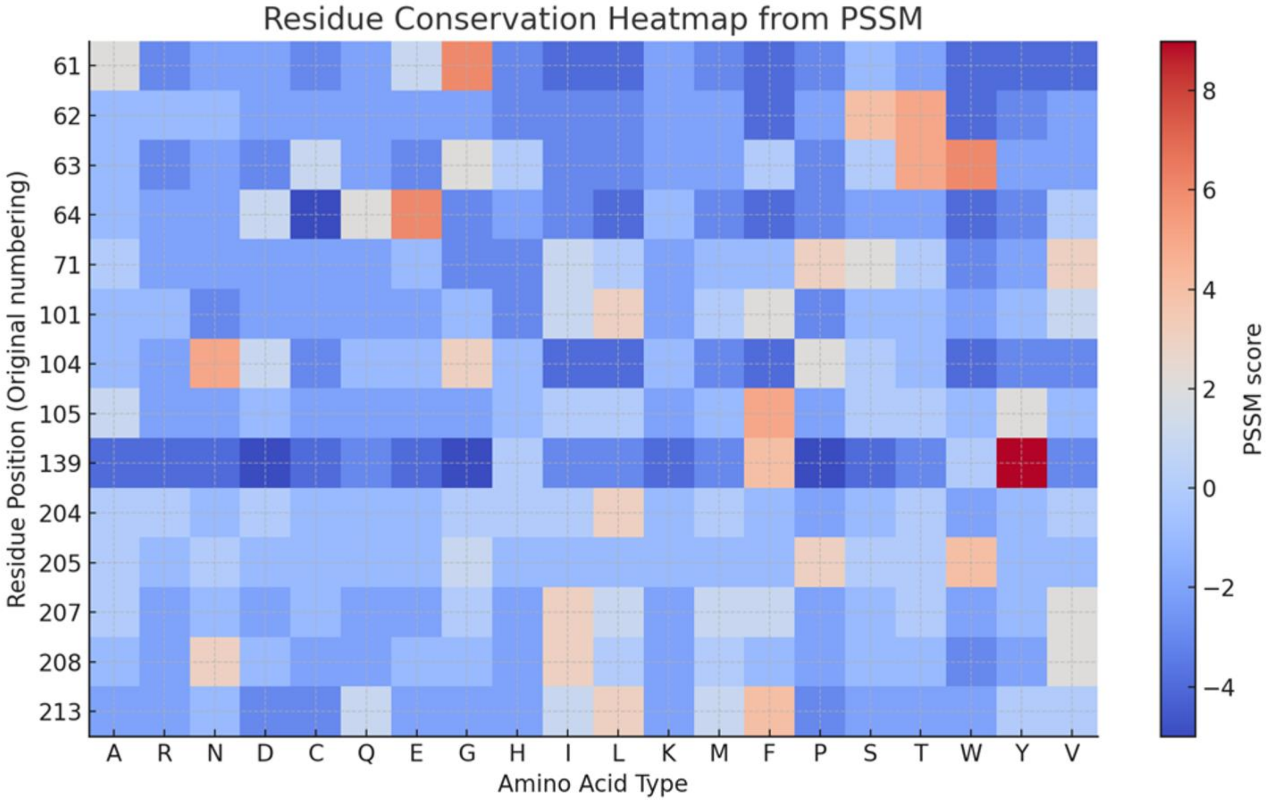


**Figure S18.** Conservation analysis of substrate-binding pocket residues of ScCut1 based on PSSM scores. Position-specific scoring matrix (PSSM)[9] heatmap showing amino-acid conservation patterns for residues located in or near the substrate-binding pocket of ScCut1. Rows represent selected pocket residues according to ScCut1 residue numbering, and columns represent amino-acid types. Warmer colors indicate higher PSSM scores and stronger amino-acid preference, whereas cooler colors indicate lower scores. Residues showing substantial amino-acid variability, including positions 71, 101, 105, 204, 205, 207, 208 and 213, were selected as candidate sites for structure-guided engineering.

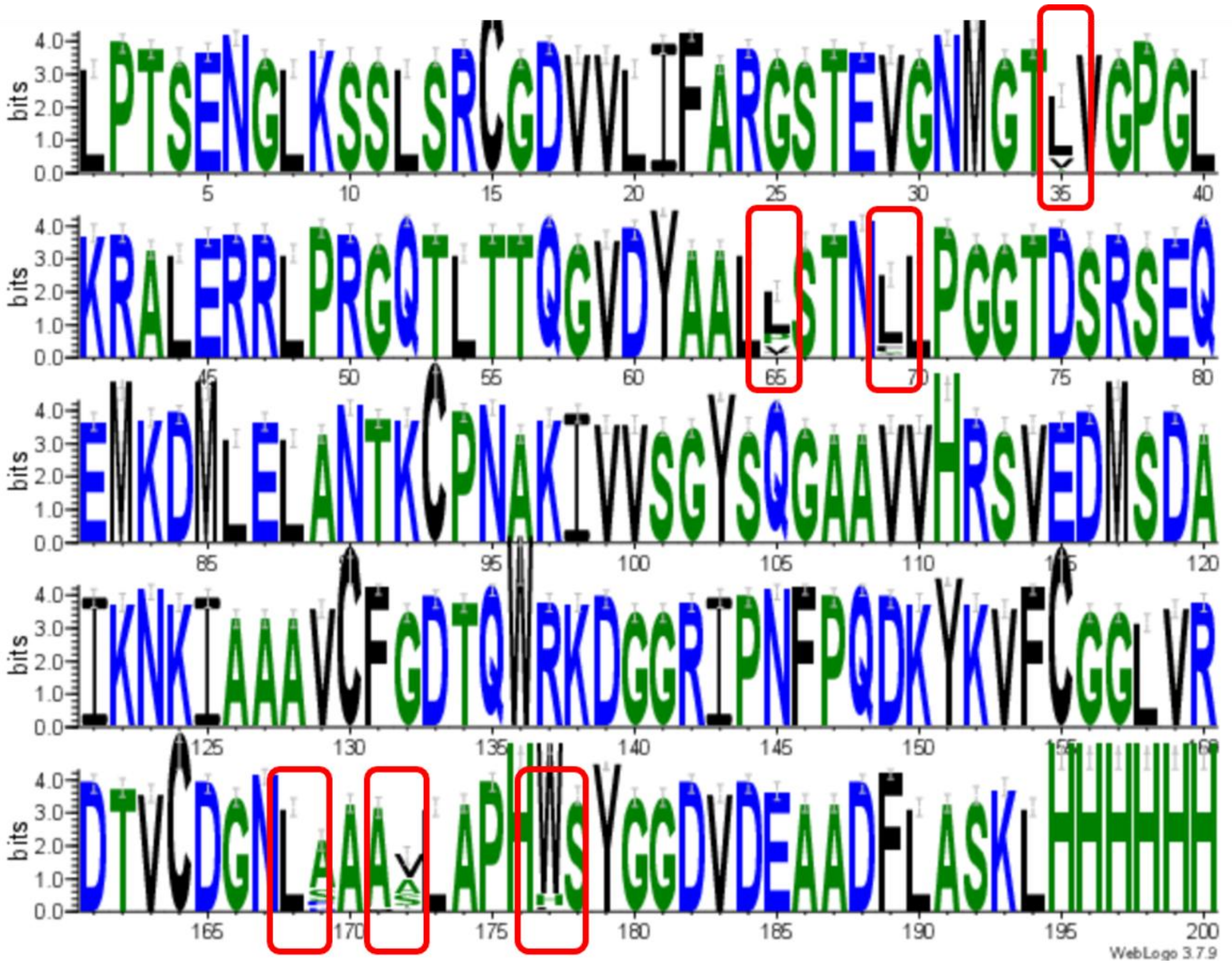


**Figure S19.** Sequence-logo analysis of ScCut1 homologues for identification of variable pocket residues. Sequence-logo representation of homologous cutinase sequences retrieved by PSI-BLAST[10]. The height of each amino-acid letter reflects its conservation at the corresponding position. Variable residues located in or near the substrate-binding pocket are highlighted by red boxes and were considered as candidate sites for structure-guided engineering. These sites were further combined with PSSM analysis and ProteinMPNN-assisted sequence design to guide construction of ScCut1 variants[11,12].

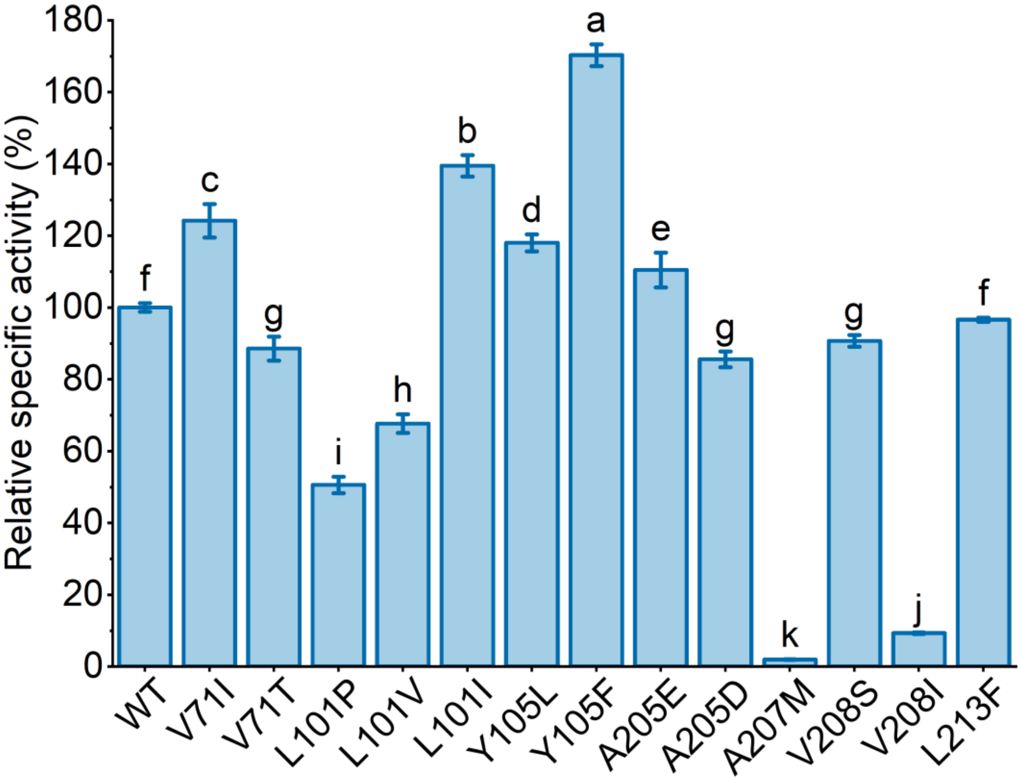


**Figure S20.** Relative activities of ScCut1 variants toward pNPB. Relative specific activities of purified ScCut1 variants toward p-nitrophenyl butyrate (pNPB). The activity of wild-type ScCut1 was set as 100%. Data are presented as mean ± s.d. (n = 3). Means within columns followed by different letters are significantly different (a, b, c) ($p < 0.05$, one-way ANOVA followed by Duncan’s multiple range test).

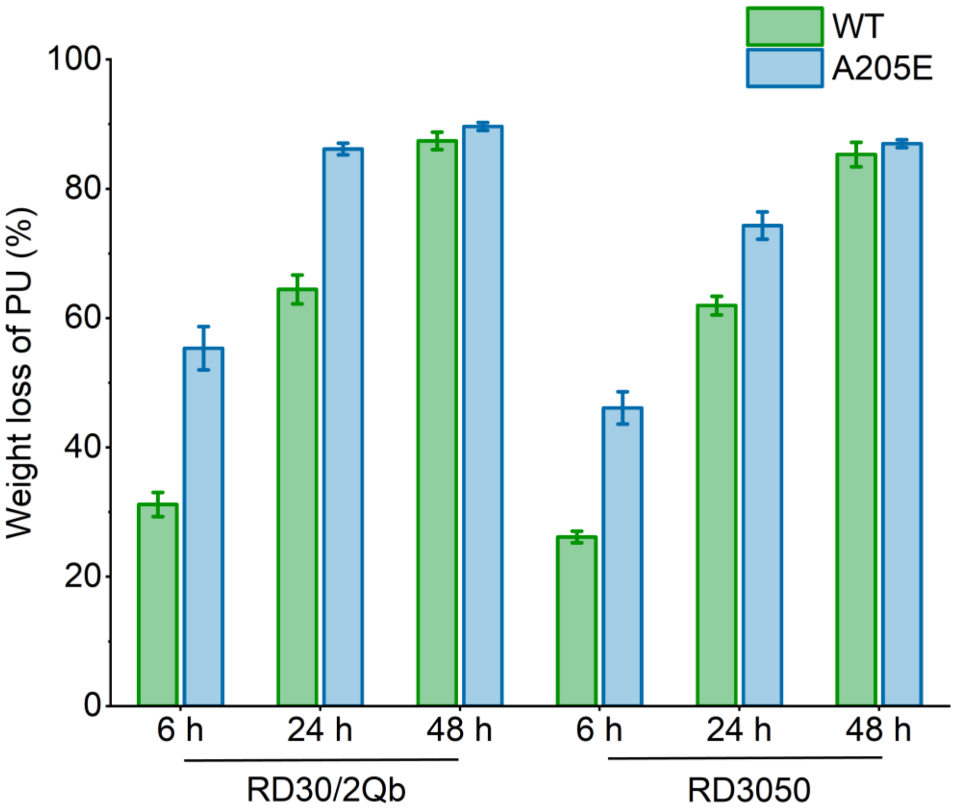


**Figure S21.** Time-course degradation of commercial PU foam blocks by wild-type ScCut1 and A205E. Weight loss of single commercial polyester-based PU foam blocks (30 mg) treated with wild-type ScCut1 or A205E (2 mg) in 20 mL Tris-HCl (pH 7.6) at 30 °C for 6, 24 and 48 hours. RD30/2Qb and RD3050 were used as commercial PU foam substrates. Data are presented as mean ± s.d. (n = 3).

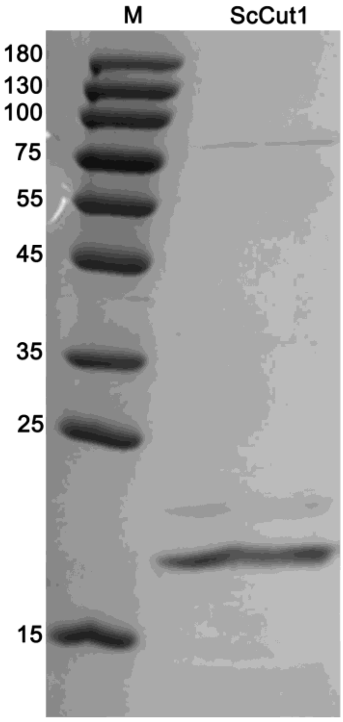


**Figure S22.** SDS-PAGE analysis of the fermentation supernatant of *Pichia pastoris* GS115 containing pEFαA-ScCut1-A205E. The supernatant was concentrated (20 times) using a 10 kDa molecular mass centrifugal filter (Centriprep®, Millipore).

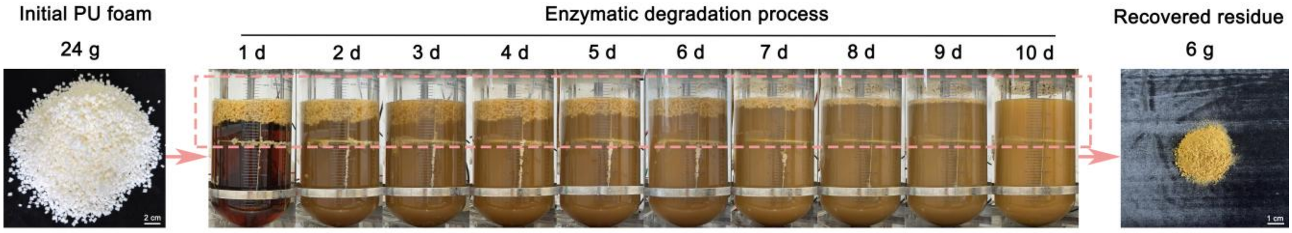


**Figure S23.** Time-course degradation of commercial PU foam by A205E in 10-L fermentation tank. Approximately 8 L of prepared crude enzyme (10 mg/L) was incubated with 24 g of PU foam at 30 °C for 10 days. Representative images are shown.

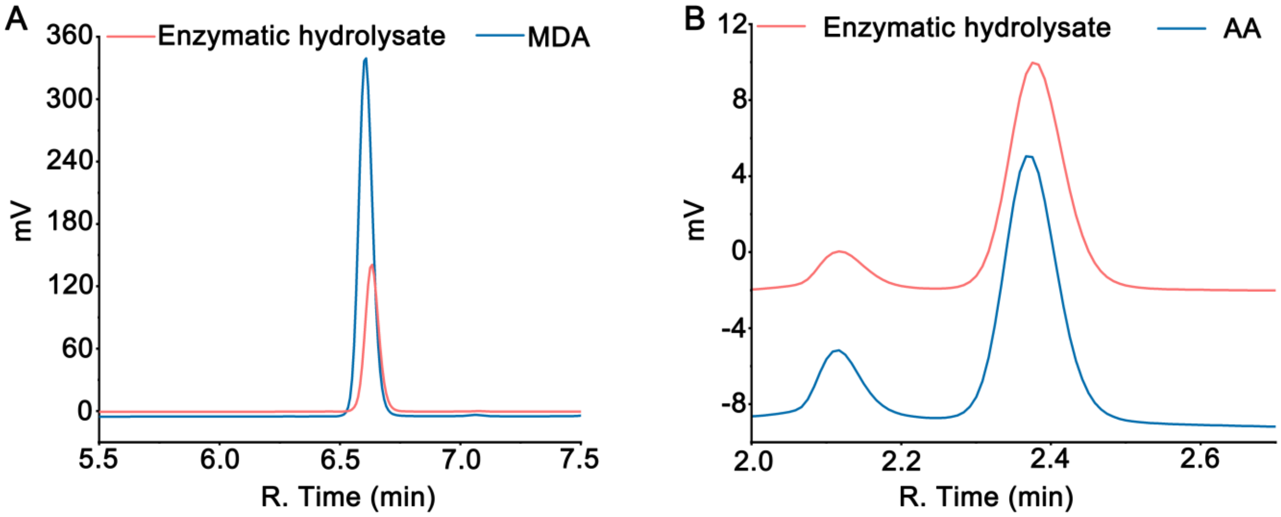


**Figure S24.** HPLC analysis of the released products during the enzymatic hydrolysis of PU foam. **A**, MDA. **B**, AA. Commercial adipic acid (AA) and 4,4′-methylenedianiline (MDA) were used as the standard.

### Methods for Supplementary Materials

#### Isolation and identification of a polyurethane-degrading fungus

For PU-degrading strain isolation, 2 g/L PBA-PU and 0.4% Impranil® DLN-SD (v/v) were used as the substrate to prepare opaque agar plates for microbial screening. 2 g/L PBA-PU was first dissolved in 5% (v/v) DMSO and then mixed it or 0.4% Impranil® DLN-SD (v/v) in MSM ($K_2HPO_4$ 0.07%; $KH_2PO_4$ 0.07%; NaCl 0.01%; $NH_4Cl$ 0.132%; $MgSO_4 \cdot 7H_2O$ 0.07%; agar 1.5%; pH 7.0) containing 5% (v/v) LB (NaCl 0.1%; Tryptone 0.1%; Yeast Extract 0.05%), named MSM-PBA-PU and MSM-DLN. The agar plates containing 5% (v/v) LB were used for isolating bacterial or fungal strains. Environmental samples were collected from land surface in Northeastern Coniferous Forest, China. The collected soil approximately 1 g were incubated in 100 mL liquid MSM (0.5% NaCl) at 30 °C for 5 hours with glass beads. Afterwards, the suspension was used for continuous gradient dilution and then spread on MSM-PBA-PU and MSM-DLN medium. The plates were incubated at 30 °C for 3-5 days. During incubation, SC23 was isolated and purified with high transparent zone diameter.

#### Strain identification and phylogenetic analysis

Genomic DNA was extracted from the isolated PU-degrading strain SC23 using a Fungal Genomic DNA Kit-CW2298S (Cwbio, China) according to the manufacturer’s instructions. The internal transcribed spacer (ITS) region was amplified by PCR using the universal fungal primers ITS1 (5′-TCCGTAGGTGAACCTGCGG-3′) and ITS4 (5′-TCCTCCGCTTATTGATATGC-3′). The PCR product was purified and subjected to sequencing. The obtained ITS sequence was compared against sequences in the GenBank database using the Basic Local Alignment Search Tool (BLAST) for taxonomic identification.

Phylogenetic analysis was subsequently performed using representative ITS sequences from closely related fungal species.

#### Degradation of PU foam by purified IEC-fraction

The purified IEC-fraction used in this assay refers to the active enzyme fraction obtained after Capto Q ion-exchange chromatography of the CHAPS-soluble fraction from SC23. To evaluate its hydrolytic activity toward commercial PU foam, PU foam fragments (20 mg) were incubated with IEC-fraction (4 mL, 25 $\mu g \cdot mL^{-1}$) in 20 mM Tris-HCl buffer (pH 7.6) at 30 °C for 48 hours with gentle agitation. Control reactions were performed under the same conditions without IEC-fraction. After incubation, the residual PU foam was recovered, thoroughly washed with distilled water, dried to constant weight and weighed. Degradation efficiency was calculated based on weight loss relative to the initial substrate mass.

Representative PU foam samples after IEC-fraction treatment were examined using scanning electron microscopy (SU8010, Hitachi, Japan) to assess changes in surface morphology.

#### Gene expression in *Pichia pastoris* GS115 and protein purification

The cDNA of *Sarocladium* sp. SC23 was used as the template to amplify the target gene. The gene encoding ScCut1 was amplified by PCR and ligated into the pEFαA vector between the KpnI and XbaI restriction sites by homologous recombination. The ligated products were introduced into *Escherichia coli* DH5α cells. Positive recombinant plasmids were linearized with NdeI and transformed into *Pichia pastoris* GS115 by electroporation (1.5 kV, 5 ms). The transformants were plated on YPD plates containing 100 $\mu g \cdot mL^{-1}$ zeocin and incubated at 30 °C for 2–3 days.

The transformants were then tested for ScCut1 expression in BMGY/BMMY medium according to the manufacturer’s instructions for the Multi-Copy Pichia Expression Kit (Invitrogen Inc.). After methanol induction for 72 hours, the crude enzyme in the culture supernatant was used for cutinase activity assays and SDS-PAGE analysis. Recombinant enzymes were subsequently purified using $Ni^{2+}$-NTA resin with a 0–300 mM imidazole gradient.

#### Enzyme characterization

The urethane-hydrolyzing activity of ScCut1 was determined using BMC as the substrate. The standard reaction mixture (1.0 mL) contained 10 μL of diluted enzyme solution, 10 μL of BMC (0.1 mM, final concentration), and 980 μL of 10 mM PBS buffer (pH 7.6). Reactions were carried out at 30 °C for 10 min and terminated by rapid cooling in an ice bath. Subsequently, 4-aminoantipyrine and potassium ferricyanide (III) were added to final concentrations of 1 and 2 mM, respectively. In the presence of potassium ferricyanide (III), the released aromatic amine reacts with 4-aminoantipyrine to form a red compound, the absorbance of which was measured at 515 nm after incubation for 5 min. Because the aromatic amine generated from BMC hydrolysis is unstable and commercially unavailable, 4,4′-methylenedianiline (MDA) was used as the reference compound for quantitative analysis. Standard solutions containing 0.025, 0.05, 0.10, 0.20 and 0.25 mM MDA were treated identically with 4-aminoantipyrine and potassium ferricyanide (III), and the absorbance at 515 nm was used to generate a calibration curve ($R^2 = 0.9986$). One unit (U) of urethanase activity was defined as the amount of enzyme required to release 1 μmol of aromatic amine per min under the assay conditions. The protein concentration was determined by the Bradford method using bovine serum albumin (BSA) as the standard.

#### Gene expression in *E. coli* BL21(DE3) and protein purification

*Escherichia coli* BL21(DE3) strains carrying the recombinant plasmids pET29a-$LCC^{ICCG}$, pET29a-FAST-PETase, pET29a-BaCut1, pET28a-PufH and pET29a-PurH were grown in lysogeny broth (LB) medium supplemented with 50 $μg·mL^{-1}$ kanamycin at 37 °C until the optical density at 600 nm (OD600) reached 0.5–0.6. Protein expression was induced at 16 °C with isopropyl β-D-1-thiogalactopyranoside (IPTG) at a final concentration of 0.1 mM. After 20 hours of induction, cells were collected and disrupted by sonication in 20 mM Tris-HCl buffer (pH 7.6). The cell lysate was centrifuged at 12,000 rpm for 20 min at 4 °C. Recombinant proteins were purified from the cleared cell lysate by affinity chromatography using a Ni Sepharose 6 Fast Flow column (GE Healthcare) and eluted with imidazole. The purified proteins were dialyzed against 20 mM Tris-HCl buffer (pH 7.6) before use in esterase assays. The purified recombinant proteins were analyzed by SDS-PAGE, and protein concentrations were determined using the Bradford method with BSA as the standard.

#### Biochemical characterization of ScCut1

To determine the optimal reaction pH, several buffers with different pH values were used at 30 °C, including 50 mM PBS buffer (pH 7.0–8.0) and 50 mM glycine-NaOH buffer (pH 8.0–11.0). The effect of temperature on ScCut1 activity was determined at the optimal pH over a temperature range of 16–95 °C. To evaluate pH stability, the enzyme was incubated at 4 °C for 12 hours in different buffers, and the residual activity was determined using the enzyme assay conditions described above. Thermal stability was assessed by incubating the enzyme preparations at different temperatures (4–85 °C) for 12 hours, followed by measurement of the remaining activity. The enzyme incubated at 4 °C was used as the control and defined as 100%.

The effects of metal ions on the hydrolytic activity of ScCut1 were determined by adding $Fe^{3+}$, $Fe^{2+}$, $K^+$, $Mn^{2+}$, $Ba^{2+}$, $Ni^{2+}$, $Cr^{3+}$, $Co^{2+}$, $Mg^{2+}$, $Cu^{2+}$, $Zn^{2+}$, $Ca^{2+}$ or $Na^+$ at a final concentration of 1 mM. The reaction mixtures were incubated at 30 °C for 10 min, after which the remaining activity was determined. Enzyme activity measured without any additive was used as the control and defined as 100%.

#### Site-directed mutagenesis of ScCut1

Site-directed mutagenesis of ScCut1 was performed by homologous recombination through amplification of the entire circular plasmid. The primers used for amplification are listed in Table S3. The mutated plasmids were verified by sequencing (Tsingke Biotech Co., Nanjing, China) and used for recombinant protein expression in *Pichia pastoris* GS115. The variants were induced and cultured as described for wild-type ScCut1.

#### Functional evaluation of ScCut1 variants using pNPB and PU foam

The esterase activities of ScCut1 variants were determined using p-nitrophenyl butyrate (pNPB) as the substrate. Briefly, 1 mL reaction mixtures containing 10 μL of diluted enzyme solution, 10 μL of pNPB solution (final concentration, 1 mM), and 980 μL of 10 mM PBS buffer (pH 7.6) were incubated at 30 °C for 5 min. The activity was determined by measuring the absorbance at 410 nm. One unit (U) of esterase activity was defined as the amount of enzyme required to release 1 μmol of p-nitrophenol per min under the assay conditions, as quantified using a p-nitrophenol standard curve. The activity of each variant was calculated relative to that of wild-type ScCut1, which was set as 100%.

To evaluate the effects of ScCut1 variants on commercial PU foam depolymerization, enzymatic reactions were performed using PU foam fragments (RD30/2Qb; 0.3 × 0.3 × 0.3 $cm^3$) as substrates. Each reaction contained 50 mg of PU foam and 0.2 mg of purified enzyme in 8 mL of 20 mM Tris-HCl buffer (pH 7.6). Reactions were incubated at 30 °C for 48 hours with continuous gentle agitation. After incubation, the residual PU foam was recovered, thoroughly washed with distilled water, dried to constant weight and weighed. Degradation efficiency was calculated based on weight loss relative to the initial substrate mass.

#### LC–MS/MS analysis of degradation products

Degradation products released from PU foam, PBA-PU and PBAT were analyzed by liquid chromatography–tandem mass spectrometry (LC–MS/MS). After enzymatic or fungal treatment, reaction mixtures were centrifuged at 8,000 rpm to remove residual polymer particles and insoluble materials. The supernatants were collected, freeze-dried, re-dissolved in methanol, and filtered through a 0.22 μm nylon membrane before analysis.

Chromatographic separation was performed on an InerSustain C18 column (4.6 × 250 mm, 5 μm). The mobile phases were solvent A (0.1% formic acid in water) and solvent B (acetonitrile). The column was eluted with a linear gradient from 0% to 100% solvent B over 30 min at a flow rate of 1.0 $mL·min^{-1}$. Mass spectrometric analysis was carried out using a TripleTOF™ 5600 mass spectrometer (AB SCIEX, Framingham, MA, USA) equipped with an electrospray ionization (ESI) source. Data were acquired in positive- and negative-ion modes.

MS/MS spectra were acquired using information-dependent acquisition (IDA) with collision-induced dissociation (CID). Degradation products were assigned based on accurate mass, retention behavior, MS/MS fragmentation patterns and comparison with authentic standards when available. AA and BDO were mainly detected in negative-ion mode as $[M-H]^-$ ions, whereas MDA and MDA-containing intermediates were detected in positive-ion mode as $[M+H]^+$ ions.

#### Quantification of adipic acid and MDA by HPLC

Adipic acid (AA) and 4,4′-methylenedianiline (MDA) were analyzed using a Shimadzu LC-20ADXR HPLC system equipped with a UV detector and a SHIMSEN Superb II C18 column (4.6 × 150 mm, 5 μm). The column temperature was maintained at 40 °C, the flow rate was 1.0 $mL·min^{-1}$, and the injection volume was 10 μL. For AA analysis, mobile phase A consisted of 0.1% (v/v) $H_3PO_4$ in water and mobile phase B was acetonitrile. The gradient program was 80% A / 20% B at 0 min, 5% A / 95% B at 10–12 min, and 80% A / 20% B at 12.1–15 min. AA was detected at 240 nm. For MDA analysis, water and acetonitrile were used as the aqueous and organic mobile phases, respectively. The acetonitrile content was increased from 5% at 0.01 min to 95% at 7.0 min, maintained at 95% until 8.0 min, and then returned to 5% at 8.1 min and maintained until 10.0 min. MDA was detected at 254 nm.

#### Bioinformatic analysis

Signal peptides were predicted using SignalP 5.0. For evolutionary analysis of ScCut1, representative enzyme sequences with experimentally validated polyester- or polyurethane-degrading activity were retrieved from the NCBI non-redundant (nr) database and the Protein Data Bank (PDB). Phylogenetic analyses were performed in MEGA11 using both maximum-likelihood and neighbor-joining methods. Branch support was evaluated with 1,000 bootstrap replicates, and the resulting trees were visualized and edited using Adobe Photoshop 2020.

#### Statistical analysis

Unless otherwise stated, data are presented as mean ± s.d. from at least three independent experiments. Statistical significance was assessed using two-sided Student’s t-tests or one-way ANOVA followed by Duncan’s multiple range test in SPSS v20.0 (IBM). Differences were considered significant at $p < 0.05$. All gel and microscopy experiments were independently repeated at least three times with comparable results.

#### Supplementary Reference


1 Y. Akutsu, T. Nakajima-Kambe, N. Nomura and T. Nakahara, *Appl Environ Microbiol*, 1998, **64**, 62–67.

2 S. Sulaiman, S. Yamato, E. Kanaya, J.-J. Kim, Y. Koga, K. Takano and S. Kanaya, *Appl Environ Microbiol*, 2012, **78**, 1556–1562.

3 V. Tournier, C. M. Topham, A. Gilles, B. David, C. Folgoas, E. Moya-Leclair, E. Kamionka, M.-L. Desrousseaux, H. Texier, S. Gavalda, M. Cot, E. Guémard, M. Dalibey, J. Nomme, G. Cioci, S. Barbe, M. Chateau, I. André, S. Duquesne and A. Marty, *Nature*, 2020, **580**, 216–219.

4 H. Lu, D. J. Diaz, N. J. Czarnecki, C. Zhu, W. Kim, R. Shroff, D. J. Acosta, B. R. Alexander, H. O. Cole, Y. Zhang, N. A. Lynd, A. D. Ellington and H. S. Alper, *Nature*, 2022, **604**, 662–667.

5 Y. Jiang, M. Zhang, J. Zhou, Z. Cui, Q. Hong, W. Dong and X. Yan, *Journal of Hazardous Materials*, 2025, 140108.

6 L. Zhang, K. Cao, H. Liu, Y. Wang, B. Zhang, H. Han, Z. Cui and H. Cao, *Journal of Hazardous Materials*, 2025, **483**, 136659.

7 Z. Jiang, X. Chen, H. Xue, Z. Li, J. Lei, M. Yu, X. Yan, H. Cao, J. Zhou and J. Liu, *Journal of Hazardous Materials*, 2024, **472**, 134493.

8 J. Liu, K. Xin, T. Zhang, Y. Wen, D. Li, R. Wei, J. Zhou, Z. Cui, W. Dong and M. Jiang, *Appl Environ Microbiol*, 2024, **90**, e01477-23.

9 J. Zahiri, O. Yaghoubi, M. Mohammad-Noori, R. Ebrahimpour and A. Masoudi-Nejad, *Genomics*, 2013, **102**, 237–242.

10 S. F. Altschul and E. V. Koonin, *Trends in biochemical sciences*, 1998, **23**, 444–447.

11 K. H. Sumida, R. Núñez-Franco, I. Kalvet, S. J. Pellock, B. I. Wicky, L. F. Milles, J. Dauparas, J. Wang, Y. Kipnis and N. Jameson, *Journal of the American Chemical Society*, 2024, **146**, 2054.

12 J. Dauparas, I. Anishchenko, N. Bennett, H. Bai, R. J. Ragotte, L. F. Milles, B. I. M. Wicky, A. Courbet, R. J. De Haas, N. Bethel, P. J. Y. Leung, T. F. Huddy, S. Pellock, D. Tischer, F. Chan, B. Koepnick, H. Nguyen, A. Kang, B. Sankaran, A. K. Bera, N. P. King and D. Baker, *Science*, 2022, **378**, 49–56.
